# Confidence Leaks in Aging

**DOI:** 10.64898/2026.12.21.775592

**Authors:** Zoya Mooraj, Francesco Pupillo, Myriam Sander, Sandra Düzel, Johanna Drewelies, Ilja Demuth, Denis Gerstorf, Markus Werkle-Bergner, Ulman Lindenberger, Yee Lee Shing, Yana Fandakova

**Author notes:** Corresponding authors (ZM) & (YF).

## Abstract

Intact metamemory enables individuals to accurately evaluate memory and adapt decisions accordingly. However, evidence on age differences in metamemory is mixed, rests largely on cross-sectional data, focuses on confidence-accuracy correspondence rather than how confidence is constructed, and is sparse regarding underlying neural processes. Here, we examined confidence judgments across two independent samples using different memory paradigms: a cross-sectional neuroimaging sample (*N*=64) and a 10-year longitudinal cohort (*N*=1,844). Compared to younger adults, older adults showed lower metacognitive efficiency and longitudinal declines therein. Notably, older adults exhibited a confidence leak effect, whereby past-trial confidence positively predicted current-trial confidence. The confidence leak became more pronounced over 10 years. Individuals with a greater leak showed reduced fronto-thalamic engagement during low-confidence reports, suggestive of altered monitoring associated with greater susceptibility to potentially misleading cues such as past confidence. We conclude that normal aging is associated with altered metamemory and changes to the sources of evidence underlying confidence construction.

---

Metacognition refers to an individual’s ability to monitor, evaluate, and control mental states and cognitive processes.^1–3^ The fidelity of metacognition about memory (*metamemory*) is operationalized by assessing how subjective judgements track objective performance (such as past memory decisions).^4–6^ In everyday life, metamemory helps us evaluate whether our memories are sufficiently reliable to guide behavior. For example, an older adult who usually takes their medication after breakfast may later try and recall if they indeed took their pills that morning. Their memory of this event may or may not be strong, but they must evaluate how much confidence to place in that memory. Such judgements about the veracity of one’s own memory are important for evaluating past decisions and informing future behavior, including decisions about which learning strategies to use,^7^ how to allocate cognitive resources, or whether to carry out cognitive offloading.^8,9^ These decisions are particularly important in aging as they may help older adults maintain independence and facilitate lifelong learning.^10^

While there are well-established declines in episodic memory in aging,^11–18^ evidence is mixed regarding age differences in metamemory abilities. Some studies have found older adults to exhibit overconfidence in their false memories, indicative of metamemory deficits.^4,5,19–24^ In contrast, recent work has questioned whether such deficits might arise as an epiphenomenon of age differences in episodic memory.^25^ Accordingly, metamemory was found to remain stable across a cross-sectional lifespan gradient of 18- to 70-year-olds when accounting for memory performance,^26^ consistent with other work.^25,27–29^

It has been suggested that these partially conflicting results may be due to older adults only exhibiting metamemory deficits when greater recollection of detail is needed,^4^ or when familiarity of the to-be-remembered information is higher.^5,30,31^ However, the mixed findings may also be related to the use of different measures to quantify metacognition, not all of which account for the effects of first order memory performance.^25,26,28^ The gold standard measure for quantifying metacognition is the m-ratio^32,33^ a signal detection theory-based metric which normalizes metacognitive sensitivity (meta-d’; the ability to distinguish between one’s own correct and incorrect responses)^34,35^ by d’ (index of signal available for the memory decision). The m-ratio thus represents *metacognitive efficiency*, that is, the amount of signal strength available for metacognition relative to the memory task.^37,38^ The underlying assumption within the signal detection theory framework is that the information available for metacognitive judgements is the same as, or a subset of, the information available for the first order memory decision.^34,35,38,39^

Yet, aggregate signal detection measures like metacognitive efficiency do not speak to the process by which confidence judgements are constructed, or which sources of information are utilized.^40^ Alternative theories of metacognition such as the cue-utilization hypothesis^41,42^ or dual-basis theory^43^ propose that metacognition is an inferential process, wherein beliefs,^44–47^ heuristics,^48^ and cues from the processing experience (such as response fluency)^49–54^ are utilized to make a metacognitive judgement. In this way, irrelevant and inaccurate information can confound confidence judgements and dissociate them from accuracy, sometimes termed metacognitive noise.^55^ The key notion underlying these frameworks is that recent and past experiences can influence current confidence computation. It is thus possible that metamemory decisions can be influenced by trial processing dynamics of the current or past trial experiences,^56–58^ which provide additional (potentially misleading) information for the making of the metacognitive judgement over and above information that influences the memory judgement.^40^ Given evidence of a greater dissociation between accuracy and confidence in older adults,^5,31,59^ it is possible that aging is associated with a shift in the weighting of cues or information utilized for the formation of confidence judgements. Older adults may thus be more reliant on additional information from the current processing dynamics of the task at hand.^56,57,60^

Notably, there has been some evidence of a *confidence leak* effect in younger adults, a serial dependency in confidence judgements whereby confidence on a past trial positively influences confidence on the current trial,^56–58^ independent of the influences of accuracy and response times. However, the confidence leak effect has not yet been tested in aging, and it is unknown how the underlying mechanisms subserving confidence computation might differ in aging, both at the behavioral and neural levels. In the present work, we sought to understand whether older and younger adults are equally reliant on the influence of trial properties in the making of trial-level confidence judgements, or whether older adults are disproportionally susceptible to a confidence leak. An increased confidence leak in aging could reflect greater reliance on readily available sources of information when making confidence judgements (such as past trial confidence), rather than engaging in more cognitively demanding metamemory monitoring processes.^55,61^

Age-related differences in the information used to construct confidence may thus be related to age differences in the neural processes engaged during confidence evaluation. In younger adults, neural activity in frontal regions, including the ventromedial prefrontal cortex and inferior frontal gyrus (IFG), the insula, and subcortical regions, including the striatum and the thalamus, have been associated with metacognitive judgements.^6,62–67^ However examinations of age differences therein remain sparse (but see^20,68^). To the extent to which aging is associated with a shift towards a greater reliance on extraneous cues for the formation of confidence judgments, older adults may show less pronounced engagement of internally-directed metamemory monitoring processes than their younger counterparts.^20,64^

Here, we use two independent datasets using different associative recognition memory paradigms with varying retention intervals to comprehensively investigate age differences and age-related changes in metamemory. First, we used data from 28 younger and 36 older adults performing a scene-word recognition task with confidence judgments on a scale of 1-4 during fMRI scanning from the MERLIN study^30,69^ to test for age differences in metacognitive efficiency, in the neural underpinnings of metamemory, and in the dynamics underlying confidence computation at the local trial-by-trial level (e.g., the confidence leak). We then replicated our behavioral analyses in the longitudinal Berlin Aging Study II (BASE-II) cohort with 1,447 older adults and 397 younger adults performing a face-profession recognition memory task with confidence judgments on a scale of 1-3. Finally, we examined how metamemory changes longitudinally over 10 years in the BASE-II cohort. Altogether, our results suggest that aging affects how accurately individuals evaluate their memory and the information used to make that evaluation, potentially linked to age-related differences in the activity of brain regions supporting monitoring processes.

## Results

### Older Adults Exhibit Lower Metacognitive Efficiency

As expected, older adults exhibited lower recognition memory performance during associative recognition than younger adults in both studies (**MERLIN** d’: *t*(53.01)=-2.90, *p*=.005, *d*=-0.68; **BASE-II** d’: *t*(558.84)=-19.62, *p*<.001, *d*=-1.23) (Fig. 1; see Supplementary Results 1 for all means and standard deviations (SDs)). Age differences in meta-d’ indicated that older adults exhibited lower metacognitive sensitivity than younger adults, that is, a diminished ability to discriminate between their correct and incorrect memories based on their confidence judgements (**MERLIN** meta-d’: *t*(56.44)=-3.95, *p*<.001, *d*=-0.93; **BASE-II** meta-d’: *t*(527.44)=-27.03, *p*<.001, *d*=-1.79) (Fig. 1). Meta-d’ was highly correlated with d’ (**MERLIN:** *r*(62)=.89, *p*<.001; **BASE-II:** *r*(1778)=.90, *p*<.001), in line with suggestions that metacognitive sensitivity is closely related to the level of memory performance. Therefore, differences in metamemory efficiency between younger and older adults were examined by comparing m-ratios (Fig. 1), which normalize meta-d’ by d’. There were significant differences in m-ratios between older and younger adults across both samples (**MERLIN** m-ratio: *t*(62)=-2.74, *p*=.008, *d*=-0.69; **BASE-II** m-ratio: *t*(691.35)=-21.69, *p*<.001, *d*=-1.15), indicating diminished metacognitive efficiency in older age even after accounting for differences in memory performance. All reported results remained unchanged when applying Bonferroni correction for multiple comparisons (α=.0125).

**Figure 1.**
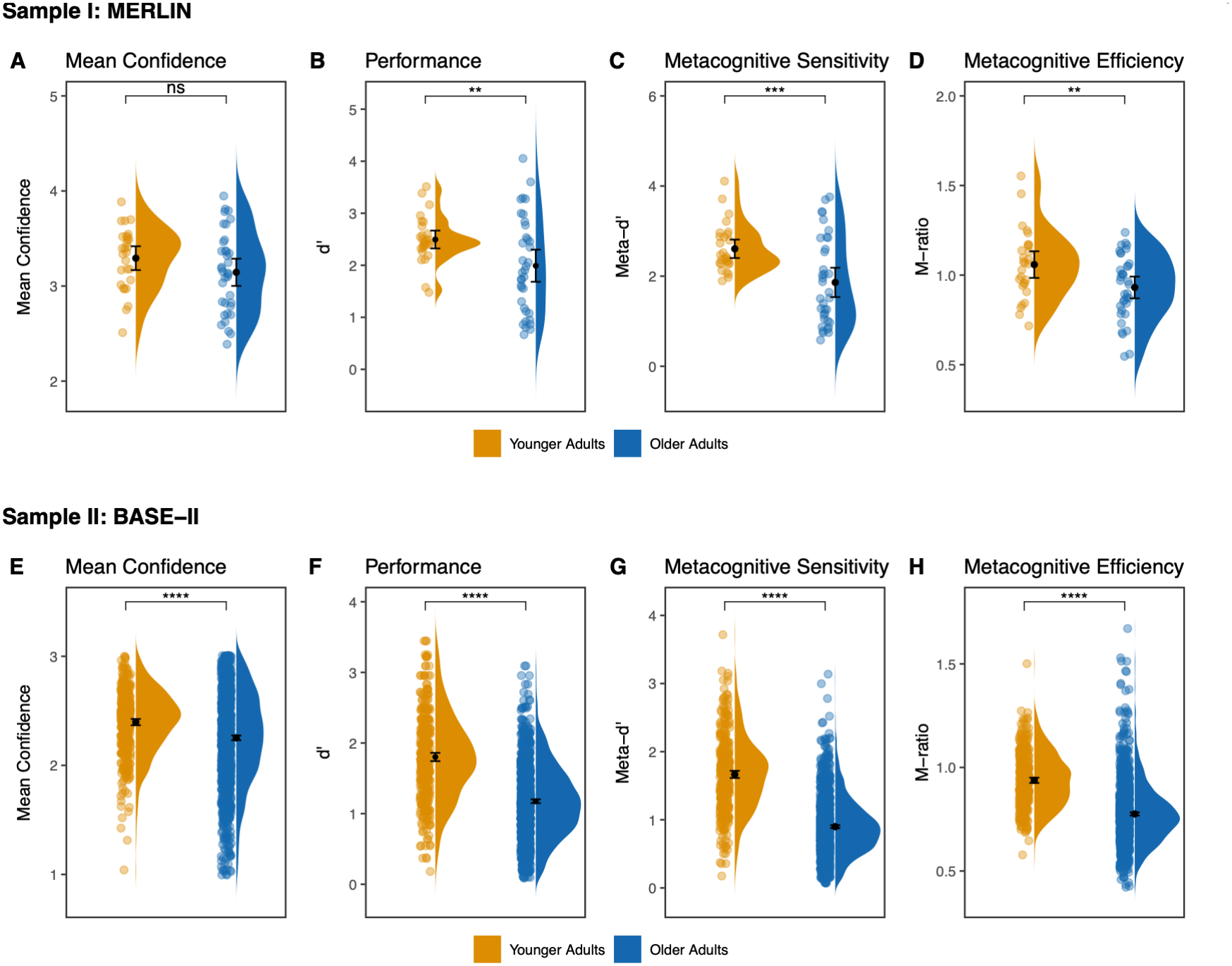
Age differences in performance and metamemory measures between younger and older adults. Raincloud plots depicting smoothed distribution of data for performance and metamemory metrics of interest for younger (orange) and older (blue) adults. Each dot represents a single participant (MERLIN: N_younger_=28 and N_older_=36; BASE-II: N_younger_=397 and N_older_=1447 in baseline data of Sample II; see Fig. 5 for longitudinal results). Error bars depict mean and 95% CI. Age differences were assessed with two-sample Student’s t-tests (except in cases of unequal variances, where Welch’s t-tests were used). Significance: *ns* p>.05. *\*p*<.05. *\*\*p*<.01. *\*\*\*p*<.001. \*\*\*\**p*<.0001. **A** Mean confidence (bias) across all confidence judgement trials in Sample I (MERLIN). **B** d’: First order performance in the memory task (in signal-to-noise ratio units) in Sample I. **C** Meta-d’: Metacognitive sensitivity (in signal-to-noise ratio units) in Sample I. **D** M-ratio: Metacognitive efficiency (meta-d’/d’) in Sample I. **A-D** No differences in bias between younger and older adults was found, while there were group differences in d’, meta-d’ and m-ratio in Sample I. **E-H** Bias, d’, meta-d’ and m-ratios for the replication sample, where significant age differences were observed for all metrics. See Supplementary Results 1 for means and SDs of all measures for both groups.

## Additional Information Available for Metacognitive Decisions

To better understand age differences in confidence computation, we investigated current and past trial-level influences on the formation of confidence judgements. Hierarchical linear mixed-effects regression models were used to estimate the effects of current trial memory accuracy, current trial memory response time (RT), past trial accuracy, and past trial confidence (confidence leak) on the current trial confidence judgement. A single model was constructed in a hierarchical step-wise manner, and results reported here reflect coefficients from the winning model based on likelihood-ratio tests (see Supplementary Results 3-4, Tables 2-10 for full results from step-wise model construction, including all control predictors and model comparisons). We used a random-intercept only model, as adding random slopes for the main predictors of interest (accuracy, RT, and past trial confidence) explained little additional variance (see Supplementary Results 8).

### Confidence-accuracy dissociation stronger for older adults

For both younger and older adults, memory accuracy on the current trial was positively associated with the confidence rating given on the current trial (**MERLIN**: younger: *β*=0.95, 95% CI [0.91, 1.00], *p*<.001; older: *β*=0.59, 95% CI [0.55, 0.62], *p*<.001; **BASE-II**: younger: *β*=0.42, 95% CI [0.40, 0.45], *p*<.001; older: *β*=0.17, 95% CI [0.16, 0.18], *p*<.001), with higher confidence ratings for accurate memory judgements. As hypothesized, there was a stronger relation between confidence and accuracy for younger adults than for older adults (**MERLIN**: group[older]*accuracy: *β*=-0.37, 95% CI [-0.43, -0.31], *p*<.001, **BASE-II:** group[older]*accuracy: *β=*-0.25, 95% CI [-0.28, -0.23], *p*<.001) (Fig. 2A, 2D), whereby older adults exhibited higher confidence than younger adults when inaccurate, in line with past work.^5,31,70–72^ This was not specific to the type of incorrect response (i.e., high confidence false alarm or high confidence miss; see Supplementary Results 5). There was no effect of past-trial accuracy for either younger or older adults (**MERLIN & BASE-II:** all *p*s>.05, all CIs crossing 0 for younger and older adults; see Supplementary Table 7-10) nor were there group differences in this effect (**MERLIN & BASE-II:** all *p*s>.05, all CIs crossing 0; see Supplementary Table 5-6). These results suggest a lower confidence-accuracy alignment in older adults, with no evidence for a serial memory decision effect on confidence ratings in either group.

**Figure 2.**
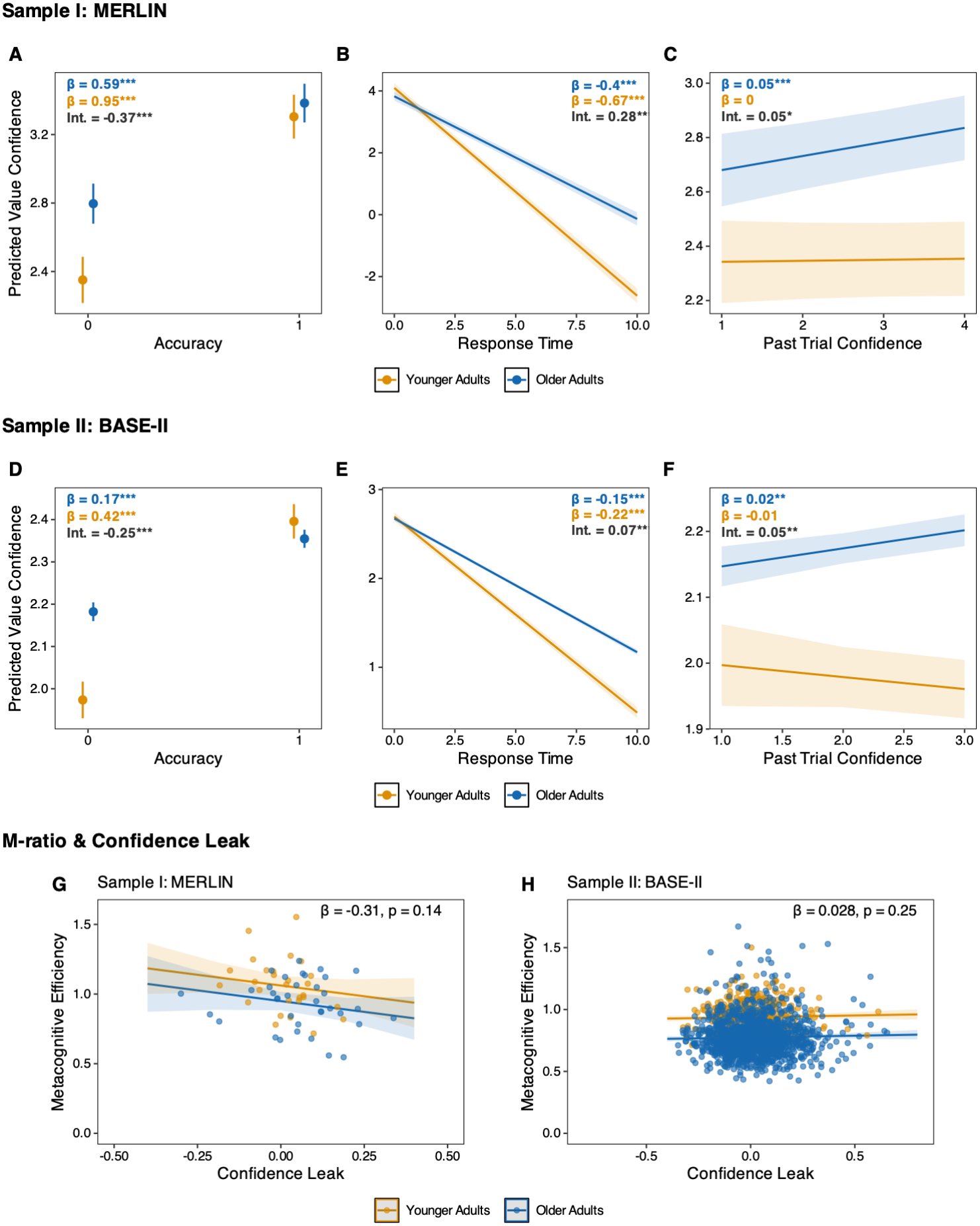
Factors influencing metamemory judgements. **A-F** Results from best-fitting hierarchical linear mixed effects models predicting trial-by-trial confidence ratings by current trial accuracy, current trial response time (RT), and past trial confidence. Error bars and shaded areas depict 95% CI of the estimate. **A** There was a main effect of memory accuracy on confidence such that higher accuracy was related to higher confidence ratings, and a group interaction showing this effect to be much stronger for younger than for older adults. **B** An inverse relationship between RT and confidence was exhibited, such that quicker memory responses were related to higher confidence ratings. While present for both younger and older adults, it was weaker for older adults. **C** Evidence of a confidence leak effect was found for older adults only, and not for younger adults, such that the previous trial’s confidence positively influenced current trial confidence. **D-F** All main effects and group interactions were replicated in the second sample (BASE-II). Significance: *p<.05. **p<.01. ***p<.001. Int. refers to group interaction term. MERLIN: marginal R^2^=0.24, conditional R^2^=0.37; BASE-II marginal R^2^=0.15, conditional R^2^=0.38. **G-H** The m-ratio was regressed by the confidence leak estimates across all participants. Individual differences in the m-ratio did not relate to individual differences in the confidence leak, with no significant relationship found in either **G** Sample I or **H** Sample II.

### RTs less informative for predicting confidence in older adults

Response times were negatively associated with concurrent confidence for both younger and older adults (**MERLIN**: younger: *β*=-0.67, 95% CI [-0.70, -0.65], *p*<.001; older: *β*=-0.40, 95% CI [-0.42, -0.37], *p*<.001; **BASE-II**: younger: *β*= -0.22, 95% CI [- 0.23, -0.21], *p*<.001; older: *β*=-0.15, 95% CI [-0.15, -0.15], *p*<.001) such that longer reaction times were associated with lower confidence ratings. The relationship between response time and confidence judgments was significantly stronger for younger adults than for older adults (Fig. 2B, 2E) (**MERLIN**: group[older]*RT: *β*=0.28, 95% CI [0.24, 0.31], *p*<.001; **BASE-II**: group[older]*RT: *β*=0.07, 95% CI [0.06, 0.08], *p*<.001). These results indicate that while response times, representing the ease of fluency of a response, are closely linked to confidence in younger adults, this association is diminished in older adults and may be less utilized as an additional cue for making confidence judgements.

### Confidence leaks in older adults

Strikingly, across both samples, there were age differences in the effect of past trial confidence on the current trial’s confidence (**MERLIN**: group[older]*confidence_lag1_: *β*=0.05, 95% CI [0.01,0.09], *p*=.023; **BASE-II**: group[older]*confidence_lag1_: *β*=0.05, 95% CI [0.02, 0.08], *p*<.004]). Older adults exhibited a positive association between past trial confidence and current trial confidence (**MERLIN**: older: *β*=0.05, 95% CI [0.02,0.08], p<.001; **BASE-II**: older: *β*=0.03, 95% CI [0.01, 0.04], p<.001), while there was no such effect for younger adults (**MERLIN**: younger: *β*=0.00, 95% CI [-0.03,0.03], *p*=.81; **BASE-II**: younger: *β*=-0.02, 95% CI [0.04,-0.02], *p*=.21) (Fig. 2C, 2F). This effect remained robust after controlling for task-specific factors like trial conditions or type of memory response (see Supplementary Table 4 & Supplementary Results 5-6), and was not related to metacognitive bias (see Supplementary Results 7). There was no effect of confidence_lag2_, likely due to effects being captured by the confidence_lag1_ term (Supplementary Table 4. Together, these findings suggest a pronounced confidence leak effect in metamemory judgements in older adults, whereby older adults were more likely to report higher subjective confidence following a previous high-confidence judgment.

### No Relation between Confidence Leak and Metacognitive Efficiency

Past work on visual metacognition has shown that higher confidence leak values were associated with lower metacognitive efficiency, presumably because the confidence leak introduces noise into the signal, thereby causing lower metacognitive efficiency.^57^ We thus investigated the relationship between the m-ratio and confidence leak (individually estimated, see *Methods: Individual Confidence Leak Estimates* and Supplementary Results 9-10 for details) in the present data, with a linear regression revealing that individuals’ extent of confidence leak was not associated with m-ratios in either sample (**MERLIN:** *β*=-0.31, *p*=.14; **BASE-II:** *β*=0.03, *p*=.25) (Fig. 2G-H; see Supplementary Results 9 for full model results).

### Age Differences in Neural Correlates of Metamemory

Next, we examined the brain regions supporting confidence judgments in younger and older adults to examine how these might contribute to individual differences in the behavioral components of metamemory. To this end, we carried out whole-brain fMRI analyses to examine commonalities and age differences in activity related to confidence judgments (i.e., confidence judgement trials relative to active control trials, in which participants pressed an instructed button) and activity related to varying confidence levels (i.e., high confidence trials relative to low confidence trials) in the MERLIN study where the task was carried out during fMRI scanning. Below, we report results surviving family-wise error correction at *p*<.05.

### Age differences in bilateral putamen confidence-judgement-related activity

A whole-brain analysis to ascertain brain regions commonly active in the making of a confidence judgement relative to active control trials in younger and older adults indicated increased activity for both groups in a number of brain regions typically associated with metamemory or metacognitive judgements, including the dACC/pre-SMA, superior frontal gyrus, a cluster spanning the cerebellum, lingual gyrus and fusiform areas, the parahippocampal gyrus, precuneus, bilateral pallidum/thalamus, bilateral orbital gyrus/insula, postcentral, IFG, and cuneus/precuneus amongst others (Fig. 3A; Supplementary Results 11). The opposite contrast control>confidence revealed increased activity in sACC, frontal superior medial area, and right middle cingulate across both age groups (Fig 3A; Supplementary Results 11). To assess age differences in areas active in the making of a confidence judgement, a whole-brain analysis contrasting confidence trials with control trials between younger and older adults was carried out. Results showed greater activation in the bilateral putamen for younger adults than older adults during confidence relative to control (Fig. 4A-B; Supplementary Results 11), indicating that unlike younger adults, older adults did not upregulate activity in the putamen during confidence trials. There were no regions in which older adults showed enhanced activation during confidence judgments. No significant age differences were found for the opposite contrast (control>confidence) at the specified threshold.

**Figure 3.**
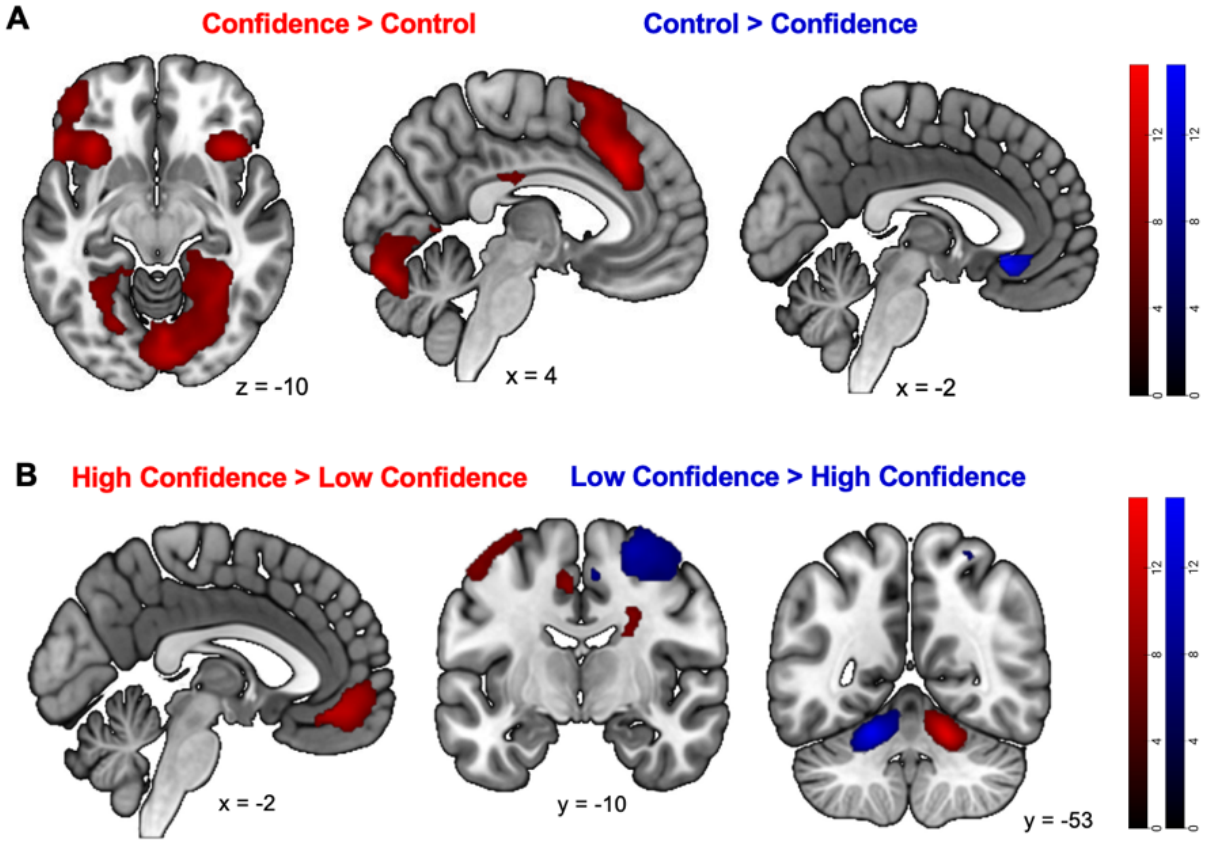
Brain regions commonly activated by both younger and older adults during metamemory decisions (confidence-judgement-related and confidence-level-related). Activation maps showing clusters significantly active for both younger and older adults within the **A** confidence versus control contrast (red: confidence > control, and blue: control > confidence), and in the **B** confidence-level-related contrast (red: high confidence > low confidence, and blue: low confidence > high confidence). All clusters depicted are those surviving thresholding at *p*<.05, FWE-corrected, *k*=20 voxels.

**Figure 4.**
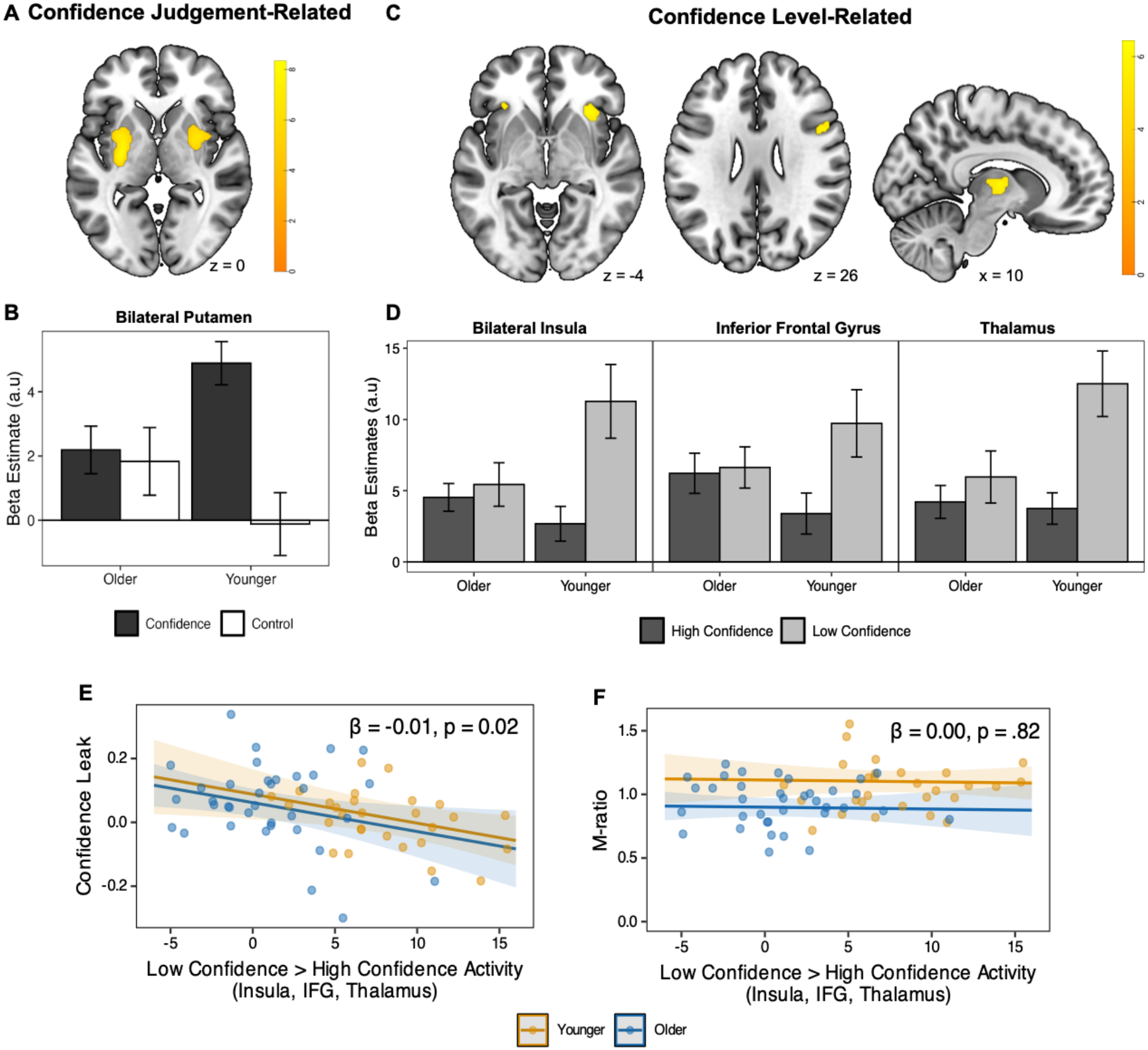
Confidence leak relates to a lack of fronto-thalamic upregulation during low confidence judgements. **A** Clusters in the putamen (yellow) from age difference analysis (younger>older) of confidence>control, surviving thresholding at *p*<.05, FWE-corrected and *k*=20 voxels. **B** Plotted beta estimates extracted from confidence and control relative to baseline respectively, averaged across the two putamen clusters. The age differences are driven by the modulation exhibited by younger adults between confidence and control, but the lack thereof for older adults. **C** Areas showing differences in activation between younger and older adults for low>high confidence (*p*<.05, FWE corrected, *k*=20 voxels). Clusters in the bilateral insula, right IFG and right thalamus, which **D** exhibited greater upregulation in low confidence compared to high confidence for younger adults, but not for older adults. **E-F** Beta estimates for these areas (averaged across the four regions due to high correlations) regressed against the confidence leak and m-ratio estimates. **E** There was an inverse association between the amount of upregulation in low>high confidence and confidence leak, such that those with less difference between low confidence and high confidence, or greater activation in high confidence than low confidence, were those who experienced greater confidence leaks. **F** There was no association between activation differences in these regions and the m-ratio. Error bars and shaded areas depict mean and 95% CI.

### Higher engagement of fronto-thalamic regions during low confidence by younger adults than older adults

Next, we assessed which brain areas showed differential activity during the making of either a high confidence (rating of 3 or 4) or a low confidence (rating of 1 or 2) judgement. Areas active for high>low confidence common to both age groups included a cluster spanning the right cerebellum and lingual gyrus, the frontal medial orbital/sACC, the right caudate, the left postcentral and the left middle cingulate/SMA (Fig. 3B; Supplementary Table 11). For low>high confidence judgements, whole-brain analyses revealed common regions for younger and older adults in the left cerebellum, right postcentral and the right middle cingulate/SMA (Fig. 3B, Supp Table 11). No areas showed significant age differences for high>low confidence judgements. For low>high confidence judgements, younger adults showed increased activity in the bilateral anterior insula, right ventrolateral thalamus and right inferior frontal gyrus (IFG) compared to older adults. As depicted in Fig. 4C-D, the age differences in these areas were driven by older adults not upregulating activity for low-confidence judgments (Fig. 4C-D, Supplementary Table 11). There were no regions in which older adults showed enhanced activation for low>high confidence.

### Confidence Leak Related to Decreased Monitoring Activity During Low Confidence

The analyses of neural activation showed that older adults exhibit decreased upregulation of activation for confidence in the putamen, and in low-confidence trials in fronto-thalamic regions suggestive of less efficient monitoring. At the same time, behaviorally older adults were more likely to use previous trial confidence to make a confidence judgment. Thus, it is possible that such leak effects may be particularly likely in individuals who show less pronounced upregulation of monitoring-related activation. To test this association, we performed hierarchical linear regressions predicting the confidence leak by activation estimates. A group term and beta estimates from the areas showing age differences in activation (averaged bilateral putamen *(putamen)* from confidence>control, and averaged bilateral insula, IFG and thalamus activation *(fronto-thalamic)* in low>high) were included as predictors. The model explained a significant proportion of variance in confidence leak across participants (*R*^2^=.14, *F*(3,60)=3.15, *p*=.031, adj. *R*^2^=.09). The extent of fronto-thalamic activity upregulation in low>high confidence significantly predicted the amount of confidence leak (*β_fronto-thalamic_*=-0.01, *p*=.018), with less modulation between high confidence and low confidence trials associated with a stronger confidence leak effect across both younger and older adults (Fig. 4E; Supplementary Results 12). Putamen activation for confidence>control showed no significant association with the confidence leak (*β_putamen_*=-0.003, *p*=.57). Additionally, fronto-thalamic activity was not significantly predictive of m-ratios (*β_fronto-thalamic_*=0.00, *p*=.65; Fig. 4F) (see Supplementary Results 12 for full model results and direct tests of coefficients). Taken together, individual differences in the extent to which younger and older individuals activated the insula, IFG and thalamus during low confidence decisions were specifically related to a lower amount of confidence leak.

### Longitudinal Changes in Metamemory

Thus far, we found that older adults exhibit lower metacognitive efficiency and higher confidence leaks than younger adults in two independent datasets using different associative recognition memory tasks. However, these group differences do not necessarily reflect age-related changes, but might be due to cohort effects affecting levels^73^ (see also^74,75^). To examine how different aspects of metamemory might be changing across an individual’s lifespan, we next investigated within-person changes in metamemory efficiency and the confidence leak as participants grew older. Individuals in BASE-II were tested up to four times across a span of 10 years on the same associative recognition memory task (see Methods), allowing for an examination of within-person changes in metamemory.

All models included regressors for baseline age at, and time in years since, the first measurement occasion to assess the impact of within-person changes over time as a function of chronological age. This is due to the wide range of ages at baseline, resulting in the oldest of the younger adult group being well into midlife at the end of the follow-ups. The mean baseline age for the older age group was M_age-baseline_=70.5 years (SD=3.87 years, range=60.7–88.4 years) with a median follow up of 6.83 years (max. follow up=10.6 years). The mean baseline age for the younger group was M_age-baseline_=31.2 years (SD=3.54 years, range=23.6–46.4 years) with a median follow up of 8.33 years (max. follow up=10.7 years).

### Differential Effects of Retest on Accuracy versus Confidence-Related Measures

Before assessing longitudinal measures of change, we first sought to model and assess retest effects. Longitudinal studies result in accumulated exposure to the cognitive test at hand, and these retest effects can conceal the true rate of change.^18^ While the nature of retest effects on memory performance has been well documented,^18,76,77^ the effects of repeated exposure on metamemory over and above the effects of accuracy are relatively less known. We thus examined the presence, and if so, form of retest effects on the different measures of interest i.e., mean confidence, d’, meta-d’, m-ratio and confidence leak. For each metric of interest, model comparisons were carried out between the main longitudinal model without any retest effects modelled, and three other models each with a different form of retest effect modelled (constant, growing or diminishing; see *Methods* for details and Supplementary Results 13 for detailed results).

Across all measures, modelling retest effects always produced better model fit compared to a model without any retest effects included (see model comparisons in Supplementary Results 13). Notably, model comparisons revealed differential retest effects for memory performance versus confidence-related measures. In large congruence with past work, the effect of retest upon memory performance (d’) appeared to operate in a constant manner, with an initial increase due to retest effects that remained constant across later time points (Supplementary Results 13). Older adults showed strong retest effects (*β_old_*=0.131, 95% CI [0.074, 0.188], *p*<.001) that were descriptively higher in magnitude but not significantly different than the retest effects for younger adults (*β_young_*=0.006, 95% CI [-0.135, 0.146], *p*=0.94; *β_interaction_*=- 0.137, 95% CI [-0.284, 0.010], *p*=0.06).

Conversely, mean confidence, meta-d’, the m-ratio, and the confidence leak effect were all better represented by a linear retest effect such that each exposure had an additive effect upon these metacognitive metrics (Supplementary Results 13). There was a similar pattern for mean confidence in younger and older adults (*β_old_*=0.043, 95% CI [0.009, 0.077], *p*<.001; *β_young_*=0.021, 95% CI [-0.033 – 0.075], *p*=0.45; *β_interaction_*=-0.024, 95% CI [-0.107, 0.058], *p*=0.56). Both younger and older adults showed similarly significant retest effects for meta-d’ (*β_old_*=0.034, 95% CI [0.000, 0.069], *p*<.05; *β_young_*=0.034, 95% CI [0.027, 0.238], *p*<.05; *β_interaction_*=0.087, 95% CI [-0.008, 0.181], *p*=0.072). For the m-ratio, only younger adults, but not older adults showed significant retest effects (*β_old_*=0.012, 95% CI [-0.002, 0.027], *p*=0.08; *β_young_*=0.061, 95% CI [0.031, 0.091], *p*<.001; *β_interaction_*=0.048, 95% CI [0.013, 0.084], *p*<0.01). Diminishing retest effects never explained the data better than the other forms. In the following sections, all reported longitudinal results derive from exposure-corrected models including the respective best-fitting form of retest effects (see Fig. 5 for exposure-corrected and unadjusted slopes).

**Figure 5.**
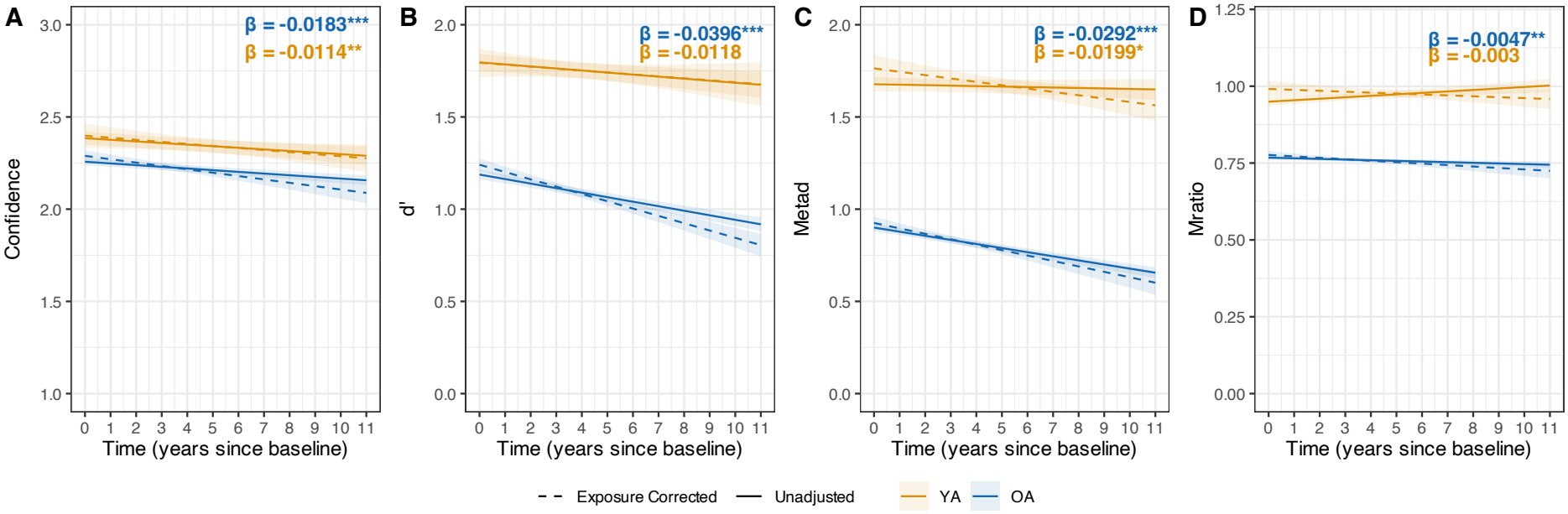
Longitudinal changes in metametrics for both younger and older adults over 10 years in BASE-II. Results from longitudinal mixed effects models predicting four main metamemory metrics for younger (orange; mean baseline age = 31.6 years) and older (blue; mean baseline age 70.4 years) adults as a function of time. Shaded areas depict 95% CI of the estimates. Solid lines represent exposure uncorrected slopes, while the dashed lines represent the change over time accounting for exposure effects (each measure modelled using the best-fitting exposure type; see Methods). Significance: *\*p*<.05. *\*\*p*<.01. *\*\*\*p*<.001. **A** Both older and younger adults showed decreases in mean confidence (metacognitive bias) over time. **B** d’: First order performance in the memory task (in signal-to-noise ratio units) declined for only older adults. **C** Meta-d’: Metacognitive sensitivity (in signal-to-noise ratio units) showed declines for both older and younger adults. **D** M-ratio: Metacognitive efficiency (meta-d’/d’) exhibited declines only for older adults over time, with no significant changes over time for younger adults.

### Aging Related Declines in Metacognitive Efficiency

Longitudinal changes in all metrics were assessed through mixed-effects models predicting the given metric by time (in years since baseline), baseline age (z-scored within group), a regressor to represent (the winning) retest effects, and a group interaction term as fixed effects. Random slopes were tested, but these did not explain additional variance, and therefore only random intercepts per subject were included.

Over time, older adults showed declines in d’ (*β_time_*=-0.039, 95%CI [-0.047,- 0.032], *p*<.001), mean confidence (*β_time_*=-0.018, 95%CI [-0.026,-0.011], *p*<.001), meta-d’ (*β_time_*=-0.029, 95%CI [-0.037,-0.022], *p*<.001) and the m-ratio (*β_time_*=-0.005, 95%CI [-0.008,-0.001], *p*<.01) (Fig. 5). The younger adult group showed no change in memory performance indexed by d’ (*β_time_*=-0.012, 95%CI [-0.028,0.005], *p*=.16) or in m-ratios (*β_time_*=0.003, 95%CI [-0.007,0.001], *p*=.19), but significant decline in both mean confidence and meta-d’ over time (mean confidence: *β_time_*=-0.011, 95%CI [-0.019,-0.004], *p*<0.01; meta-d’: *β_time_*=-0.020, 95%CI [-0.035,-0.005], *p*<0.01) (Fig. 5; see Supplementary Results 14 for full model results).

We thus observed that older adults exhibited declines in both d’, meta-d’, and in the m-ratio. Descriptively, declines in the m-ratio were more subtle than those in meta-d’. The longitudinal decreases in m-ratio, which accounts for changes in d’, indicates that there are subtle declines in metacognitive abilities over and above age-related changes in memory performance.

### Confidence Leak Increases Over Time in Aging

Next, we sought to understand whether there are longitudinal changes in the factors contributing to confidence computation, particularly the confidence leak, over time. To this end, we tested a longitudinal version of the cross-sectional age-comparative mixed effects model predicting trial-level confidence from current and past trial influences. In addition to the previous model, change over time was tested by including time (in years) since baseline, as well as baseline age, and the regressor to represent retest effects.

In line with, and extending our initial cross-sectional results, the extent of the confidence leak became stronger over time for both older and younger adults (*β_time*OA*confleak_*=0.003, 95% CI [0.002, 0.004], *p*<.001; *β_time*YA*confleak_*=0.003, 95% CI [0.0004, 0.0054], *p*<.01) (Fig. 6A). The extent of change in confidence leak over time additionally interacted with baseline age for older adults indicating that aging-related increases in the confidence leak were greatest among individuals who were older at baseline (*β_time*OA*baseline-age*confidence-leak_*=0.002, 95%CI [0.0002,0.0032], *p*<.05) (Fig. 6B). More concretely, the increase for those at the mean age of 70.4 years at baseline within the older adult’s group was less pronounced than the increase for older adults at 74.3 years, that is, individuals who were one standard deviation older at baseline.

**Figure 6.**
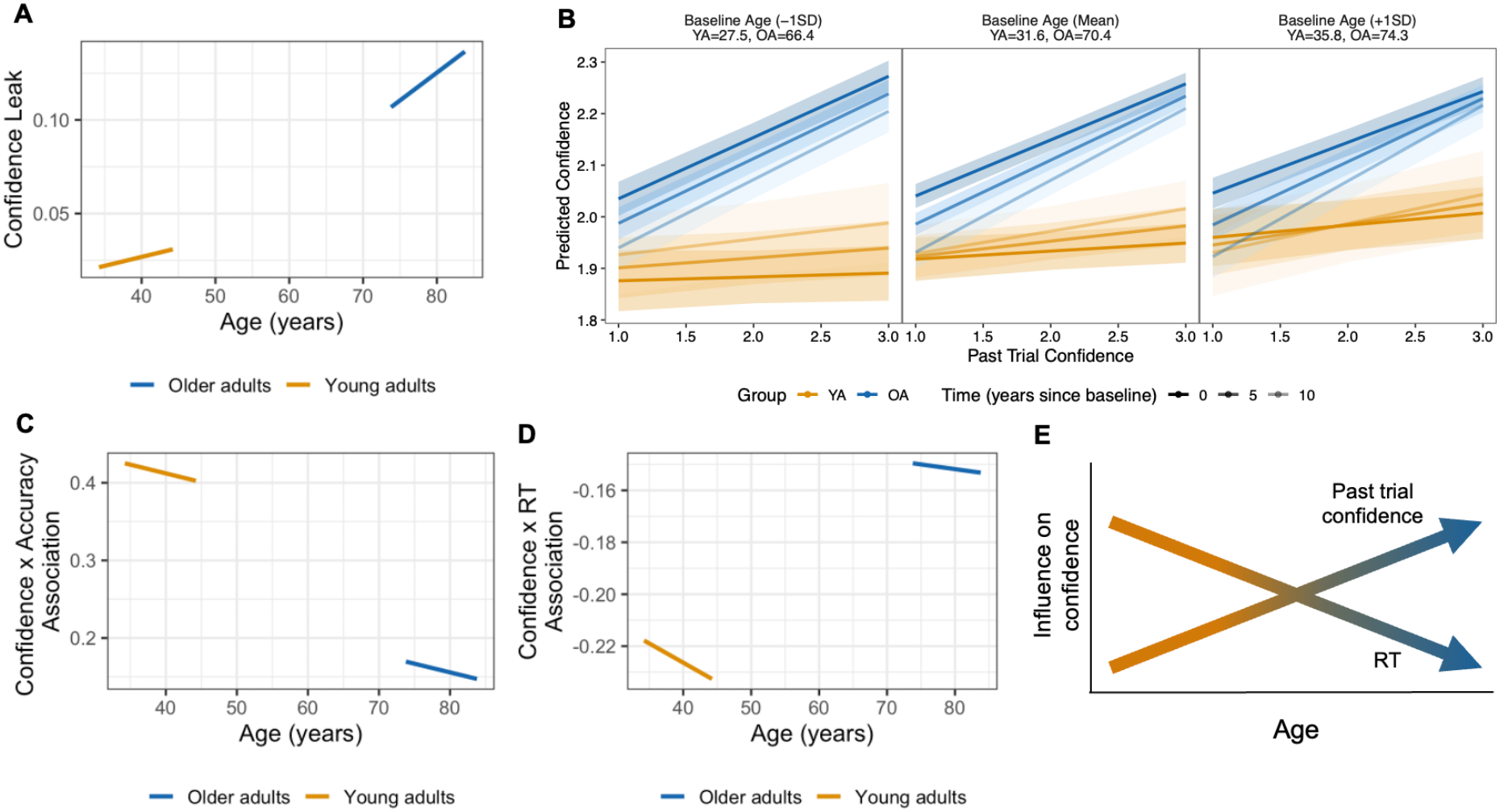
Longitudinal changes in the influences on trial-level confidence judgements. Results from longitudinal hierarchical mixed effects model predicting trial-by-trial confidence ratings by current trial accuracy, response time (RT), and past trial confidence. **A** The confidence leak effect increased longitudinally over time, and **B** became stronger over time for those who were older (baseline age refers to within-age-group z-scored baseline age). **C** Accuracy became less predictive of confidence over time, in a similar fashion for both younger and older adults. **D** There was a weakening of the confidence-RT relationship over time. **E** Schematic depiction of potential reweighting of influences over the course of aging, based on observed longitudinal results. The influence of RT on confidence becomes weaker, while the influence of confidence history becomes stronger.

The accuracy-confidence association decreased similarly over time within both age groups (*β_time*OA*accuracy_*=-0.002, 95% CI [-0.004, -0.001], *p*<.05, *β_time*YA*accuracy_*=-0.002, 95% CI [-0.006, 0.002], *p*=0.93, *β_group-interaction_*=0.0000, *p=*0.07) (Fig. 6C). The RT-confidence relationship became slightly stronger over time for younger adults (*β_time*YA*RT_*=-0.002, 95% CI [-0.0028, -0.0003], *p*<.05), and moreso for the younger adults who were older at baseline (*β_time*YA*baseline-age*RT_* =-0.002, 95% CI [-0.0029, - 0.0002], *p*<.05) (Fig. 6D). In older adults, there was an interaction of RT with baseline age such that the older among the older adults exhibited a weakening in the RT-confidence relationship over time (*β_time*OA*baseline-age*RT_*=0.001, 95% CI [0.0004, 0.0016], *p*<.001). These age-dependent longitudinal changes in RT significantly differed between the younger and older adult groups (β*_group-interaction_*_\**time*baseline-age*RT*_= −0.0026, 95% CI [-0.0040, -0.0012], *p*<.001) (Fig. 6D). Thus, longitudinally the RT-confidence relationship changed differently for the younger versus older groups, showing age-dependent changes. It became stronger over time (i.e., more negative) for the younger adults with higher baseline age, but weaker over time (less negative) for older adults with higher baseline age, as indicated by a significant group × time × baseline age × RT interaction.

Taken together, with increasing age, the longitudinal association between RT and confidence becomes weaker, while the influence of past-trial confidence on current confidence increases, potentially suggesting shifts in their relative contributions (or weighting) to the making of confidence judgments with age (Fig. 6E).

## Discussion

There has been longstanding debate about the effects of aging on metamemory. Age differences have not been consistently observed and, when present, often thought to instead reflect age differences in memory performance.^25^ Yet, it remains essential to understand if, how, and why metamemory changes over the course of normal human cognitive aging, given that memory confidence guides decisions. Returning to our initial analogy of an older individual taking their medication in the morning: when they later try to recall if they indeed took the medication, the memory may be unclear. However, being certain about having had breakfast and, knowing that they usually take their pills right after, they may erroneously attribute their confidence in having had breakfast this morning, and in usually taking their medication right after, to confidence in having taken their medication this specific morning. Thereby, their confidence about a prior memory (e.g., breakfast) leaks into their confidence about the current memory (e.g., taking the medication).

In the present work, we comprehensively investigated age differences and age-related changes in aggregate and process-specific aspects of metamemory across two independent studies using different associative recognition memory paradigms. We found that metacognitive efficiency, the extent to which confidence tracks accuracy, was lower in older adults relative to younger adults and decreased over time with advancing age, even after accounting for differences in memory performance. Additionally, aging was associated with a pronounced confidence leak in both samples, whereby past trial confidence was more likely to influence the current confidence rating. Extending the cross-sectional results, the confidence leak increased longitudinally in both age groups. The confidence leak was especially pronounced among individuals who showed diminished modulation of fronto-thalamic activity for low versus high confidence judgments, suggesting that deficits in internally directed memory monitoring and evaluative processes may be associated with a greater susceptibility to cues external to the memory signal such as past confidence. Interestingly, aging was associated with a shift in the weighting of different cues, with the decreasing influence of response fluency (indexed by RT) coinciding with an increasing influence of the confidence leak on confidence formation. Altogether, we show that aging is associated with a change in the information or sources of evidence used to construct confidence judgements when evaluating memory performance.

Across both samples, we found evidence of age differences and age-related changes in metamemory efficiency, representing the extent to which subjective evaluations of memory track objective performance. Cross-sectionally, older adults exhibited lower metacognitive efficiency than younger adults in both samples. These results were corroborated longitudinally; we observed declines in metacognitive efficiency over time only among older adults. Critically, these metacognitive efficiency declines, though subtle, persisted even after task-design efforts to equate performance between the two groups through extensive practice and after accounting for retest effects. Our trial-level analysis additionally found that memory accuracy was more predictive of confidence in younger than older adults, and the confidence-accuracy link continued to weaken in older adults over time. Our findings thus unanimously speak to declines in metamemory with increasing age. The existing discrepancy in the broader literature might come from a few interrelated sources: 1) different measures being used to quantify the confidence-accuracy relationship,^37,59^ not all of which account for performance; 2) different memory task types being used; and 3) all existing work has been cross-sectional in nature.

Importantly, much of the existing past work has focused on quantifying how well confidence tracks performance, rather than on process-specific changes in the construction of confidence judgements that may take place within aging. When it comes to making confidence judgements, historically there have broadly been two disparate, though not mutually exclusive, perspectives.^40^ One is the Thurstonian perspective,^40^ where suboptimal metacognition is thought to arise from noisy internal representations, such as a noisy memory signal. Following from this, and in line with the signal detection theory framework from which the m-ratio originates,^34–36^ confidence is thought to be a direct scaling of decision strength.^40^ Accordingly, the m-ratio is an ideal-observer model where a memory decision is first made based on the magnitude and direction of internal (potentially noisy) evidence,^34,35^ in this case internal memory signal. Confidence then reflects the magnitude of that evidence relative to the decision criterion. Higher absolute evidence relative to the criterion produces greater confidence. The m-ratio and the signal detection framework therefore make the implicit assumption that both memory and metamemory decisions are made on the basis of the same information, i.e., the memory signal.^34–36^ Alternatively, the Brunswikian perspective^40^ posits that confidence judgments are made based on cues external to this internal memory signal. These cues available to a person might or might not be veridical. In this context, our results suggest that older adults, relying less on evaluations of their memory strength,^44,45^ may instead rely on external cues like their past trial confidence as an external cue upon which to base their next judgments. In our example of an older individual taking their medication, their internal representation of the memory of taking their medication might be noisy, and they may instead base their judgement on the cue of their confidence in having had breakfast.

Therefore, independent of declines in aggregate indices of metamemory such as the m-ratio, aging may result in changes to the *way in which* a confidence judgment is constructed, that is, in the sources of information upon which they are based. Accumulating literature in younger adults has shown that factors additional to the memory signal itself such as response fluency or past-trial confidence might influence local confidence responses.^41,55,56,58,78^ Building on these findings, our analyses of trial-level processing dynamics found that both younger and older adults indeed relied on additional factors external to the memory signal used to inform first-order decisions when making confidence judgments about those memory decisions. Consistent with past work showing response fluency (as quantified by response time) to serve as an external cue used to make confidence judgements,^49–52^ we found that faster responses were predictive of higher confidence ratings for both younger and older adults. Notably, the response time-confidence link was less pronounced for older adults and continued to weaken over time. Critically, we found evidence of a confidence leak in older adults whereby past trial confidence positively influenced current-trial confidence. The confidence leak is a temporal autocorrelation or serial dependency of confidence on a trial-by-trial basis, indicating that prior confidence evaluations provide or generate information that can be incorporated into the following trial as part of the information available for the making of the confidence judgement. There was no corresponding leak effect in younger adults cross-sectionally. However, across both age groups, the confidence leak became stronger over time as individuals got older. These changes remained robust after accounting for paradigm-specific factors and longitudinal retest effects, suggesting that the leak is not a confound of stimuli and study-design specific features.^57^

To the best of our knowledge, the confidence leak effect has been little examined in the general metacognition literature; mainly in perceptual metacognition,^56,57^ rarely in metamemory (and never for associative recognition memory),^79,80^ and never in older adults. Our results thus serve as the first indication of a confidence leak in metamemory in aging, suggesting an increasing leakage of confidence from the past trial over and above the influences of accuracy and response time when making the following confidence decision. This indicates that there may be altered information weighting in the process of constructing confidence judgements, whereby prior confidence is used as part of the metacognitive evaluative process.

One previous study using a perceptual task found a confidence leak in healthy younger adults, which was negatively correlated with metacognitive efficiency.^57^ In contrast, we did not observe a confidence leak in younger adults or evidence for a link to metacognitive efficiency across both examined samples. However, this need not be surprising – as discussed, the m-ratio represents on average how well confidence tracks memory accuracy, while the confidence leak represents how much an individual’s past trial confidence influences their current trial confidence. In line with the Brunswikian perspective, it is not necessary that the external cues an individual uses are imperfect – in some cases or for some individuals the cue-criterion relationship may be valid and veridical, while not for others and only serving to introduce greater noise into the signal.^48^ Therefore, even in light of similar metacognitive efficiency, the sources of information upon which confidence judgements are made may still differ. Two individuals with similar values of metacognitive efficiency may base their confidence judgements on differing sources of information. Therefore, investigating influences on the confidence construction process gives us more insight into how the process of making metamemory decisions might be altered in aging beyond aggregate measures like the m-ratio.

Similarly, investigating neural processes during confidence judgements may give insight into age differences in the confidence computation process. We found that older adults exhibited neural activation patterns similar to younger adults during metacognitive judgements. However, older adults showed decreased engagement of the putamen during confidence judgements, and decreased engagement of the insula, IFG, and the thalamus during low relative to high confidence judgments. These regions have been implicated as core internally-directed metamemory monitoring regions.^20,62,64–67^ In healthy younger adults, both univariate and multivariate analyses have implicated the bilateral insula, IFG and thalamus in the making of confidence judgements and in tracking confidence level.^62,64,65,68,81–83^ In particular, the insula is part of an online monitoring mechanism of internally-generated signals that shows pronounced age differences in activation during decision making under uncertainty.^84^ The thalamus too has been implicated in the tracking of uncertainty, with older adults shown to exhibit a dampening of uncertainty adjustment in this region.^66^ The pattern of enhanced activation for low confidence seen in younger adults is congruent with the role of these areas in monitoring in periods of uncertainty. In older adults, deficits in the engagement of monitoring processes may lead to a greater susceptibility of confidence from the previous trial influencing the current trial confidence.

Accordingly, we found that the engagement of fronto-thalamic regions for low versus high confidence was associated with the confidence leak, such that decreased engagement of these regions during low confidence judgements was closely related to a stronger confidence leak. This effect was similarly present in both older and younger adults, and was specific to the confidence leak as there was no association with the m-ratio. It is possible that older individuals are unable to engage regions to monitor internal memory strength as effectively as younger adults and thus resort to using heuristics^48^ such as the past trial confidence, thereby resulting in a confidence leak. However, the causal direction of this relationship remains in question – does less monitoring result in greater susceptibility to the leak, or does the reliance on past trial confidence result in less monitoring processes taking place?

We consider three possibilities of why the confidence leak might occur in aging. First, metacognitive monitoring is a computationally taxing higher-order process with metacognitive reports requiring substantial cognitive effort,^55,61^ particularly in cases when memory judgements are more difficult to make, as when familiarity is high.^30^ Accordingly, it is possible that, in carrying out the memory tasks in our two paradigms, older adults identified the memory task as the more challenging task, while the confidence task, potentially perceived as an intuitive task, was not as closely monitored, thereby resulting in a greater confidence leak as a heuristic.^48^ Older adults may thus selectively allocate cognitive resources during resource-demanding processes as a trade-off to prioritize performance on the memory task.^85–87^

A second possibility is that older adults actively rely more on memory-extraneous cues (i.e., external processing dynamics) when making metamemory judgements^88,89^ as a form of compensation due to an overall appraisal of declining memory abilities.^45^ A longitudinal study found that subjective memory complaints did not reflect age-related memory changes, but were instead related to age-based stereotypes, depression, and concerns about aging.^45^ Another study in older adults found that lower general beliefs in one’s memory abilities were related to an avoidance of relying on memory retrieval in cognitive tasks, favoring alternative strategies.^90^ Older adults may thus, believing themselves to have diminished memory abilities, choose to rely more on cues from the processing experience and integrate this information into the formation of a confidence judgement as a proxy for reliance upon their own memory as a strategy to mitigate perceived memory declines.^91^

Third, high confidence might serve as a strong positive reinforcing signal,^92–94^ as there is evidence for a positivity bias in older age,^95,96^ with older adults tending to overweighing emotional information.^97^ Fleming et al.^56^ provided evidence that *prospective* judgements of performance can be modelled as trial-by-trial updates based on previous subjective performance. Although in our studies older adults did not explicitly make a prospective judgement, having made a high confidence judgement on one trial, they may then expect good performance and therefore exhibit high confidence on the next trial. Indeed, computational perspectives have proposed a continuous tracking of the evidence in favor of a decision, which can also apply to confidence judgements.^98,99^ In younger adults, biasing confidence levels with false feedback has a positive effect on future task performance.^100,101^ Trials with (justified) high confidence may thus cause a change in affect, putting older adults in a better mood and setting them up for higher expectations of their general memory performance, resulting in a confidence leak to the next trial. If this were the case, it might be of interest to assess in future work whether the confidence leak would impact global confidence estimates from pre to post-test or be modulated by false feedback.

One additional element following from our results is whether aging might also be associated with changes in the *relative* weighting of cues to inform confidence, such that the increasing reliance on previous confidence corresponds to decreasing reliance on RT information. Our longitudinal findings are suggestive of such a shift. In younger adults, the association between current confidence and memory response time became stronger over time, whereas in older adults it became progressively weaker over time in the older individuals among the older adults group. At the same time, reliance on previous confidence increased longitudinally in both age groups, with this increase being additionally strongest for older individuals among the older adults. Aging therefore appears to be accompanied by a reweighting of the information used to construct confidence: the longitudinal weakening of the RT–confidence association coincided with a strengthening of confidence leak, consistent with a shift away from reliance on current response fluency toward greater reliance on previously formed confidence judgments. This may be adaptive – general motor slowing in older adults^102,103^ may reduce the informativeness of RT as an informative cue, thus resulting in this reweighting.

The present work has several limitations that should be considered when interpreting the findings. An important consideration is that our tasks were not specifically designed to target the confidence leak, and we did not find evidence of serial dependency in confidence judgements in younger adults. However, as discussed above, our instance of the confidence leak may differ from that previously observed in healthy younger adults,^57,79^ with the neural findings of less fronto-thalamic engagement in those with a greater confidence leak supporting our interpretation of differences in internal memory monitoring leading to greater cue utilization as in a Brunswikian interpretation.^41,48,104^ However, future work should establish a more direct neural analogue of the behavioral confidence leak observed here. Unfortunately, the limited temporal resolution of fMRI and not-well-characterized age-related vascular changes complicate assessments of serial dependencies in neural data in an aging context.^105^ Other functional modalities like EEG may be better suited. Future work might also investigate whether information for the confidence decision also originates from influences more distal to first order processes (such as global metacognitive beliefs) in addition to the post-decisional processing factors we assessed. Examination of how trial-level factors like the confidence leak and global metacognition interact will be important to understand if older adults update global beliefs as a result of the confidence leak, how these global beliefs may in turn impact specific metacognitive decisions, and whether global metacognition may reveal which older adults are most susceptible to the confidence leak. Finally, careful computational modelling and further experimental work (aiming to manipulate the confidence leak) may help to better characterize the possible origins of the confidence leak we discuss and understand the potential causal direction of observed brain-behavior associations, which our data are unable to speak to.

The present work highlights the crucial importance of studying metamemory in aging individuals for whom altered confidence computation processes might be expected.^63,106^ It is essential to recognize when one’s metamemory is suboptimal as deficits in metacognitive monitoring can lead to impaired control of behavior.^107^ Returning once again to our initial example – it would be dangerous for an older individual to incorrectly conclude they took their medication due to erroneously attributed high confidence resulting from a confidence leak. Assessing component processes involved in metacognitive judgments can help us understand when and how to intervene, and who may best benefit from such an intervention. A better understanding of age-related declines in metamemory will thus allow for further endeavors to mitigate the effects of metamemory deficits through learning strategies and interventions.^108,109^

## Methods

The data used for this paper come from two independent studies, Sample I (the MERLIN study) and Sample II (BASE-II). The MERLIN study includes cross-sectional behavioral and task fMRI data, while the BASE-II includes both cross-sectional and longitudinal behavioral data from a large aging cohort. Unless otherwise specified, all preprocessing and analysis pipelines were kept consistent across the two. Where relevant, corrections for multiple comparisons were carried out and are reported in text.

### Sample I - MERLIN

The data for Sample I were collected as part of a larger study, partially reported upon in Fandakova et al.^30^ The present analyses pertain only to the behavioral and fMRI data collected from the study.

### Participants

Of the initial 74 participants who took part in the study, one younger adult and three older adults did not complete the study and were excluded. An additional five older adults were excluded due to insufficient fMRI data quality (described below), and one younger adult due to being an outlier in meta-d (z-score > 3.29), leaving a final sample of 28 younger adults (M_age_=24.6 years, SD=2.14 years, range=20–28 years, females=15) and 36 older adults (M_age_=70.9, SD=2.22, range=65-76 years, females=19). Participants had no psychiatric or neurological history, were right-handed native German speakers, and had corrected-to-normal vision. Older adults were additionally screened with the Mini-Mental State Exam (MMSE)^110^ to ensure none scored below the 26-point threshold. The study received ethics approval from the Deutsche Gesellschaft für Psychologie. All participants provided informed consent and were compensated for their participation.

Both the behavioral and fMRI data were checked for data quality and completeness. No participants were excluded on basis of the behavioral criteria, which were missing more than 35% of trials in either the memory or confidence period, or not utilizing the entire confidence scale. To ensure the fMRI data were of good quality and without excessive motion, framewise displacement (FD)^111^ was calculated. The threshold for FD in a run was set at 0.5mm, and a participant was excluded if they had mean FD greater than 0.5mm per run in two or more runs. Based on this, five older adults were excluded.

### Study Paradigm

The study spanned two days. The first day served as the learning period, and the main associative recognition task was carried out on the second day (ca. 24 hours later) inside the MRI scanner (see Supplementary Methods 1).

### Encoding (Day 1)

On the first day, participants were shown randomized unrelated scene-word pairs and asked to memorize these using a strategy involving the creation of a vivid integrated image of the scene and word together.^112,113^ The scene-word pairs were derived from a pool of 580 scene images and 580 words stimuli. Half of the scenes were indoors and half outdoors, with neither humans nor animals present. The words were all concrete nouns, restricted in phonetic syllables, length, and frequency (see Fandakova et al.^30^ for further details on stimuli).

After an initial practice block of 10 trials (not included in main task), the learning phase began in which scene-word pairs appeared on a black background for 4s each. Participants were asked to first memorize each pair using the imagery strategy and then provide a rating on a 4-point scale of how well they were able to form the integrated image of the pair.

Participants then underwent a cued-recall phase. The scenes learned in the previous learning period were presented and participants had to verbally recall the associated word. There was no constraint upon recall time, and accuracy was immediately recorded by the experimenter. Additionally, regardless of recall accuracy, the correct scene-word pair was presented for 3s to facilitate learning of the picture-word pair. To achieve a recall success of approximately 50% in both groups, task difficulty was adjusted in two ways: younger adults studied 440 pairs and completed only one block of cued-recall, while older adults studied 280 pairs and completed two blocks of cued-recall.

Finally, there was a final cued-recall phase similar to the previous phase, with scenes serving as a cue to recall the associated word, but without the feedback of the correct pair. All scene-word pairs from this final cued-recall phase were categorized into either high-quality or low-quality pairs individually for each participant. High-quality pairs were those pairs for which the participant was able to recall the correct word when presented with the corresponding scene cue in the final cued-recall phase, while low-quality pairs were defined as those pairs where the participant was either unable to recall the related word or recalled an unrelated word when presented with the corresponding scene cue.

### Recognition (Day 2)

Participants were invited back the following day to carry out the associative recognition memory task while in the scanner. The task consisted of 5 blocks, with 100 trials per block (80 experimental trials and 20 control trials). In each of the 400 experimental trials, scene-word pairs were presented for 3.5s. Of these, 140 trials had intact scene-word pairs (the same pairs as presented the day before), 140 trials had rearranged pairs (where both the scene and word had been seen the day before, but as part of different pairs), and 120 trials had new pairs (where neither the scene nor word had been seen the previous day). For each of the intact and rearranged conditions, 70 of the pairs were high-quality pairs and 70 pairs were low-quality pairs (as designated based on the final cued-recall session from the previous day). In the cases where younger adults’ learning success did not allow for this, the high- and low-quality pairs were split in half between intact and rearranged pairs. For the older adults, all studied pairs were used as they studied fewer pairs than younger adults.

In each of the 400 experimental trials, participants made a memory and a confidence decision. In the memory decision, participants had to indicate whether the scene-word pair shown was an old pair (intact) or a new pair (new or rearranged). After their memory decision, they provided a rating of how confident they were on a 4-point scale. A jittered fixation (500-6500ms) was presented after each memory and each confidence decision. Additionally, in the 100 control trials across the 5 runs, participants were asked to press either the left or right button while viewing a scrambled image with the letters “XXXX” or “YYYY” in lieu of a memory recognition decision, and to make a confidence decision proxy by pressing the button corresponding to the number of stars displayed on the screen.

### Sample II – BASE-II

The data for Sample II were collected as part of the Berlin Aging Study II (BASE-II).^70–72^ BASE-II is a multi-disciplinary, multi-institutional longitudinal study investigating cognitive, neural, physical, and social conditions associated with successful aging. For an extensive study description, please refer to the study’s website (https://www.base2.mpg.de/en) and relevant papers.^70,72^ Here, we utilize behavioral data from an associative recognition memory task^68^ collected from younger and older adults at the Max Planck Institute for Human Development (Berlin, Germany) at four timepoints between 2013 and 2024 (session 01: 2013–2015; session 02: 2015–2016; session 03: 2018–2020; session 04: 2022 - 2024).

### Participants

A total of 1588 older and 434 younger participants took part in the study, tested up to four times over a span of 11 years. Participants had no psychiatric or neurological history, were native German speakers, right-handed, and had corrected-to-normal vision. Older adults were additionally screened with the Mini-Mental State Exam (MMSE)^110^ to ensure none scored below the 26-point threshold. An unauthorized version of the German MMSE was used by the study team without permission and has been rectified with PAR (www.parinc.com). The MMSE is a copyrighted instrument and may not be used or reproduced in whole or in part, in any form or language, or by any means without written permission of PAR. The study received ethics approval from the Ethics Committee of the Max Planck Institute for Human Development. All participants provided informed consent and were compensated for their participation.

Behavioral data were checked for data quality and completeness. No participants were excluded on basis of the behavioral criteria, which were missing more than 35% of trials in either the memory or confidence period, or not utilizing the entire confidence scale. We removed 50 subjects due to accuracy below chance and 76 subjects for having an MMSE score lower than 26 at any of the available timepoints. Additionally, as the task was self-paced, trials with RTs longer than 10s were removed. An overview of the final sample (with descriptive statistics) is depicted in Table 1.

**Table 1.** Descriptive Statistics of Longitudinal Sample.

|  | **Older Adults** |  |  |  | **Younger Adults** |  |  |  |
| Session (years) | N | M<sub>age</sub> (SD) | Age Range | Newly introduced subjects | N | M<sub>age</sub> (SD) | Age Range | Newly introduced subjects |
|---|---|---|---|---|---|---|---|---|
| Ses 01 (2013-15) | 1447 | 70.5 (3.87) | 60.7 - 88.4 | - | 397 | 31.2 (3.54) | 23.6 - 46.4 | - |
| Ses 02 (2015-16) | 251 | 72.3 (4.06) | 62.5 - 83.1 | 9 | 71 | 32.8 (3.84) | 25.4 - 43.9 | 0 |
| Ses 03 (2018-20) | 898 | 75.4 (3.80) | 65.0 - 94.1 | 41 | - | - | - | - |
| Ses 04 (2022-24) | 796 | 79.2 (3.54) | 69.8 - 90.7 | 16 | 282 | 40.3 (3.51) | 32.2 -54.6 | 37 |
|  |  |  |  |  | **Older Adults** |  | **Younger Adults** |  |
| **Mean within-person follow up range** |  |  |  |  | 5.68 years |  | 5.22 years |  |
| **Median within-person follow-up range** |  |  |  |  | 6.83 years |  | 8.33 years |  |
| **Max within-person follow-up range** |  |  |  |  | 10.6 years |  | 10.7 years |  |
| **Mean observations per person** |  |  |  |  | 2.23 |  | 1.73 |  |

*Note.* Descriptive statistics of longitudinal sample. Mean age, standard deviations (SD), and range of age for older and younger adults at each testing session. Note that some individuals were newly introduced at later sessions, as well as that not all subjects attended each session – as a result the baseline data (people at session 1, used in the cross-sectional models) slightly differs from the baseline in the longitudinal models as each individuals first session was defined as their first timepoint (thus including some individuals with a baseline in session 2 or 3); see Supplementary Methods 6 for details.

### Study Paradigm

The task was carried out as part of a larger cognitive battery that spanned two testing sessions scheduled a week apart. The current task was the third task to be carried out in the first session. The face-profession pairs used in the task were created by selecting 54 unique faces were taken from the CAL/PAL Face Database^114,115^ and randomly assigning a profession to each (see Supplementary Methods 1).^68^

### Encoding

During encoding participants were shown 45 randomized face-profession pairs. Each trial contained a fixation cross for 200ms after which the face-profession pair was presented for 3.5s, with the face displayed above the profession. Participants had to decide about whether the profession fit the face by either selecting ‘fit’ or ‘doesn’t fit’ keys on a custom button box. Participants had up to 5.5s from stimuli onset to make a decision. After the encoding task, participants were asked to perform a distracted task and then carried out a surprise recognition task.

### Recognition

The recognition phase consisted of 54 trials where participants were shown face-profession. Of these, 27 were intact face-profession pairs that had been shown during encoding (target pairs), 18 trials had rearranged pairs (where both the face and profession had been scene previously but as part of a different pair) and 9 were new face-profession pairs. In each recognition trial, participants made self-paced memory and confidence decisions. For the memory decision, participants had to indicate whether they had seen the face-profession pair before by selecting either “old” or “new”. Following the memory decision, participants made a judgement of their confidence in their memory decision by providing a confidence rating on 3-point scale, with 1 meaning “not sure” and 3 meaning “very sure”.

### Behavioral Analysis – Sample I & II

Analyses on the behavioral data were carried out in using R version 4.1.1 in RStudio (R Core Team, 2021), and Matlab (version R2021a) for the computation of the m-ratio. Given the main research questions of interested (i.e., to investigate age differences or changes in metamemory processes), most analyses pertain to the confidence judgement period. Data relating to the memory period are only examined insofar as to complement these analyses, in particular for computing measures of performance on the task (d’) to account for its effects on metacognitive efficiency. Additionally, aspects of the study design and manipulations (e.g., trial condition and pair quality) were assessed as possible confounds in regard to the confidence judgements, as they may create variability in performance and thus variability in confidence ratings. Group comparisons were carried out using Student’s t-tests (or using Welch’s t-test in cases of unequal variances), or through including a group interaction term within regression or mixed effects models. Wherever possible and relevant, mixed effects models were utilized to model subject-level random effects.

### Mean Confidence

The tendency to give high confidence ratings, all else being equal (i.e., Type II bias)^37^ was assessed by comparing mean confidence (over all confidence trials) between the two groups. Furthermore, to ensure that the entire confidence scale (MERLIN: 1-4; BASE-II: 1-3) was being used, the distributions of responses were assessed and compared between the two groups to ensure there were no differences systematic differences (see Supplementary Methods 2).

### Quantification of Metacognitive Efficiency

To quantify metacognitive efficiency, the m-ratio (meta-d’/d’) was used, which is a signal detection theory-based measure.^34,37^ Within this framework, first order task performance (d’) refers to the sensory evidence available for decision making, and metacognitive sensitivity (meta-d’) refers to the sensory evidence that is available for metacognition. The m-ratio then quantifies the amount of information available for the metacognitive task while accounting for the information available for the first order task. The m-ratio was calculated using hierarchical Bayesian estimation via the Hmeta-d toolbox,^38^ which provides robust estimation by accounting for estimation uncertainty, which is particularly useful when trials are limited, as in the BASE-II data. Default prior distributions and Markov chain Monte Carlo settings were used (three chains, 1,000 burn-in iterations, 10,000 recorded samples per chain, and a thinning interval of 1). Estimate convergence was assessed by inspecting trace plots and examining the scale-reduction statistic R̂ (R*hat*),^116^ where values smaller than 1.1 indicate convergence (see Supplementary Methods 4).

Given the study-specific trial conditions in both samples (intact, new, rearranged), m-ratios were calculated with intact pairs classified as old stimuli requiring a response of ‘old’, and new and rearranged pairs were classified as new stimuli requiring a response of ‘new’, reflecting the task the participants were instructed to perform. To ensure m-ratios were not disproportionally affected by the inclusion of rearranged trials, the m-ratios were also calculated with only intact and new trials (as old and new respectively). This control analysis showed significantly high correlations with the initial m-ratio calculation combining new and rearranged as new responses (MERLIN: *r*s>.80, see Supplementary Methods 5). Thus, the calculation of the metametrics is unlikely to be biased by the inclusion of rearranged trials into the ‘new’ category.

### Trial-by-Trial Influences

To examine trial-by-trial influences upon confidence judgments, hierarchical mixed effects models were fit to the data to assess which factors (at the single trial level) would be the most influential in predicting reported confidence. These analyses were performed in R using the lme4^117^ and lmerTest^118^ packages.

A random intercept was included for each participant. The models were fit with group as an interaction term, interacting with the other fixed effects in the model, to assess group differences. Fixed effect predictors were incrementally added and model comparisons carried out at each step to identify model fit. The models tested are listed below (models 1.1 – 1.5). Given the nested nature of the models, likelihood ratio tests were used to determine the best fitting model. To assess significance of the observed effects within a group, the models were also run separately within each group (the same models as below, but without the group term).

The following predictors were included in the models as fixed effects: age group (*group*), current trial accuracy (*accuracy*), current trial memory response time (*RT*), confidence at a lag of one (i.e., confidence judgment on the immediately preceding trial; *confidence_lag1_*), confidence at a lag of two (i.e., confidence judgment two trials before the current trial; *confidence_lag2_*), and accuracy at a lag of one (i.e., on the previous trial; *accuracy_lag1_*). It is additionally possible, given the different configurations on each trial of the condition (intact/new/rearranged pair in MERLIN and BASE-II) and quality (high/low quality in MERLIN) factors, that any effect found for the lagged factors may be due to relations arising from an unintentional consecutive arrangement of trial condition and quality. Therefore, we additionally included these to model condition and quality on the previous trial (in addition to the factors of interest listed above) to evaluate the degree to which, if a confidence leak effect were to be found, it is related to the specific study design as opposed to a general effect (see Supplementary Results 4 & 6). We additionally specified random slopes for the main predictors of interest [accuracy, RT, confidence_lag1_] from the winning model (1.5), however these accounted for very little variance explained, and did not change the pattern of results (see Supplementary Results 8).

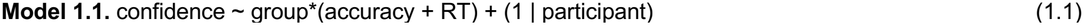

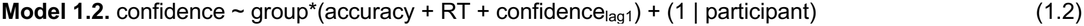

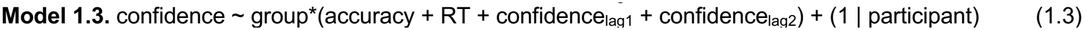

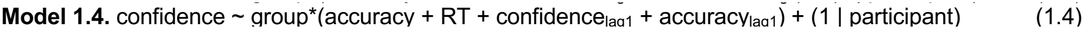

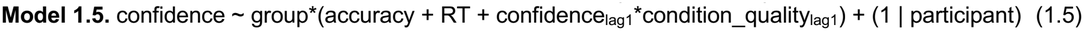

### Individual Confidence Leak Estimates

To derive an individual estimate of the confidence leak, the winning model (model 1.5 without the group interaction term) was fit individually for each participant and the estimate for *confidence_lag1_* was extracted. These estimates were highly correlated with estimated random effects of *confidence_lag1_* from a control model, indicating that the estimates were similar across the two estimation procedures. However, we opted for individually-estimated method to allow each participant’s beta to reflect their own observed data without being pulled towards the group average due to the partial pooling inherent in mixed effects model estimates. Therefore, the confidence leak estimates from model 1.5 fit individually for each participant were further used in regression analyses to assess the relation of confidence leak to the m-ratio (m-ratio ∼ group + confidence leak), and to brain activation estimates (see *Methods: Brain-Behavior Relations* section). For these individual differences analyses, an interaction between age group and the other predictors in the regressions was tested, however these models did not explain additional variance. Although we did not include a random slope in the trial-level model (as it did not explain additional variance), as control check, individual difference analyses (brain-behavior relationships, and the m-ratio/confidence leak association) were additionally tested using the random-slope estimates instead of individually-estimated ones, and all results remained equivalent to those from the individual estimates.

### Longitudinal Behavioral Analyses – Sample II

#### Longitudinal Data

As each measurement occasion of the BASE-II included the face-profession task, it was possible to investigate longitudinal within-person changes in metamemory over time. Participants were tested anywhere between 1-4 times across 11 years (see Supplementary Methods 6 for overview). All models were modelled with time (continuous, in years) since first exposure instead of session. That is, each individual’s first session was set to 0, and the following session(s) characterized in terms of time in years since the first session, allowing us to model change as a function of time. Baseline age was additionally included as a regressor (i.e. an individual’s age at their first timepoint, z-scored within group). Given the varying retest intervals and age ranges, retest effects could also be modelled.

The longitudinal modelling involved a three-stage process: first, the nature of retest effects was established; next, the random effect structure (intercept only or intercept-slope) was tested; finally, interactions between fixed effects were assessed. At each stage, model comparisons (likelihood ratio tests if nested, or comparisons of AIC if not nested) were used to select the winning model. Model building always began from the simplest model and then increased in complexity – if an additional predictor/random-effect/interaction did not improve fit, the simpler model was retained.

### Modelling Retest Effects

Within any longitudinal design, it is essential to consider the influence of retest effects, i.e. the possibility that previous exposure to a cognitive test or the testing situation may cause an increase in performance at subsequent testing occasions. Typically, practice effects are considered in regards to both repeated exposure to the cognitive task at hand (experimental familiarity, clarified understanding of instructions), and repeated exposure to the stimuli. We thus sought to dissociate the effects of retest from true longitudinal trajectories. This was done by quantifying exposure to the task for each subject (independent of testing session). That is, one individual may have had their first measurement during session 1 and the second measurement during session 3. They were thus considered as having two exposures, and their first exposure counted as 0 and second exposure counted as 1 (see Supplementary Methods 6 for an overview of subjects for each session/exposure). Exposure effects were modelled based on Lövdén et al.^18^

Given that the nature of practice effects upon metacognition is little known, each metric of interest was first tested to examine potential (differential) retest effects. Multiple forms of exposure were tested and compared to a model with no retest effects included to serve as a base model for model comparisons for mean confidence, d’, meta-d’ m-ratio, and the confidence leak. First, we modelled a constant effect of exposure, represented by a regressor of *[0 1 1 1],* to assess an initial increase in performance due to repeated exposure which plateaus thereafter (model 2.2). Next, we modelled a linear growing beneficial effect of exposure (*exposure_growing_*) with the regressor *[0 1 2 3]* representing an additive effect of each encountered exposure (model 2.3). However, it is also possible that exposure effects diminish in strength over time. We thus also tested this third type of exposure (*exposure_diminishing_*) as a regressor of *[0 1 1.5 1.75]* (model 2.4). Models were compared using likelihood ratio tests against baseline, and if multiple were significant, AIC and BIC were used to pick the winning model.

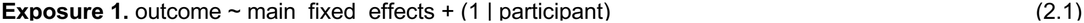

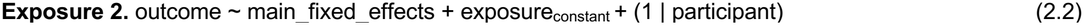

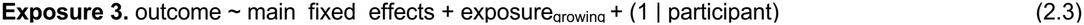

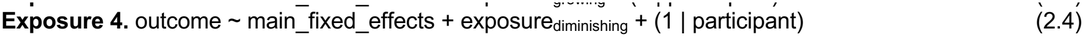

### Longitudinal Modelling – Metametrics

Changes in mean confidence, d’, meta-d’ and m-ratio were measured by including the repeated measures data into mixed effects models. Random intercepts were modelled per subject. While random slopes were tested to assess individual differences in rates of change over time (models 3.2 and 3.3), likelihood-ratio test between the random-intercept-only (model 3.1) and the random-intercept-slopes models (models 3.2 and 3.3) indicated that subject-specific random slopes for change over time never improved model fit and captured very little estimated variability (see Supplementary Results 13). While we additionally tested the inclusion of random slopes per time to model individual differences in slopes, likelihood-ratio tests between the random intercept-slope model versus the random intercept only model were uniformly non-significant across all metrics and estimated slope variances were extremely small (SD = 0.000–0.008 per year), indicating no individual differences in rates of change over time. Accordingly, the final model included only random intercepts.

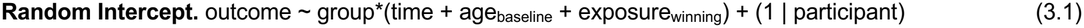

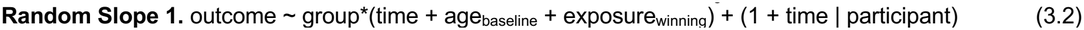

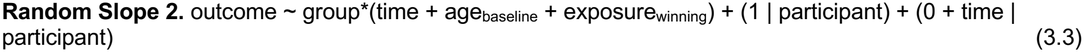

All models were thus random-intercept-only. Time (in years) (*time*) and baseline age (*baseline_age*, z-scored within group) were included as fixed effects. Additionally, a regressor to model retest effects was included (*exposure_winning_*). The specific nature of the retest regressor included here was determined based on model comparisons to determine which shape of retest best fit the data – see *Methods: Modelling retest effects* section for more details. At each stage, model comparisons were run between the listed models, and the winning model results are those reported upon in the results and in Fig. 5 (see Supplementary Results 13 for model comparison results). Thus, the following types of models were compared for each outcome of interest. In all cases, model 4.2 was the winning model.

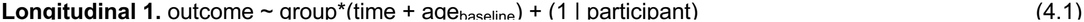

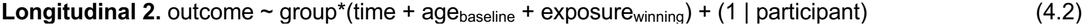

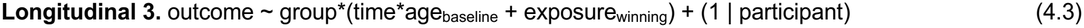

### Longitudinal Modelling – Confidence Leak

To assess the impact of aging upon the confidence leak effect, we created a longitudinal version of the winning cross-sectional confidence leak model (Model 1.5). We extended this model longitudinally by including an interaction term for *time* (in years since first measurement occasion) to model longitudinal changes, an interaction terms for *baseline age* to see whether effects were more pronounced for those who were older at the start of the study, and the winning exposure regressor (growing; selected as outlined in *Methods: Modelling Retest Effects*). A version of the model with a random slope for time in addition to the random slope for confidence_lag1_ was tested (model 5.2), however this model failed to converge. Thus, the random-intercept-only model (model 5.1) was used as the longitudinal confidence leak model.

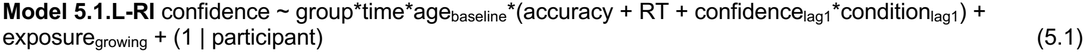

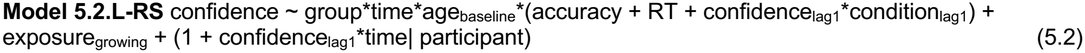

## FMRI Analyses – Sample I

### FMRI Data Acquisition

FMRI data from Sample I were collected at the Max Planck Institute for Human Development in Berlin, on a Siemens 3T Trio Magnetom MRI scanner. The functional images were collected using an echo-planar imaging sequence (TR=2000ms, TE=30ms, flip angle=80°, field of view [FOV]=216mm, voxel size=3x3x3mm^3^, 36 slices). Each of the five functional runs comprised of 490 volumes, of which the first 4 were discarded to achieve a steady state of tissue magnetization. In addition, a high-resolution T1-weighted MPRAGE sequence structural image (TR=2500ms, TE=4.77ms, FOV=256mm, voxel size=1x1x1mm^3^) was collected to register the functional images.

## FMRI Data Preprocessing

The fMRI data were preprocessed in Matlab 2019b (The MathWorks, MA, USA) using a standard preprocessing pipeline in SPM12 (Wellcome Department for Imaging Neuroscience, London, United Kingdom, www.fil.ion.ucl.ac.uk/spm). The first four volumes of each run were discarded for T1 stabilization. The preprocessing pipeline involved slice time correction, realignment and unwarping, registration, segmentation, normalization and smoothing with an 8mm full-width half-maximum Gaussian kernel. Forward deformation fields were used to register images to MNI space. Framewise displacement per volume was calculated to be used along with the six motion correction parameters generated by SPM (translation and rotation around the x-, y- and z-axes) as regressors of no interest in the main analyses.

## Univariate fMRI Analysis

All the general linear models (GLMs) for the univariate analyses were modelled as stick functions and focused on the confidence period. To ascertain brain areas involved in the making of a confidence judgement, a GLM contrasting confidence-related activity against confidence control-related activity was estimated (GLM1). A second GLM was estimated to assess whether any areas were differentially activated when giving a high confidence response or a low confidence response (GLM2). For this, confidence ratings from the 1-4 scale were coded such that responses of 1 and 2 were considered low confidence responses, and responses of 3 and 4 were considered high confidence responses.

Motion correction parameters generated by SPM12 during the preprocessing and FD per volume were included in addition to the memory-related trials) and the memory-control-related trials as regressors of no interest. Regressors were convolved with a canonical hemodynamic response function, and low-frequency drifts were excluded with a 1/128 Hz high-pass filter.

First level analyses were carried out at the participant level as two-sample t-tests contrasting the conditions specified for each GLM (for example, in GLM1 confidence versus control was assessed). These contrast images were then further used in one- or two-sample t-tests at the second level to assess group level significance.

To characterize areas showing activity in both younger and older adults, we performed one-sample t-tests within each group separately for each GLM. Results were thresholded at *p*<.05, family-wise error (FWE) corrected for multiple comparisons, with at least 20 voxels per cluster. The thresholded statistical parametric maps for the two groups were then overlaid and the overlapping areas common to both groups were selected and saved using SPM12. These resulting overlap masks (characterizing the areas common to both younger and older adults in the given condition) were then further thresholded to exclude clusters under 20 voxels.

To test for areas differing between older and younger adults, at the second level two-sample t-tests comparing older and younger adults were carried out on the first-level condition contrasts from each GLM. Each second level age differences contrast was thresholded at *p*<.05, FWE-corrected for multiple comparisons, with a cluster threshold of at least 20 voxels per cluster.

Finally, beta estimates were extracted from those areas showing age differences as well as those common to both groups. These were visualized to assess the direction of effects and were also used to assess the relation with m-ratios and confidence leak estimates.

## Brain-Behavior Relations

To better understand how areas showing age differences in neural activation were related to the m-ratio and the confidence leak, estimates from the relevant contrasts (right IFG, bilateral insula, right thalamus, bilateral putamen) were extracted and included in a hierarchical linear regression analysis. Given the similarity in activation patterns and high correlation between areas showing age differences in low versus high confidence (bilateral insula, IFG, thalamus) in younger and older adults respectively (see Supplementary Results 12), the beta estimates from these areas were averaged within-subject (referred to below as *INS-IFG-THAL*). For the same reason, activation across the bilateral putamen clusters was averaged for each subject (referred to as *PUT*) (see Supplementary Results 12).

These averaged activation values per subject were then included in a linear regression to assess their relation to the confidence leak and metacognitive efficiency. Models were tested in a hierarchical manner, first including all predictors in addition to the age group variable (models 6.1 and 6.3) and then by modelling an interaction between age group and the activation estimates (models 6.2 and 6.4) to see if the nature of the brain-behavior relationship differed between the two groups. The models with the group interaction terms did not explain additional variance.

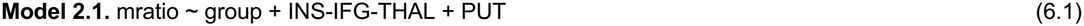

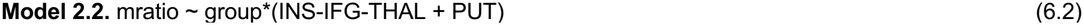

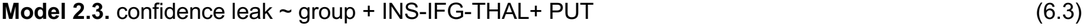

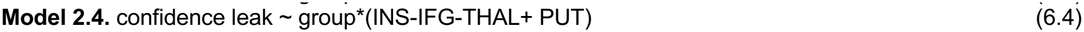

## Data Availability

Part of this work used data from the MERLIN study. Due to restrictions posed by informed consent regarding public release of the data, these data are available upon reasonable request from the MERLIN study corresponding authors (YLS, YF, MCS, MWB). Group-level fMRI contrast maps can be found at https://github.com/zoya-mooraj/confidence_leak upon publication.

Part of this work used data from the BASE-II study. These data cannot be made publicly available as they contain information that could compromise research participants’ privacy and due to restrictions imposed by informed consent. However, they are available from the BASE-II steering committee following established data access procedures and approval of a research proposal (https://www.base2.mpg.de/en/project-information/data-documentation). For inquiries, please contact S. Kassung, BASE-II project coordinator.

## Code Availability

All statistical code supporting findings from this study will be publicly available at https://github.com/zoya-mooraj/confidence_leak upon publication.

## Acknowledgements

During the work on her dissertation, Z.M. was a pre-doctoral fellow of the International Max Planck Research School on Computational Methods in Psychiatry and Ageing Research (IMPRS COMP2PSYCH, https://www.mps-ucl-centre.mpg.de/comp2psych; participating institutions: Max Planck Institute for Human Development, University College London).

Part of the data used in this paper come from the MERLIN study, which was conducted at the Center for Lifespan Psychology at the Max Planck Institute for Human Development in Berlin, Germany. It was partially financed by the Max Planck Society. This paper uses data from the Berlin Aging Study II (BASE-II; data application ID: 26-304) which was supported by the German Federal Ministry of Education and Research (Bundesministerium für Bildung und Forschung) under grant nos. 16SV5536 K, 16SV5537, 16SV5538, 16SV5837, 01UW070, 01UW0808, 01GL1716A, and 01GL1716B. Additional contributions (for example, financial, equipment, logistics, personnel) were provided by each of the other participating sites—that is, the Max Planck Institute for Human Development, Max Planck Institute for Molecular Genetics, Charité-Universitätsmedizin, German Institute for Economic Research and Humboldt-Universität zu Berlin, all located in Berlin, Germany; and the Universities of Lübeck and Tübingen, Germany. For further information about the BASE-II project, see https://www.base2.mpg.de/en.

We thank Dr. Martin Dahl for helpful discussions during the preparation of this manuscript.

## Author Contributions Conceptualization: Z.M., Y.F

**Data curation:** M.S., S.D., J.D., I.D., D.G., M.W-B., U.L., Y.L.S., Y.F.

## Formal analysis: Z.M

**Funding acquisition:** S.D., J.D., I.D., D.G., M.W-B, U.L., Y.L.S.

**Supervision:** U.L., Y.F.

**Writing – original draft:** Z.M., Y.F.

**Writing – review & editing:** Z.M., F.P., M.S., S.D., J.D., I.D., D.G., M.W-B., U.L., Y.L.S., Y.F.

**Visualization:** Z.M.

## Corresponding authors

Correspondence to Zoya Mooraj or Yana Fandakova.

## Ethics Declarations Competing Interests

The authors declare no competing interests.

