## Supplementary Information for "Confidence Leaks in Aging"

Correspondence: mooraj@mpib-berlin.mpg.de; fandakova@uni-trier.de


#### Table of Contents



- *Supplementary Results* ... *2*
  - Supplementary Results 1. Age Comparison Results. ... 2
  - Supplementary Results 2. Lower Mean Accuracy and Metacognitive Bias in Older Adults. 3
  - Supplementary Results 3. Hierarchical Mixed Effects Model Construction – Model Comparison Results ... 4
  - Supplementary Results 4. Hierarchical Mixed Effects Model – Winning Model ... 5
  - Supplementary Results 5. The effect of type of Type II responses ... 12
  - Supplementary Results 6. No Relation Between Confidence Leak and Stimulus Properties (Trial Condition and Pair Quality) ... 15
  - Supplementary Results 7. No Relation between Confidence Leak and Metacognitive Bias ... 16
  - Supplementary Results 8. Trial-Level Mixed Effects Models with Random Slopes ... 17
  - Supplementary Results 9. Confidence Leak (Individual Estimates) and Metacognitive Efficiency Relation ... 18
  - Supplementary Results 10. Individual Confidence Leak Estimates and as MEM-Estimated Random Effects ... 19
  - Supplementary Results 11. Univariate fMRI Activation Results (MERLIN) ... 20
  - Supplementary Results 12. Brain-Behavior Relationships (MERLIN) ... 21
  - Supplementary Results 13. Longitudinal Metametrics ... 23
  - Supplementary Results 14. Longitudinal Metametrics Model Results ... 25
  - Supplementary Results 15. Longitudinal Trial-Level Mixed Effects Models ... 28
- *Supplementary Methods* ... *33*
  - Supplementary Methods 1. Task Paradigms ... 33
  - Supplementary Methods 2. Distribution of Confidence Responses ... 34
  - Supplementary Methods 3. Type I and Type II Confusion Matrices ... 35
  - Supplementary Methods 4. M-ratio H-Metad Convergence Plots ... 36
  - Supplementary Methods 5. Correlation plots of d’, meta-d’ and m-ratio with and without rearranged trials for samples I & II ... 37
  - Supplementary Methods 6. BASE-II Longitudinal Data Overview ... 38
- *Supplementary References* ... *39*

### Supplementary Results

#### Supplementary Results 1. Age Comparison Results.

##### Supplementary Table 1

*Descriptive Statistics and Age Difference Tests for Behavioral Data*

| **Sample 1: MERLIN** | | | | | | | |
|---|---|---|---|---|---|---|---|
| | Older (N=36) | | Younger (N=28) | | Age Difference | | |
| Metric | M | SD | M | SD | t-test | df | d |
| Mean accuracy | 0.82 | 0.11 | 0.89 | 0.04 | -3.64*** | 47.51 | -0.84 |
| Mean confidence | 3.14 | 0.42 | 3.29 | 0.32 | -1.54 | 62 | -0.39 |
| d’ | 1.99 | 0.91 | 2.5 | 0.44 | -2.9** | 53.01 | -0.68 |
| Meta-d’ | 1.86 | 0.96 | 2.61 | 0.53 | -3.95*** | 56.44 | -0.93 |
| M-ratio | 0.93 | 0.18 | 1.06 | 0.19 | -2.74** | 62 | -0.69 |
| RT Memory | 2.78 | 0.31 | 2.41 | 0.26 | 5.1*** | 62 | 1.29 |
| RT Confidence | 1.43 | 0.29 | 1.12 | 0.22 | 4.89*** | 61.94 | 1.19 |
| **Sample 2: BASE II** | | | | | | | |
| | Older (N=1447) | | Younger (N=397) | | Age Difference | | |
| Metric | M | SD | M | SD | t-test | df | d |
| Mean accuracy | 0.7 | 0.08 | 0.8 | 0.08 | -22.06*** | 640.17 | -1.24 |
| Mean confidence | 2.25 | 0.41 | 2.4 | 0.29 | -7.86*** | 877.96 | -0.37 |
| d’ | 1.16 | 0.5 | 1.8 | 0.59 | -19.62*** | 558.84 | -1.23 |
| Meta-d’ | 0.89 | 0.4 | 1.67 | 0.53 | -27.03*** | 527.44 | -1.79 |
| M-ratio | 0.77 | 0.14 | 0.94 | 0.13 | -21.69*** | 691.35 | -1.15 |
| RT Memory | 3.5 | 1.02 | 2.83 | 0.60 | 17.58*** | 1102.11 | 0.75 |
| RT Confidence | 1.24 | 0.46 | 0.65 | 0.22 | 36.22*** | 1362.59 | 1.42 |

*Note.* Means (M) and standard deviations (SD) across participants within each group (younger and older) for both samples. Mean accuracy (0-1), mean confidence (MERLIN: 1-4; BASE-II: 1-3). Response times in s. M-ratio, meta-d’ and d’ in signal detection theory units. $^{*}p<.05$. $^{**}p<.01$. $^{***}p<.001$. Age difference comparisons carried out Student’s t-tests except in cases of unequal variances, where Welch’s t-tests were used. Df: degrees of freedom; d = Cohen’s d effect size.

### Supplementary Results 2. Lower Mean Accuracy and Metacognitive Bias in Older Adults.

As expected, older adults had lower mean memory accuracy compared to younger adults in both samples (**MERLIN:** $t(47.51)=-3.64$, $p<.001$, $d=-0.84$; **BASE-II:** $t(640.17)=-22.06$, $p<.001$, $d=-1.24$. Next, as a measure of type II bias (i.e. the tendency to give high confidence ratings, all else equal),[1] mean confidence (across all trials) between the two groups was compared. Contrary to the expectation that older adults would exhibit higher type II bias, indicating a general overconfidence, there was no evidence of differences in type II bias in the first sample (**MERLIN:** $t(62)=-1.54$, $p=.128$, $d=-0.39$), which might be attributed to the repeated practice sessions preceding the associative recognition task (see *Methods*). Instead, in the second sample with more power, older adults exhibited lower type II bias compared to younger adults (**BASE-II:** $t(877.96)=-7.86$, $p<.001$, $d=-0.37$), indicating that on average older adults exhibited lower mean confidence in the task.

### Supplementary Results 3. Hierarchical Mixed Effects Model Construction – Model Comparison Results

**Model 1.1.** confidence ~ group*(accuracy + RT) + (1 | participant) (1.1)
**Model 1.2.** confidence ~ group*(accuracy + RT + $\text{confidence}_{lag1}$) + (1 | participant) (1.2)
**Model 1.3.** confidence ~ group*(accuracy + RT + $\text{confidence}_{lag1}$ + $\text{confidence}_{lag2}$) + (1 | participant) (1.3)
**Model 1.4.** confidence ~ group*(accuracy + RT + $\text{confidence}_{lag1}$ + $\text{accuracy}_{lag1}$) + (1 | participant) (1.4)
**Model 1.5.** confidence ~ group*(accuracy + RT + $\text{confidence}_{lag1}$*$\text{condition\_quality}_{lag1}$) + (1 | participant) (1.5)

#### Supplementary Table 2

*Model Comparison Results – Likelihood Ratio Tests*

| Comparison | Predictor added | $\chi^2$ | $\Delta$df | p | Decision |
|---|---|---:|---:|---:|---|
| **MERLIN** | | | | | |
| M1.1 vs. M1.2 | $\text{confidence}_{lag1}$ × group | 13.167 | 2 | 0.001 | Improved fit |
| M1.2 vs. M1.3 | $\text{confidence}_{lag2}$ × group | 0.075 | 2 | 0.963 | No improvement |
| M1.2 vs. M1.4 | $\text{accuracy}_{lag1}$ × group | 3.289 | 2 | 0.193 | No improvement |
| M1.2 vs. M1.5 | $\text{condition\_quality}_{lag1}$ and interactions | 81.122 | 16 | 0.000 | Improved fit |
| **BASE-II** | | | | | |
| M1.1 vs. M1.2 | RP_conf_1 × group | 118.946 | 2 | 0.000 | Improved fit |
| M1.2 vs. M1.3 | RP_conf_2 × group | 27.642 | 2 | 0.000 | Improved fit |
| M1.2 vs. M1.4 | accuracy_1 × group | 0.199 | 2 | 0.905 | No improvement |
| M1.2 vs. M1.5 | condition_1 and its interactions | 41.110 | 8 | 0.000 | Improved fit |

#### Supplementary Table 3

*Trial-Level Hierarchical Mixed Effects Regression - Model Performance Metrics*

| Name | $R2_{conditional}$ | $R2_{marginal}$ | ICC | RMSE | Sigma | $AIC_{wt}$ | $AICc_{wt}$ | $BIC_{wt}$ | Performance Score |
|---|---|---|---|---|---|---|---|---|---|
| **MERLIN** | | | | | | | | | |
| Model 1.5 | 0.369 | 0.243 | 0.165 | 0.758 | 0.759 | 1 | 1 | 0.00 | 0.722 |
| Model 1.1 | 0.369 | 0.242 | 0.167 | 0.759 | 0.760 | 0 | 0 | 0.97 | 0.375 |
| Model 1.3 | 0.369 | 0.243 | 0.166 | 0.759 | 0.760 | 0 | 0 | 0.00 | 0.238 |
| Model 1.2 | 0.368 | 0.243 | 0.165 | 0.759 | 0.760 | 0 | 0 | 0.03 | 0.208 |
| Model 1.4 | 0.368 | 0.243 | 0.165 | 0.759 | 0.760 | 0 | 0 | 0.00 | 0.140 |
| **BASE-II** | | | | | | | | | |
| Model 1.5 | 0.384 | 0.157 | 0.269 | 0.571 | 0.577 | 0.676 | 0.675 | 0.000 | 0.675 |
| Model 1.1 | 0.392 | 0.152 | 0.283 | 0.571 | 0.577 | 0.000 | 0.000 | 0.000 | 0.384 |
| Model 1.3 | 0.380 | 0.160 | 0.262 | 0.572 | 0.577 | 0.324 | 0.325 | 0.916 | 0.370 |
| Model 1.2 | 0.384 | 0.157 | 0.269 | 0.571 | 0.577 | 0.000 | 0.000 | 0.084 | 0.282 |
| Model 1.4 | 0.384 | 0.157 | 0.269 | 0.571 | 0.577 | 0.000 | 0.000 | 0.000 | 0.270 |

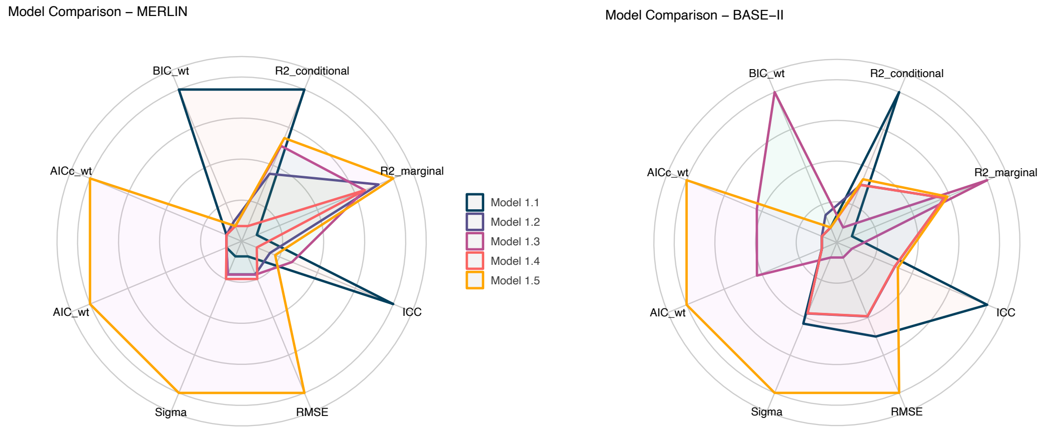


Supplementary Figure 1. Model comparison metric results for MERLIN and BASE-II.

### Supplementary Results 4. Hierarchical Mixed Effects Model – Winning Model

#### Supplementary Table 4.

*Trial-Level Hierarchical Mixed Effects Regression Results (Winning Model – Model 1.5)*

| ***MERLIN*** | | |
|---|---|---|
| *Predictors* | *Estimates* | *CI* |
| Intercept | **4.08***** | 3.90 – 4.27 |
| group[older] | **-0.43***** | -0.67 – -0.18 |
| accuracy | **0.95***** | 0.90 – 1.00 |
| RT | **-0.67***** | -0.70 – -0.64 |
| group[older]*accuracy | **-0.37***** | -0.43 – -0.31 |
| group[older]*RT | **0.28***** | 0.24 – 0.31 |
| $confidence_{lag1}$ | 0.00 | -0.03 – 0.03 |
| group[older]*$confidence_{lag1}$ | **0.05*** | 0.01 – 0.09 |
| old_high | -0.2 | -0.44 – 0.05 |
| old_low | 0.1 | -0.05 – 0.24 |
| rearranged_high | -0.14 | -0.40 – 0.13 |
| rearranged_low | 0.09 | -0.05 – 0.23 |
| $confidence_{lag1}$*old_high | 0.03 | -0.03 – 0.10 |
| $confidence_{lag1}$*old_low | -0.04 | -0.08 – 0.01 |
| $confidence_{lag1}$*rearranged_high | 0.02 | -0.05 – 0.09 |
| $confidence_{lag1}$*rearranged_low | -0.01 | -0.06 – 0.03 |
| group[older]*old_high | 0.2 | -0.13 – 0.53 |
| group[older]*old_low | 0.04 | -0.15 – 0.23 |
| group[older]*rearranged_high | 0.03 | -0.30 – 0.36 |
| group[older]*rearranged_low | -0.02 | -0.21 – 0.17 |
| group[older]*$confidence_{lag1}$*old_high | -0.06 | -0.15 – 0.03 |
| group[older]*$confidence_{lag1}$*old_low | 0 | -0.06 – 0.06 |
| group[older]*$confidence_{lag1}$*rearranged_high | -0.02 | -0.11 – 0.07 |
| group[older]*$confidence_{lag1}$*rearranged_low | 0.01 | -0.05 – 0.07 |
| **Random Effects** | | |
| $\sigma^2$ | 0.58 | |
| $\tau_{00}$ | $0.11_{ID}$ | |
| ICC | 0.17 | |
| N | $64_{ID}$ | |
| Marginal $R^2$ / Conditional $R^2$ | 0.243 / 0.368 | |

| ***BASE-II*** | | |
|---|---|---|
| *Predictors* | *Estimates* | *CI* |
| Intercept | **2.74***** | 2.65 – 2.83 |
| group[older] | **-0.13**** | -0.23 – -0.04 |
| accuracy | **0.42***** | 0.40 – 0.44 |
| RT | **-0.22***** | -0.23 – -0.21 |
| group[older]*accuracy | **-0.25***** | -0.28 – -0.23 |
| group[older]*RT | **0.07***** | 0.06 – 0.08 |
| $confidence_{lag1}$ | -0.02 | -0.05 – 0.01 |
| group[older]*$confidence_{lag1}$ | **0.05**** | 0.02 – 0.08 |
| newarranged | -0.06 | -0.14 – 0.03 |
| old | -0.09 | -0.18 – 0.01 |
| $confidence_{lag1}$*newarranged | 0.02 | -0.01 – 0.06 |
| $confidence_{lag1}$*old | 0.03 | -0.00 – 0.06 |
| OA:newarranged | 0.01 | -0.09 – 0.10 |
| OA:old | 0.03 | -0.06 – 0.13 |
| OA:$confidence_{lag1}$*newarranged | -0.01 | -0.05 – 0.03 |
| OA:$confidence_{lag1}$*old | -0.02 | -0.05 – 0.02 |
| **Random Effects** | | |
| $\sigma^2$ | 0.33 | |
| $\tau_{00}$ | $0.12_{ID}$ | |
| ICC | 0.27 | |
| N | $1844_{ID}$ | |
| Marginal $R^2$ / Conditional $R^2$ | 0.154 / 0.384 | |

*Note.* Hierarchical linear mixed effects regressions of trial-by-trial confidence predicted by past and present accuracy, past confidence, and reaction time for both younger and older adults. Lag into the past indicated by number suffix (e.g., $confidence_{lag1}$ indicates confidence on the previous trial). $^{*}p<.05$. $^{**}p<.01$. $^{***}p< 001$.

**Supplementary Table 5**
*Hierarchical Mixed Effects Regression Results (Group Interaction Models) - MERLIN*

| | ***Model 1.1*** | | ***Model 1.2*** | | ***Model 1.3*** | | ***Model 1.4*** | | ***Model 1.5*** | |
|---|---|---|---|---|---|---|---|---|---|---|
| *Predictors* | *Estimates* | *CI* | *Estimates* | *CI* | *Estimates* | *CI* | *Estimates* | *CI* | *Estimates* | *CI* |
| Intercept | **4.09** *** | 3.94 – 4.24 | **4.16** *** | 4.00 – 4.32 | **4.16** *** | 3.99 – 4.33 | **4.16** *** | 3.99 – 4.32 | **4.08** *** | 3.90 – 4.27 |
| group[older] | **-0.27** ** | -0.48 – -0.07 | **-0.41** *** | -0.62 – -0.19 | **-0.41** *** | -0.64 – -0.18 | **-0.39** *** | -0.61 – -0.17 | **-0.43** *** | -0.67 – -0.18 |
| accuracy | **0.96** *** | 0.91 – 1.01 | **0.96** *** | 0.91 – 1.01 | **0.96** *** | 0.91 – 1.01 | **0.96** *** | 0.91 – 1.01 | **0.95** *** | 0.90 – 1.00 |
| RT | **-0.68** *** | -0.70 – -0.65 | **-0.68** *** | -0.70 – -0.65 | **-0.68** *** | -0.70 – -0.65 | **-0.68** *** | -0.70 – -0.65 | **-0.67** *** | -0.70 – -0.64 |
| group[older]*accuracy | **-0.37** *** | -0.43 – -0.31 | **-0.37** *** | -0.43 – -0.31 | **-0.37** *** | -0.43 – -0.31 | **-0.37** *** | -0.43 – -0.31 | **-0.37** *** | -0.43 – -0.31 |
| group[older]*RT | **0.28** *** | 0.24 – 0.32 | **0.28** *** | 0.24 – 0.31 | **0.28** *** | 0.24 – 0.31 | **0.28** *** | 0.24 – 0.31 | **0.28** *** | 0.24 – 0.31 |
| $\text{confidence}_1$ | | | **-0.02** ** | -0.04 – -0.01 | **-0.02** ** | -0.04 – -0.01 | **-0.02** * | -0.04 – -0.00 | 0.00 | -0.03 – 0.03 |
| group[older]*$\text{confidence}_1$ | | | **0.04** *** | 0.02 – 0.06 | **0.04** *** | 0.02 – 0.06 | **0.05** *** | 0.02 – 0.07 | **0.05** * | 0.01 – 0.09 |
| $\text{confidence}_2$ | | | | | **-0.00** | -0.02 – 0.01 | | | | |
| group[older]*$\text{confidence}_2$ | | | | | 0.00 | -0.02 – 0.02 | | | | |
| $\text{accuracy}_1$ | | | | | | | 0.00 | -0.05 – 0.05 | | |
| group[older]*$\text{accuracy}_1$ | | | | | | | -0.04 | -0.10 – 0.03 | | |
| **Random Effects** | | | | | | | | | | |
| $\sigma^2$ | 0.58 | | 0.58 | | 0.58 | | 0.58 | | 0.58 | |
| $\tau_{00}$ | $0.12_{\text{ID}}$ | | $0.11_{\text{ID}}$ | | $0.11_{\text{ID}}$ | | $0.11_{\text{ID}}$ | | $0.11_{\text{ID}}$ | |
| ICC | 0.17 | | 0.17 | | 0.17 | | 0.17 | | 0.17 | |
| N | $64_{\text{ID}}$ | | $64_{\text{ID}}$ | | $64_{\text{ID}}$ | | $64_{\text{ID}}$ | | $64_{\text{ID}}$ | |
| Marginal $R^2$ / Conditional $R^2$ | 0.242 / 0.369 | | 0.243 / 0.368 | | 0.243 / 0.369 | | 0.243 / 0.368 | | 0.243 / 0.369 | |
| AIC | 54390.077 | | 54396.583 | | 54416.284 | | 54408.793 | | 54439.628 | |

*Note.* Hierarchical linear mixed effects regressions of trial-by-trial confidence predicted by past and present accuracy, past confidence, and reaction time for both younger and older adults. Lag into the past indicated by number suffix (e.g., $\text{confidence}_1$ indicates confidence on the previous trial). Control predictors from Model 5 not depicted. $^{*}p < .05$. $^{**}p < .01$. $^{***}p < .001$. Winning model (on the basis of likelihood ratio test) is highlighted in green.

**Supplementary Table 6**
*Hierarchical Mixed Effects Regression Results (Group Interaction Models) – BASE-II*

| | ***Model 1.1*** | | ***Model 1.2*** | | ***Model 1.3*** | | ***Model 1.4*** | | ***Model 1.5*** | |
|---|---|---|---|---|---|---|---|---|---|---|
| *Predictors* | *Estimates* | *CI* | *Estimates* | *CI* | *Estimates* | *CI* | *Estimates* | *CI* | *Estimates* | *CI* |
| Intercept | **2.68** $^{***}$ | 2.63 – 2.72 | **2.67** $^{***}$ | 2.62 – 2.72 | **2.67** $^{***}$ | 2.62 – 2.73 | **2.67** $^{***}$ | 2.61 – 2.72 | **2.74** $^{***}$ | 2.65 – 2.83 |
| group[older] | -0.03 | -0.08 – 0.02 | **-0.11** $^{***}$ | -0.17 – -0.05 | **-0.16** $^{***}$ | -0.23 – -0.09 | **-0.11** $^{***}$ | -0.17 – -0.05 | **-0.13** $^{**}$ | -0.23 – -0.04 |
| accuracy | **0.42** $^{***}$ | 0.40 – 0.44 | **0.42** $^{***}$ | 0.40 – 0.44 | **0.42** $^{***}$ | 0.40 – 0.44 | **0.42** $^{***}$ | 0.40 – 0.44 | **0.42** $^{***}$ | 0.40 – 0.44 |
| RT | **-0.22** $^{***}$ | -0.23 – -0.21 | **-0.22** $^{***}$ | -0.23 – -0.21 | **-0.22** $^{***}$ | -0.23 – -0.21 | **-0.22** $^{***}$ | -0.23 – -0.21 | **-0.22** $^{***}$ | -0.23 – -0.21 |
| group[older]*accuracy | **-0.25** $^{***}$ | -0.28 – -0.23 | **-0.25** $^{***}$ | -0.28 – -0.23 | **-0.25** $^{***}$ | -0.27 – -0.23 | **-0.25** $^{***}$ | -0.28 – -0.23 | **-0.25** $^{***}$ | -0.28 – -0.23 |
| group[older]*RT | **0.07** $^{***}$ | 0.06 – 0.08 | **0.07** $^{***}$ | 0.06 – 0.08 | **0.07** $^{***}$ | 0.06 – 0.08 | **0.07** $^{***}$ | 0.06 – 0.08 | **0.07** $^{***}$ | 0.06 – 0.08 |
| $\text{confidence}_1$ | | | 0.00 | -0.01 – 0.02 | 0.00 | -0.01 – 0.02 | 0.00 | -0.01 – 0.02 | -0.02 | -0.05 – 0.01 |
| group[older]*$\text{confidence}_1$ | | | **0.04** $^{***}$ | 0.02 – 0.05 | **0.04** $^{***}$ | 0.02 – 0.05 | **0.04** $^{***}$ | 0.02 – 0.05 | **0.05** $^{**}$ | 0.02 – 0.08 |
| $\text{confidence}_2$ | | | | | -0.00 | -0.01 – 0.01 | | | | |
| group[older]*$\text{confidence}_2$ | | | | | **0.02** $^{**}$ | 0.01 – 0.03 | | | | |
| $\text{accuracy}_1$ | | | | | | | 0.00 | -0.02 – 0.02 | | |
| group[older]*$\text{accuracy}_1$ | | | | | | | -0.00 | -0.03 – 0.02 | | |
| **Random Effects** | | | | | | | | | | |
| $\sigma^2$ | 0.33 | | 0.33 | | 0.33 | | 0.33 | | 0.33 | |
| $\tau_{00}$ | $0.13_{\text{ID}}$ | | $0.12_{\text{ID}}$ | | $0.12_{\text{ID}}$ | | $0.12_{\text{ID}}$ | | $0.12_{\text{ID}}$ | |
| ICC | 0.29 | | 0.27 | | 0.26 | | 0.27 | | 0.27 | |
| N | $1844_{\text{ID}}$ | | $1844_{\text{ID}}$ | | $1844_{\text{ID}}$ | | $1844_{\text{ID}}$ | | $1844_{\text{ID}}$ | |
| Marginal $R^2$ / Conditional $R^2$ | 0.149 / 0.393 | | 0.154 / 0.384 | | 0.157 / 0.380 | | 0.154 / 0.384 | | 0.154 / 0.384 | |
| AIC | 170196.745 | | 170088.006 | | 170081.939 | | 170107.982 | | 170122.364 | |

*Note.* Hierarchical linear mixed effects regressions of trial-by-trial confidence predicted by past and present accuracy, past confidence, and reaction time for both younger and older adults. Lag into the past indicated by number suffix (e.g., $\text{confidence}_1$ indicates confidence on the previous trial). Control predictors from Model 5 not depicted. $^{*}p < .05$. $^{**}p < .01$. $^{***}p < .001$. Winning model (on the basis of likelihood ratio test) is highlighted in green.

**Supplementary Table 7**

*Hierarchical Mixed Effects Regression Results – Younger Adults - MERLIN*

| | *Model 1.1* | | *Model 1.2* | | *Model 1.3* | | *Model 1.4* | | *Model 1.5* | |
|---|---|---|---|---|---|---|---|---|---|---|
| *Predictors* | *Estimates* | *CI* | *Estimates* | *CI* | *Estimates* | *CI* | *Estimates* | *CI* | *Estimates* | *CI* |
| Intercept | 4.09 $^{***}$ | 3.95 – 4.23 | 4.16 $^{***}$ | 4.01 – 4.31 | 4.16 $^{***}$ | 4.00 – 4.32 | 4.16 $^{***}$ | 4.00 – 4.31 | 4.08 $^{***}$ | 3.91 – 4.26 |
| accuracy | 0.96 $^{***}$ | 0.91 – 1.01 | 0.96 $^{***}$ | 0.91 – 1.00 | 0.96 $^{***}$ | 0.91 – 1.00 | 0.96 $^{***}$ | 0.91 – 1.00 | 0.95 $^{***}$ | 0.91 – 1.00 |
| RT | -0.68 $^{***}$ | -0.70 – -0.65 | -0.68 $^{***}$ | -0.70 – -0.65 | -0.68 $^{***}$ | -0.70 – -0.65 | -0.68 $^{***}$ | -0.70 – -0.65 | -0.67 $^{***}$ | -0.70 – -0.65 |
| $\text{confidence}_1$ | | | -0.02 $^{**}$ | -0.04 – -0.01 | -0.02 $^{**}$ | -0.04 – -0.01 | -0.02 $^{*}$ | -0.04 – -0.00 | 0.00 | -0.03 – 0.03 |
| $\text{confidence}_2$ | | | | | -0.00 | -0.02 – 0.01 | | | | |
| $\text{accuracy}_1$ | | | | | | | 0.00 | -0.05 – 0.05 | | |
| **Random Effects** | | | | | | | | | | |
| $\sigma^2$ | 0.54 | | 0.54 | | 0.54 | | 0.54 | | 0.54 | |
| $\tau_{00}$ | 0.09 $_{\text{ID}}$ | | 0.10 $_{\text{ID}}$ | | 0.10 $_{\text{ID}}$ | | 0.10 $_{\text{ID}}$ | | 0.09 $_{\text{ID}}$ | |
| ICC | 0.15 | | 0.15 | | 0.15 | | 0.15 | | 0.15 | |
| N | 28 $_{\text{ID}}$ | | 28 $_{\text{ID}}$ | | 28 $_{\text{ID}}$ | | 28 $_{\text{ID}}$ | | 28 $_{\text{ID}}$ | |
| Marginal $R^2$ / Conditional $R^2$ | 0.338 / 0.435 | | 0.336 / 0.437 | | 0.336 / 0.437 | | 0.336 / 0.437 | | 0.338 / 0.436 | |
| AIC | 23735.412 | | 23738.040 | | 23747.887 | | 23745.516 | | 23771.565 | |

*Note.* Hierarchical linear mixed effects regressions of trial-by-trial confidence predicted by past and present accuracy, past confidence, and reaction time for younger adults. Lag into the past indicated by number suffix (e.g., $\text{confidence}_1$ indicates confidence on the previous trial). Control predictors from Model 5 not depicted. $^{*}p < .05$. $^{**}p < .01$. $^{***}p < .001$.

**Supplementary Table 8**
*Hierarchical Mixed Effects Regression Results – Older Adults - MERLIN*

| | *Model 1.1* | | *Model 1.2* | | *Model 1.3* | | *Model 1.4* | | *Model 1.5* | |
|---|---|---|---|---|---|---|---|---|---|---|
| *Predictors* | *Estimates* | *CI* | *Estimates* | *CI* | *Estimates* | *CI* | *Estimates* | *CI* | *Estimates* | *CI* |
| Intercept | $3.82^{***}$ | 3.67 – 3.96 | $3.75^{***}$ | 3.60 – 3.90 | $3.75^{***}$ | 3.59 – 3.91 | $3.76^{***}$ | 3.61 – 3.92 | $3.66^{***}$ | 3.49 – 3.83 |
| accuracy | $0.59^{***}$ | 0.55 – 0.63 | $0.59^{***}$ | 0.55 – 0.63 | $0.59^{***}$ | 0.55 – 0.63 | $0.59^{***}$ | 0.55 – 0.63 | $0.59^{***}$ | 0.55 – 0.62 |
| RT | $-0.40^{***}$ | -0.42 – -0.37 | $-0.40^{***}$ | -0.42 – -0.37 | $-0.40^{***}$ | -0.42 – -0.37 | $-0.40^{***}$ | -0.42 – -0.37 | $-0.40^{***}$ | -0.42 – -0.37 |
| $\text{confidence}_1$ | | | $0.02^{*}$ | 0.00 – 0.04 | $0.02^{*}$ | 0.00 – 0.04 | $0.02^{**}$ | 0.01 – 0.04 | $0.05^{***}$ | 0.02 – 0.08 |
| $\text{confidence}_2$ | | | | | -0.00 | -0.02 – 0.01 | | | | |
| $\text{accuracy}_1$ | | | | | | | -0.03 | -0.07 – 0.01 | | |
| **Random Effects** | | | | | | | | | | |
| $\sigma^2$ | 0.61 | | 0.61 | | 0.61 | | 0.61 | | 0.60 | |
| $\tau_{00}$ | $0.13_{\text{ID}}$ | | $0.13_{\text{ID}}$ | | $0.13_{\text{ID}}$ | | $0.13_{\text{ID}}$ | | $0.13_{\text{ID}}$ | |
| ICC | 0.18 | | 0.17 | | 0.17 | | 0.17 | | 0.18 | |
| N | $36_{\text{ID}}$ | | $36_{\text{ID}}$ | | $36_{\text{ID}}$ | | $36_{\text{ID}}$ | | $36_{\text{ID}}$ | |
| Marginal $R^2$ / Conditional $R^2$ | 0.151 / 0.304 | | 0.154 / 0.301 | | 0.154 / 0.301 | | 0.153 / 0.300 | | 0.152 / 0.302 | |
| AIC | 30620.419 | | 30624.375 | | 30634.244 | | 30629.289 | | 30634.809 | |

*Note.* Hierarchical linear mixed effects regressions of trial-by-trial confidence predicted by past and present accuracy, past confidence, and reaction time for older adults. Lag into the past indicated by number suffix (e.g., $\text{confidence}_1$ indicates confidence on the previous trial). Control predictors from Model 5 not depicted. $^{*}p < .05$. $^{**}p < .01$. $^{***}p < .001$.

**Supplementary Table 9**
*Hierarchical Mixed Effects Regression Results – Younger Adults – BASE-II*

| | *Model 1.1* | | *Model 1.2* | | *Model 1.3* | | *Model 1.4* | | *Model 1.5* | |
|---|---|---|---|---|---|---|---|---|---|---|
| *Predictors* | *Estimates* | *CI* | *Estimates* | *CI* | *Estimates* | *CI* | *Estimates* | *CI* | *Estimates* | *CI* |
| Intercept | $2.68^{***}$ | 2.64 – 2.72 | $2.65^{***}$ | 2.60 – 2.70 | $2.64^{***}$ | 2.58 – 2.69 | $2.65^{***}$ | 2.60 – 2.70 | $2.71^{***}$ | 2.62 – 2.80 |
| accuracy | $0.42^{***}$ | 0.40 – 0.44 | $0.42^{***}$ | 0.40 – 0.44 | $0.42^{***}$ | 0.40 – 0.44 | $0.42^{***}$ | 0.40 – 0.44 | $0.42^{***}$ | 0.40 – 0.45 |
| RT | $-0.22^{***}$ | -0.23 – -0.21 | $-0.22^{***}$ | -0.23 – -0.21 | $-0.22^{***}$ | -0.23 – -0.21 | $-0.22^{***}$ | -0.23 – -0.21 | $-0.22^{***}$ | -0.23 – -0.21 |
| $\text{confidence}_1$ | | | 0.01 | -0.00 – 0.02 | 0.01 | -0.00 – 0.02 | 0.01 | -0.00 – 0.02 | -0.01 | -0.04 – 0.02 |
| $\text{confidence}_2$ | | | | | 0.00 | -0.01 – 0.02 | | | | |
| $\text{accuracy}_1$ | | | | | | | -0.00 | -0.02 – 0.02 | | |
| **Random Effects** | | | | | | | | | | |
| $\sigma^2$ | 0.37 | | 0.37 | | 0.37 | | 0.37 | | 0.37 | |
| $\tau_{00}$ | $0.07_{ID}$ | | $0.07_{ID}$ | | $0.07_{ID}$ | | $0.07_{ID}$ | | $0.07_{ID}$ | |
| ICC | 0.15 | | 0.15 | | 0.15 | | 0.15 | | 0.15 | |
| N | $397_{ID}$ | | $397_{ID}$ | | $397_{ID}$ | | $397_{ID}$ | | $397_{ID}$ | |
| Marginal $R^2$ / Conditional $R^2$ | 0.216 / 0.337 | | 0.217 / 0.335 | | 0.217 / 0.335 | | 0.217 / 0.335 | | 0.217 / 0.336 | |
| AIC | 39140.869 | | 39147.851 | | 39157.762 | | 39156.945 | | 39173.795 | |

*Note.* Hierarchical linear mixed effects regressions of trial-by-trial confidence predicted by past and present accuracy, past confidence, and reaction time for younger adults. Lag into the past indicated by number suffix (e.g., $\text{confidence}_1$ indicates confidence on the previous trial). Control predictors from Model 5 not depicted. $^{*}p < .05$. $^{**}p < .01$. $^{***}p < .001$.

**Supplementary Table 10**
*Hierarchical Mixed Effects Regression Results – Older Adults – BASE-II*

| | *Model 1.1* | | *Model 1.2* | | *Model 1.3* | | *Model 1.4* | | *Model 1.5* | |
| --- | --- | --- | --- | --- | --- | --- | --- | --- | --- | --- |
| *Predictors* | *Estimates* | *CI* | *Estimates* | *CI* | *Estimates* | *CI* | *Estimates* | *CI* | *Estimates* | *CI* |
| Intercept | 2.65 $^{***}$ | 2.62 – 2.67 | 2.56 $^{***}$ | 2.53 – 2.59 | 2.53 $^{***}$ | 2.50 – 2.56 | 2.56 $^{***}$ | 2.53 – 2.59 | 2.61 $^{***}$ | 2.57 – 2.65 |
| accuracy | 0.17 $^{***}$ | 0.16 – 0.18 | 0.17 $^{***}$ | 0.16 – 0.18 | 0.17 $^{***}$ | 0.16 – 0.18 | 0.17 $^{***}$ | 0.16 – 0.18 | 0.17 $^{***}$ | 0.16 – 0.18 |
| RT | -0.15 $^{***}$ | -0.15 – -0.15 | -0.15 $^{***}$ | -0.15 – -0.15 | -0.15 $^{***}$ | -0.15 – -0.15 | -0.15 $^{***}$ | -0.15 – -0.15 | -0.15 $^{***}$ | -0.15 – -0.15 |
| $\text{confidence}_1$ | | | 0.04 $^{***}$ | 0.03 – 0.04 | 0.04 $^{***}$ | 0.03 – 0.04 | 0.04 $^{***}$ | 0.03 – 0.04 | 0.03 $^{***}$ | 0.01 – 0.04 |
| $\text{confidence}_2$ | | | | | 0.02 $^{***}$ | 0.01 – 0.02 | | | | |
| $\text{accuracy}_1$ | | | | | | | -0.00 | -0.01 – 0.01 | | |
| **Random Effects** | | | | | | | | | | |
| $\sigma^2$ | 0.32 | | 0.32 | | 0.32 | | 0.32 | | 0.32 | |
| $\tau_{00}$ | 0.15 $_{ID}$ | | 0.14 $_{ID}$ | | 0.13 $_{ID}$ | | 0.14 $_{ID}$ | | 0.14 $_{ID}$ | |
| ICC | 0.32 | | 0.30 | | 0.30 | | 0.30 | | 0.30 | |
| N | 1447 $_{ID}$ | | 1447 $_{ID}$ | | 1447 $_{ID}$ | | 1447 $_{ID}$ | | 1447 $_{ID}$ | |
| Marginal $R^2$ / Conditional $R^2$ | 0.123 / 0.404 | | 0.128 / 0.393 | | 0.131 / 0.389 | | 0.128 / 0.393 | | 0.129 / 0.394 | |
| AIC | 130778.155 | | 130672.868 | | 130663.505 | | 130683.763 | | 130681.323 | |

*Note.* Hierarchical linear mixed effects regressions of trial-by-trial confidence predicted by past and present accuracy, past confidence, and reaction time for older adults. Lag into the past indicated by number suffix (e.g., $\text{confidence}_1$ indicates confidence on the previous trial). Control predictors from Model 5 not depicted. $^{*}p < .05$. $^{**}p < .01$. $^{***}p < .001$

### Supplementary Results 5. The effect of type of Type II responses

#### Age differences in the accuracy-confidence relationship are driven by older adults having general increases in confidence for inaccurate responses

The trial-level mixed-effects model (MEM) reported in the main text show that the group x accuracy interaction is primarily driven by older adults exhibiting higher confidence for incorrect responses (Figure 2A and 2D from paper). These high confidence incorrect responses might be either high confidence false alarms (HC FA) or high confidence misses (HC Misses). We thus additional checks to assess whether the confidence x accuracy association was primarily driven by either high confidence false alarms, high confidence misses, or equally by both. This was carried out in sample I due to the large number of trials (400 trials per subject).

Each of the 400 experimental trials were first classified based on a combination of memory and confidence responses out of the total 400 experimental trials in MERLIN. We observe age-differences in proportions of both HCFA and HC Misses (Fig. 2; also represented within-subject for HCFA and HC Misses in Fig. 3). These data suggest that it is not only HCFA uniquely that drive the higher confidence in inaccurate responses, but also HC Misses.

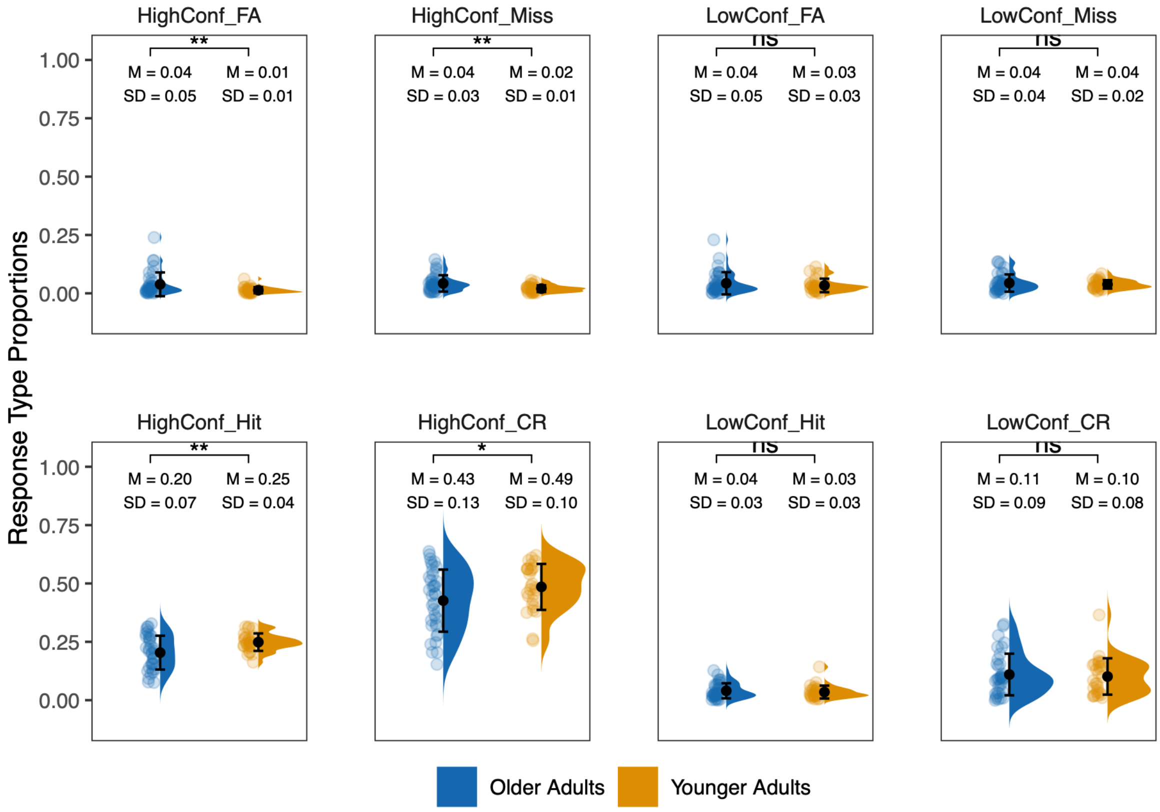


**Supplementary Figure 2.** For every subject, trials were classified into one of 8 possible response types based on confidence response (high conf or low conf) and memory response (hit, miss, FA, CR), and the proportion of responses for each response type are plotted (proportion out of a total of 400 trials across the 8 possible groupings). M = mean proportion across subjects. SD = standard deviation. For example, a mean of 0.04 proportion would indicate a mean of 16 trials.

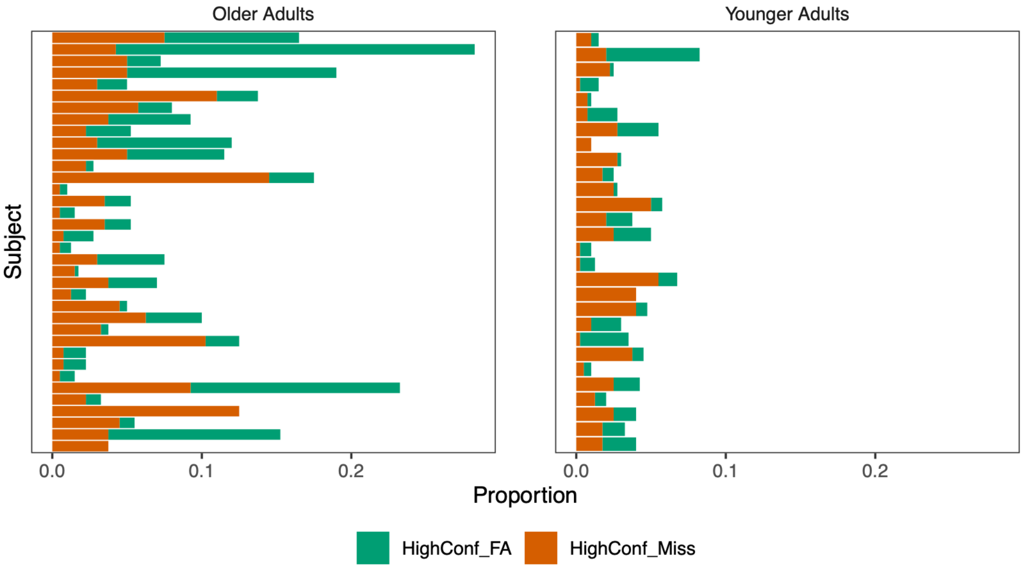


**Supplementary Figure 3.** Proportions of high confidence false alarms and high confidence misses plotted for each subject.

This was formally tested by running the following control model which included the type II responses (trial level memory response types as a function of confidence response) to asses (a) trial response types (hit, miss, FA or CR) instead of accuracy, and (b) past-trial response type (trial_response_1) interacting with past trial confidence (confidence_lag1) to see if the previous trial response type is related to a greater or smaller confidence leak.

confidence ~ group*(trial_response + RT_mem + confidence_lag_1*trial_response_1) + (1|ID))

In congruence with the previous figures, it is both high confidence false alarms and high confidence misses which seem to drive the group x confidence x accuracy interaction from the main mixed effects model reported in the paper (Fig. 4 below).

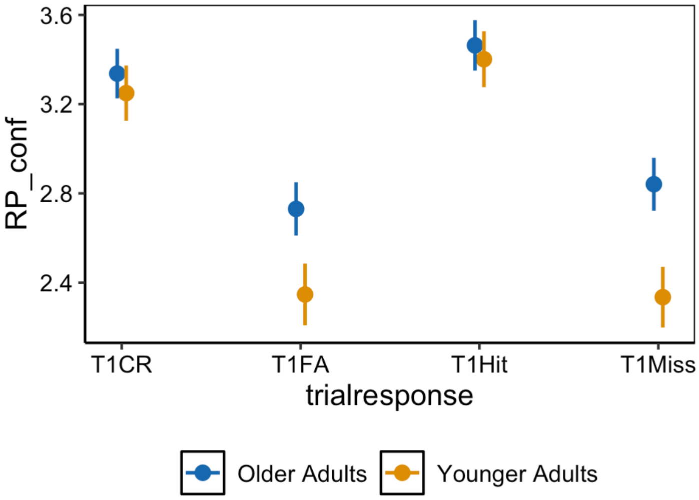


**Supplementary Figure 4.** Relation between memory trial response types (hits, misses, FAs, CR; x-axis) and confidence (y-axis).

There was additionally no interaction between the different path memory trial_response types in terms of the confidence leak; the beta estimate (i.e., the slope, which is the confidence leak estimate) is the same across the memory trial_response types. The main group*past trial confidence interaction also remains significant, with a significant positive confidence leak in older adults, and no significant effect in younger adults

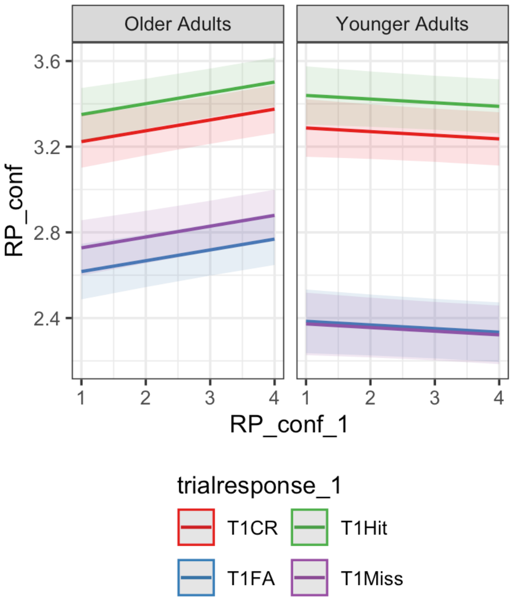


**Supplementary Figure 5.** There was no interaction of memory trial response type (hit, miss, FA, CR; colored lines) with past trial confidence (RP_conf_1) in predicting current trial confidence (RP_conf; y-axis).

These results thus indicate that i) the age differences in the accuracy-confidence relationship are driven by older adults having general increases in confidence for inaccurate responses, due to both a higher proportion of high confidence false alarms and high confidence misses; ii) the type of memory response causing the high confidence does not impact the confidence leak.

#### Supplementary Results 6. No Relation Between Confidence Leak and Stimulus Properties (Trial Condition and Pair Quality)

A confidence leak may be one of the sources of suboptimal metacognitive performance. However, it is important to note that the confidence leak should be independent of stimuli attributes. In the perceptual domain such stimuli attributes include contrast or attention load.[2] In the memory domain (and particularly regarding our study design) this may constitute attributes such as cue familiarity and representation quality.

Condition and quality were thus included as a lagged factor (i.e., the quality and condition on the previous trial) modelled as an interaction with past confidence ($\text{confidence}_1$) to test whether any potential confidence leak effect was modulated by this factor (i.e., arising due to a configuration of trials). They were not examined on the current trial level to avoid redundancy, as these are closely related to accuracy. For BASE-II, only condition was modelled. For MERLIN, due to multicollinearity, condition and quality were included as a combined factor with five levels (high-old, high-rearranged, low-old, low-rearranged, new). This combined factor within the model was also the winning model against models modelling $\textit{condition}_1$ and $\textit{quality}_1$ separately and together, either as an added predictor or as an interaction (see supplementary materials for details).

#### Model Comparisons for Condition and Quality Fixed Effect Inclusion in Trial-Level Mixed Effects Models (MERLIN)

The following models were compared to assess how to best include past trial condition and past trial quality for the MERLIN data due to collinearity between condition and quality. Past trial condition (levels: old, new, rearranged), past trial quality (levels: high, low), and a combined factor, past trial cond_qual with five levels (cond[old]_qual[high], cond[old]_qual[low], cond[rearranged]_qual[high], cond[rearranged]_qual[low], cond[new]) were tested. Condition and quality could not be added together in the same model due to high collinearity. The winning model (Model A.3.) was used in main models.

**Model A.1.** $\text{confidence} \sim \text{group}*(\text{accuracy} + \text{RT} + \text{confidence}_1*\text{condition}_1) + (1 \mid \text{participant})$

**Model A.2.** $\text{confidence} \sim \text{group}*(\text{accuracy} + \text{RT} + \text{confidence}_1*\text{quality}_1) + (1 \mid \text{participant})$

**Model A.3.** $\text{confidence} \sim \text{group}*(\text{accuracy} + \text{RT} + \text{confidence}_1*\text{cond\_qual}_1) + (1 \mid \text{participant})$

$\text{AIC}_{\text{ModelA.1}} = 57554.770$, $\text{AIC}_{\text{ModelA.2}} = 57555.039$, $\mathbf{AIC_{ModelA.3} = 57502.568}$

### Supplementary Results 7. No Relation between Confidence Leak and Metacognitive Bias

It should be emphasized that the confidence leak cannot be attributed to or confused with metacognitive bias (bias towards overall high or low confidence) as they describe two different phenomena; the confidence leak is the temporal autocorrelation or serial dependency of confidence on a trial-by-trial basis, indicating that the simple act of making a confidence judgement may be providing information that can be incorporated into the following trial as part of the information available for the making of the confidence judgement. Conversely, metacognitive bias refers to the overall tendency to rate confidence higher irrespective of performance. In our study, while mean confidence (a common measure of bias) was high for both groups, so too was mean accuracy (see Table 1). Accuracy and confidence are shown to be closely related, both in the literature[3] and as indicated in our results, and therefore higher confidence was expected. To ensure the confidence leak was not confounded by metacognitive bias, the confidence leak estimates and mean confidence were correlated. No significant relation was found in either of the groups (**MERLIN:** younger: $r(27)=.22$, $p=.249$; older: $r(34)=-.18$, $p=.287$; **BASE-II:** younger: $r(1345)=0$, $p=.867$; older: $r(393)=.01$, $p=.860$).

### Supplementary Results 8. Trial-Level Mixed Effects Models with Random Slopes

We additionally tested a trial-level model with the inclusion of random slopes for all three main predictors of interest (accuracy, RT, confidence_lag1). However, the random slopes (particularly for the confidence leak) explained little additional variance. With this model, all the fixed-effect and interaction results (plotted below) remain congruent with the results reported in the manuscript. That is, the confidence leak effect remains significant and positive in older adults, non-significant in younger adults, and the group interaction also remains significant.

Results from Random Intercept Random Slope Model (MERLIN)

confidence ~ group*(accuracy + RT_mem + confidence_lag1*conditionquality_lag1) + (1 + accuracy + RT_mem + confidence_lag1 | subject)

Fixed effects

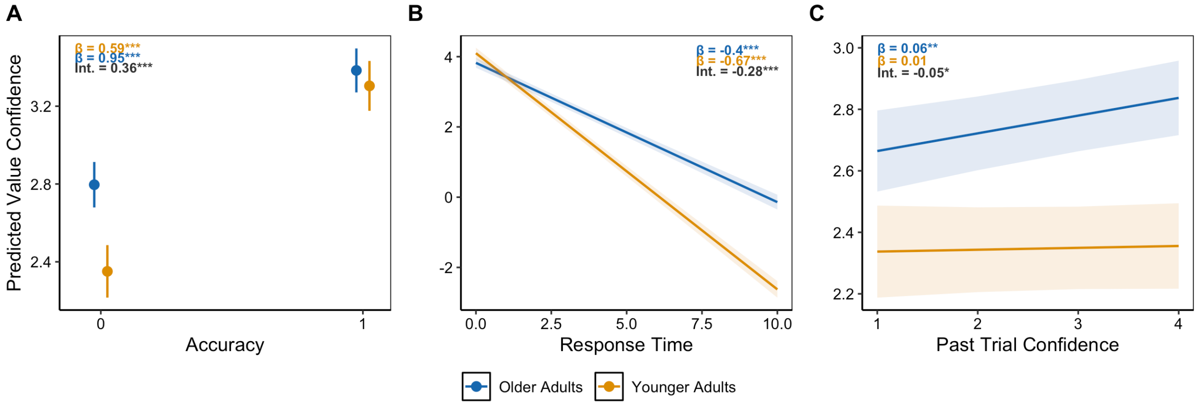



Random slope

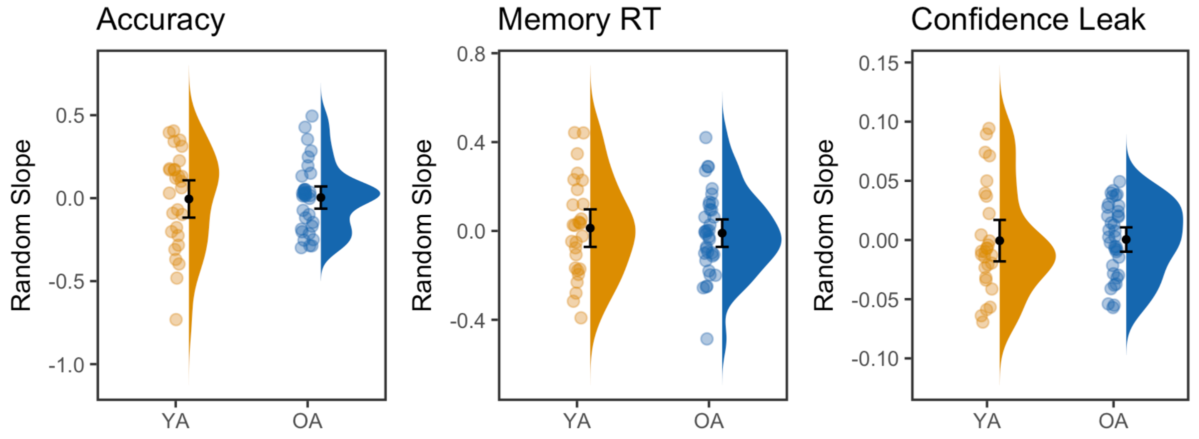



**Supplementary Figure 6.** Fixed and random effects from random intercept-random slope model.

#### Supplementary Results 9. Confidence Leak (Individual Estimates) and Metacognitive Efficiency Relation

Model 1: m-ratio ~ group
Model 2: m-ratio ~ group + confleak
Model 3: m-ratio ~ group*confleak

**Supplementary Table 11.** Model comparison for confidence leak and m-ratio associations.

| Model | Res. Df | RAA | Df | Sum of Sq | F | Pr(>F) |
|---|---|---|---|---|---|---|
| | **MERLIN** | | | | | |
| 1 | 62 | 2.11 | | | | |
| 2 | 61 | 2.04 | 1 | 0.074 | 2.23 | 0.14 |
| 3 | 60 | 1.99 | 1 | 0.049 | 1.47 | 0.23 |
| | **BASE-II** | | | | | |
| 1 | 1740 | 35.45 | | | | |
| 2 | 1739 | 35.43 | 1 | 0.027 | 1.32 | 0.25 |
| 3 | 1738 | 35.41 | 1 | 0.015 | 0.73 | 0.39 |

### Supplementary Results 10. Individual Confidence Leak Estimates and as MEM-Estimated Random Effects

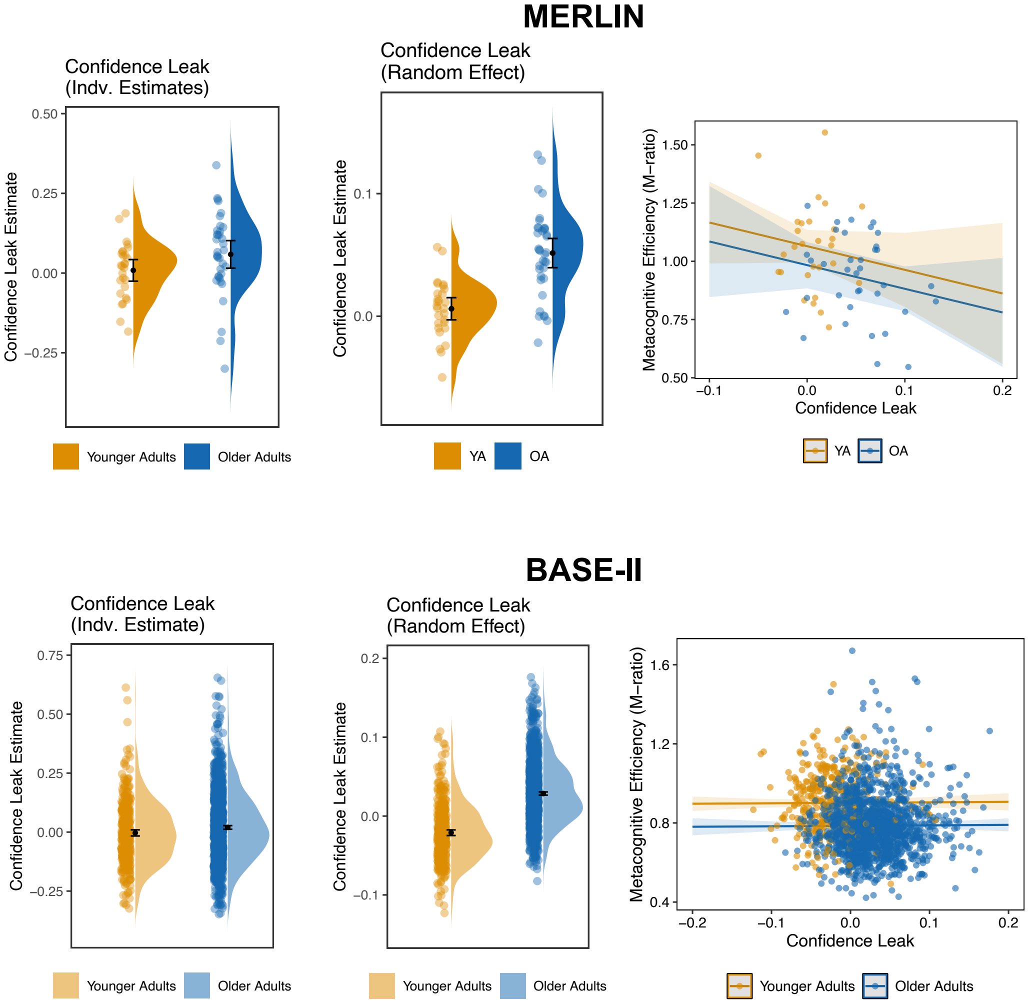



**Supplementary Figure 7.** Individual and random effect estimates of confidence leak.

### Supplementary Results 11. Univariate fMRI Activation Results (MERLIN)

#### Supplementary Table 12

*Univariate Activation Results – Commonalities and Age Differences*

| Region | Side | Voxels | Peak *z* score | $P_{FWE}$ Cluster Corrected | Peak MNI Voxel | | |
|---|---|---|---|---|---|---|---|
| | | | | | x | y | z |
| **GLM1 Confidence Related Activity** | | | | | | | |
| ***Confidence > Control (Common to Both Groups)*** | | | | | | | |
| dACC/Superior Frontal Gyrus Medial | L/R | 2375 | 7.8 | <.0001 | -2 | 28 | 34 |
| Precuneus/Cerebellum/Lingual/ Fusiform/Hippocampus | L/R | 8764 | 7.71 | <.0001 | 24 | -56 | -18 |
| Putamen/Pallidum/Thalamus | L | 148 | 7.66 | <.0001 | -18 | 0 | 14 |
| Pallidum/Thalamus | R | 316 | 7.61 | <.0001 | 18 | 0 | 18 |
| Posterior Orbital Gyrus/Insula | R | 548 | 7.07 | <.0001 | 38 | 22 | -10 |
| Posterior Orbital Gyrus/Insula | L | 2852 | 6.97 | <.0001 | -32 | 48 | 0 |
| Postcentral Gyrus | L | 200 | 6.07 | <.0001 | -42 | -20 | 54 |
| Inferior Frontal Gyrus Triangular Area | R | 272 | 5.63 | <.0001 | 50 | 28 | 36 |
| Angular Gyrus | L | 119 | 5.6 | <.0001 | -36 | -60 | 44 |
| Cuneus/Precuneus | L | 25 | 5.35 | .001 | -8 | -76 | 34 |
| Middle Frontal Gyrus | R | 59 | 5.32 | <.0001 | 36 | 52 | 10 |
| Cingulate Gyrus/BA 23 | L | 58 | 5.29 | <.0001 | -4 | -18 | 28 |
| Cerebellum/Fusiform | L | 28 | 5.25 | .001 | -30 | -34 | -28 |
| Dorsolateral Superior Frontal Gyrus | R | 34 | 5.24 | .001 | 30 | 56 | -6 |
| ***Control > Confidence (Common to Both Groups)*** | | | | | | | |
| sACC | R | 265 | 6.92 | <.0001 | -2 | 24 | -10 |
| Frontal Superior Medial Gyrus | R | 35 | 5.25 | .001 | 2 | 56 | 2 |
| Middle Cingulate | R | 28 | 5.87 | .001 | 8 | -24 | 44 |
| ***Confidence > Control (Younger > Older)*** | | | | | | | |
| Putamen | L | 621 | 6.85 | <.0001 | -28 | 12 | 2 |
| Putamen | R | 400 | 6.18 | <.0001 | 30 | -2 | 0 |
| ***Control > Confidence (Younger > Older)*** | | | | | | | |
| No sig. clusters | | | | | | | |
| **GLM2 Confidence Level Related Activity** | | | | | | | |
| ***High > Low (Common to Both Groups)*** | | | | | | | |
| Cerebellum/Lingual | R | 646 | 7.71 | <.0001 | 18 | -52 | -22 |
| Frontal Med Orb / sACC | L | 716 | 7.30 | <.0001 | 2 | 38 | -12 |
| Middle Cingulate | L | 64 | 5.75 | <.0001 | 14 | 32 | -4 |
| Caudate | R | 87 | 5.87 | <.0001 | 22 | -6 | 28 |
| Precentral/Postcentral | L | 1890 | 8 | <.0001 | -34 | -22 | 54 |
| Middle Cingulate / SMA | L | 51 | 6.75 | <.0001 | -6 | -14 | 48 |
| ***Low > High (Common to Both Groups)*** | | | | | | | |
| Cerebellum | L | 363 | 8 | <.0001 | -18 | -52 | -22 |
| Postcentral | R | 2779 | 7.28 | <.0001 | 44 | -28 | 56 |
| Middle Cingulate / SMA | R | 50 | 6.35 | <.0001 | 8 | -12 | 52 |
| ***High > Low (Younger > Older)*** | | | | | | | |
| No sig. clusters | | | | | | | |
| ***Low > High (Younger > Older)*** | | | | | | | |
| Insula | R | 142 | 5.66 | <.0001 | 30 | 22 | -4 |
| Ventrolateral Thalamus | R | 145 | 5.55 | <.0001 | 12 | -10 | 8 |
| Inferior Frontal Gyrus | R | 71 | 5.34 | <.0001 | 48 | 10 | 26 |
| Insula | L | 26 | 5.08 | .003 | -32 | 28 | -8 |

*Note.* Brain regions showing areas of univariate activation common to both younger and older adults in confidence verses control, low confidence verses high confidence. All results thresholded at $p<.05$, FWE-corrected and $k=20$ voxels within each group, overlaid to see overlap between the two, and further thresholded at $k=20$ voxels.

### Supplementary Results 12. Brain-Behavior Relationships (MERLIN)

#### Brain Parameter Correlation Plots

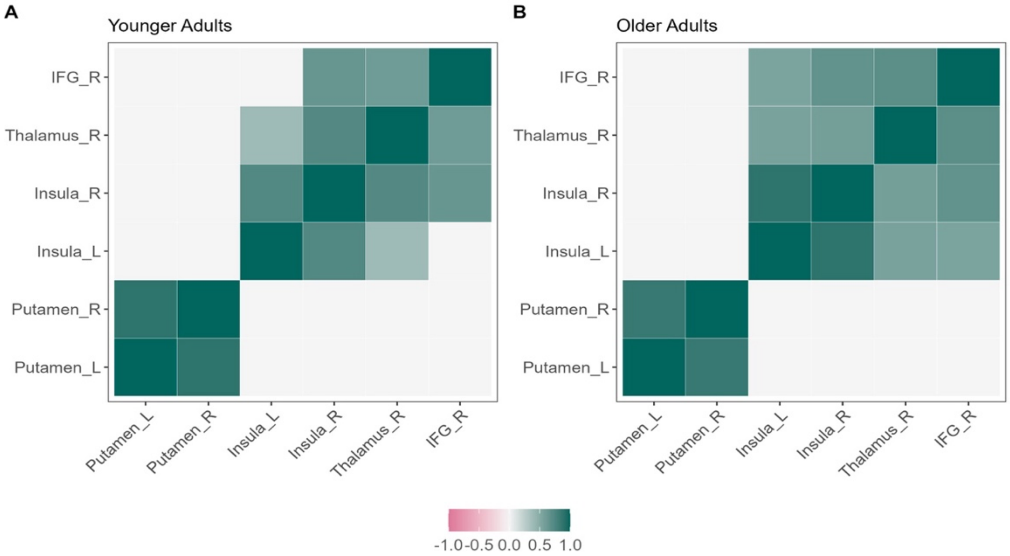



**Supplementary Figure 8.** Correlation plot of brain parameters for younger and older adults.

#### Models

Model 2.1. confidence leak ~ group + INS-IFG-THAL+ PUT
Model 2.2. confidence leak ~ group*(INS-IFG-THAL+ PUT)
Model 2.3. mratio ~ group + INS-IFG-THAL + PUT
Model 2.4. mratio ~ group*(INS-IFG-THAL + PUT)

#### Model Comparisons

**Supplementary 13.** Model comparison test for age differences in brain parameters predicting confidence leak or m-ratios.

| Model# | Res. Df | RSS | Df | Sum of Sq | F-value | Pr(>F) |
|---|---|---|---|---|---|---|
| | **Confidence Leak** | | | | | |
| 2.1 | 60 | 0.70 | | | | |
| 2.2 | 58 | 0.64 | 2 | 0.064 | 2.88 | 0.064 |
| | **M-ratio** | | | | | |
| 2.3 | 60 | 2.00 | | | | |
| 2.4 | 58 | 1.97 | 2 | 0.033 | 0.49 | 0.62 |

*Note.* Group interaction terms did not explain additional variance.

#### Model Results

**Supplementary Table 14. Brain-behaviour relation results.**

| Model # | Outcome Variable | Predictors | Estimate | SE | t-value | p-value |
|---|---|---|---|---|---|---|
| 2.1 | Confidence leak | Intercept | **0.07** | **0.019** | **3.72** | **<.001** |
| | | Younger | 0.03 | 0.046 | 0.58 | .567 |
| | | INS-IFG-THAL | **-0.01** | **0.004** | **-2.42** | **.018** |
| | | PUT | -0.00 | 0.005 | -0.57 | .573 |
| 2.3 | M-ratio | Intercept | **0.94** | **0.031** | **29.96** | **<.001** |
| | | Younger | **0.21** | **0.077** | **2.78** | **.007** |
| | | INS-IFG-THAL | -0.00 | 0.006 | -0.23 | .816 |
| | | PUT | -0.02 | 0.009 | -1.81 | .074 |

*Note.* Regression results to assess individual differences in univariate activation parameters (for areas showing age differences) in relation to the confidence leak (Model 2.1) and m-ratio (Model 2.3).

Reference level corresponds to older adults. INS-IFG-THAL = within-subject averaged beta estimates of difference in activation between low confidence and high confidence from cluster in bilateral insula, right IFG and right thalamus. PUT = within-subject averaged bilateral putamen cluster beta estimates of difference in activation between confidence and control.

#### INS-IFG-THAL effects specifically relate to confidence leak

For the m-ratio, while the model including activation parameters was significant, ($R^2=0.15$, $F(3,60)=3.66$, $p=0.017$, adj. $R^2=0.11$), the effect was driven primarily due to the group term ($\beta=0.21$, $p=.007$). Neither the insula, IFG and thalamus estimates ($\beta=-0.001$, $p=.82$) nor the putamen estimates ($\beta=-0.02$, $p=.07$) were significant predictors of the m-ratio.

To assess the specificity of the fronto-thalamic activity modulation in relating to the confidence leak, we compared the confidence leak-fronto-thalamic coefficients to the m-ratio-fronto-thalamic coefficients. Given that there was no group interaction effect for either model, we compared simple zero-order correlations (using a comparison of dependent correlations).[4] The correlation between m-ratio and INS-IFG-THAL ($r=.21$, $p=0.93$) and between confidence leak and INS-IFG-THAL ($r=-.36$, $p=0.003$); significantly differed ($z = 2.89$, $p = .004$; $\Delta r = .57$, 95% CI [.19, .99]).

However, the zero-order associations reported above do not account for the group term in the model, and are also inflated due to directionality of effects. To further directly compare the coefficients, an additional model was run on standardized values with the confidence leak and m-ratio as predictors of INS-IFG-THAL activity in order to directly include them in the same model. The standardized coefficients allow for a direct comparison of the coefficients.

*INS-IFG-THAL ~ group + confidence leak + mratio*

This model was significant ($R^2 = 0.52$, $F(3, 60) = 21.56$, $p < .001$, adj. $R2 = 0.49$). The model's intercept, corresponding to group = Older, confleak_z = 0 and mratio_z = 0, is at -0.57 (95% CI [-0.82, -0.33], $t(60) = -4.68$, $p < .001$). Within this model, the effect of group [Younger] is statistically significant and positive (beta = 1.31, 95% CI [0.92, 1.69], $t(60) = 6.81$, $p < .001$). The effect of confidence leak estimates is statistically significant and negative (beta = -0.23, 95% CI [-0.42, -0.04], $t(60) = -2.48$, $p = 0.016$). The effect of m-ratios is statistically non-significant and negative (beta = -0.06, 95% CI [-0.25, 0.13], $t(60) = -0.62$, $p = 0.538$)

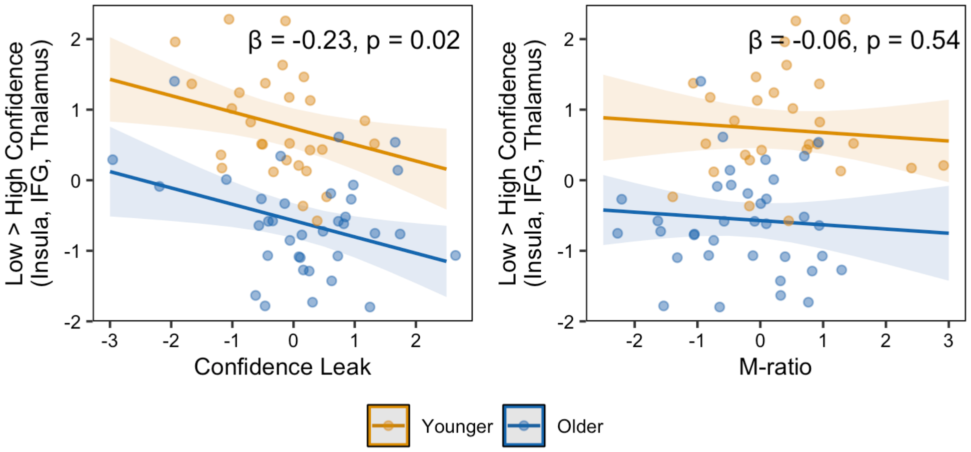


**Supplementary Figure 9.** Confidence leak and m-ratio predicting fronto-thalamic activity.

### Supplementary Results 13. Longitudinal Metametrics

A three-step procedure was used to carry out the longitudinal models.

#### Base Model

First the base model for each metametric was established: metric ~ group*(time + baseline_age + exposure) + (1 | ID).

#### Exposure Type Selection

Tested which form of exposure best fits a given metric through stepwise model comparisons:

M1: metric ~ group*(time + baseline_age + $exposure_{none}$) + (1 | ID)
M2: metric ~ group*(time + baseline_age + $exposure_{constant}$) + (1 | ID)
M3: metric ~ group*(time + baseline_age + $exposure_{growing}$) + (1 | ID)
M4: metric ~ group*(time + baseline_age + $exposure_{diminishing}$) + (1 | ID)

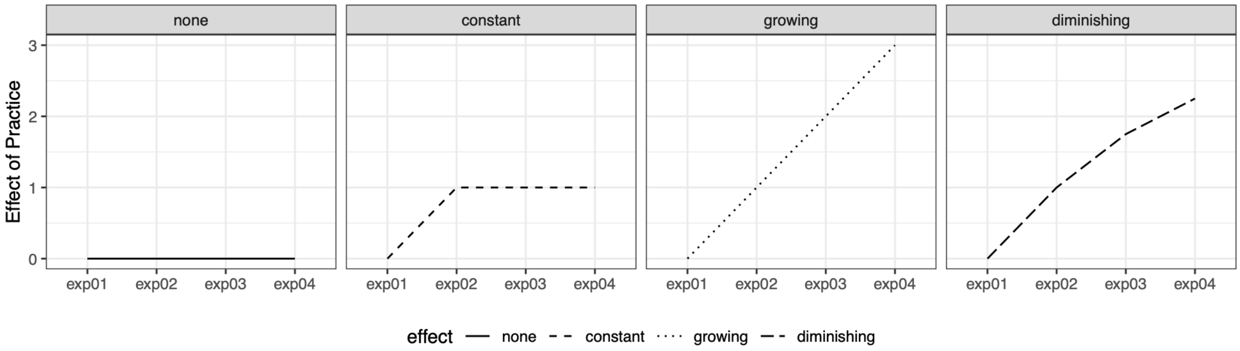


**Supplementary Figure 10.** Forms of practice effects tested.

#### Random Effects Selection

For confidence, m_ratio, meta-$d'$, and $d'$, the random-slope model was not supported by the data. The likelihood-ratio tests were uniformly non-significant, AIC increased slightly when the slope was added, and the estimated slope variances were extremely small (0.000–0.008 per year). In contrast, all outcomes showed appreciable between-person variability in baseline levels. Collectively, the results indicate that while participants differed in their overall level of performance or metacognition, there was little evidence that they differed in their rate of change over time. Consequently, the random-intercept models appeared to be the most appropriate and parsimonious models for all four outcomes.

RI model: metric ~ group*(time + baseline_age + $exposure_{winning}$) + (1 | ID) [winning model]
RS1 model: metric ~ group*(time + baseline_age + $exposure_{winning}$) + (1+time | ID)
RS2 model: metric ~ group*(time + baseline_age + $exposure_{winning}$) + (1 | ID) + (0 + time | ID) [uncorrelated intercepts and slopes]

##### Mean Confidence

likelihood-ratio test: $\chi^2(1) = 0.29$, $p = .59$

- individual differences in baseline confidence (random-intercept SD = 0.31)
- no individual differences in rates of change over time (random-slope SD = 0.006 per year)

##### M-ratio

likelihood-ratio test: $\chi^2(1) = 0.00$, $p = 1.00$

- individual differences in baseline confidence random-intercept SD = 0.042
- no individual differences in rates of change over time (random-slope SD = 0.000)

Meta-d’

likelihood-ratio test: $\chi^2(1) = 0.52$, $p = .47$

- individual differences in baseline confidence (random-intercept SD = 0.30)
- no individual differences in rates of change over time (random-slope SD = 0.008 per year)

d’

likelihood-ratio test: $\chi^2(1) = 0.01$, $p = .92$

- individual differences in baseline confidence (random-intercept SD = 0.32)
- no individual differences in rates of change over time (random-slope SD = 0.004 per year)

### Supplementary Results 14. Longitudinal Metametrics Model Results

#### Table 15. Longitudinal Metametrics Models - Group model results

| | *Confidence (Unadj)* | | *Confidence (Adj)* | | *d (Unadj)* | | *d (Adj)* | | *metad (Unadj)* | | *metad (Adj)* | | *mratio (Unadj)* | | *mratio (Adj)* | |
| --- | --- | --- | --- | --- | --- | --- | --- | --- | --- | --- | --- | --- | --- | --- | --- | --- |
| *Predictors* | *Estimates* | *CI* | *Estimates* | *CI* | *Estimates* | *CI* | *Estimates* | *CI* | *Estimates* | *CI* | *Estimates* | *CI* | *Estimates* | *CI* | *Estimates* | *CI* |
| (Intercept) | 2.257 *** | 2.237 – 2.277 | 2.256 *** | 2.236 – 2.276 | 1.188 *** | 1.162 – 1.213 | 1.171 *** | 1.145 – 1.198 | 0.900 *** | 0.879 – 0.921 | 0.899 *** | 0.878 – 0.920 | 0.768 *** | 0.761 – 0.775 | 0.767 *** | 0.760 – 0.774 |
| age_baseline | -0.034 *** | -0.052 – -0.016 | -0.033 *** | -0.051 – -0.015 | -0.084 *** | -0.106 – -0.063 | -0.084 *** | -0.106 – -0.062 | -0.078 *** | -0.096 – -0.059 | -0.078 *** | -0.096 – -0.059 | -0.009 ** | -0.014 – -0.003 | -0.009 ** | -0.014 – -0.003 |
| retest (constant) | | | | | | | 0.132 *** | 0.075 – 0.190 | | | | | | | | |
| retest (growing) | | | 0.043 ** | 0.011 – 0.075 | | | | | | | 0.034 | -0.002 – 0.071 | | | 0.012 | -0.001 – 0.026 |
| group[Younger] | 0.128 *** | 0.086 – 0.169 | 0.128 *** | 0.086 – 0.170 | 0.608 *** | 0.555 – 0.662 | 0.625 *** | 0.570 – 0.680 | 0.777 *** | 0.733 – 0.821 | 0.772 *** | 0.728 – 0.816 | 0.182 *** | 0.167 – 0.197 | 0.178 *** | 0.163 – 0.193 |
| group[Younger]* age_baseline | 0.037 | -0.001 – 0.074 | 0.037 | -0.001 – 0.074 | 0.028 | -0.018 – 0.074 | 0.027 | -0.019 – 0.074 | 0.038 | -0.000 – 0.077 | 0.040 * | 0.001 – 0.079 | 0.016 * | 0.004 – 0.028 | 0.017 ** | 0.005 – 0.029 |
| groupYA* retest (constant) | | | | | | | -0.137 | -0.284 – 0.010 | | | | | | | | |
| groupYA* retest (growing) | | | -0.024 | -0.107 – 0.058 | | | | | | | 0.087 | -0.008 – 0.181 | | | 0.048 ** | 0.013 – 0.084 |
| groupYA* time (years) | 0.000 | -0.005 – 0.006 | 0.007 | -0.006 – 0.020 | 0.013 ** | 0.005 – 0.022 | 0.029 ** | 0.012 – 0.047 | 0.020 *** | 0.014 – 0.026 | 0.011 | -0.004 – 0.026 | 0.007 *** | 0.004 – 0.010 | 0.002 | -0.004 – 0.008 |
| time (years) | -0.009 *** | -0.012 – -0.007 | -0.018 *** | -0.025 – -0.011 | -0.025 *** | -0.028 – -0.021 | -0.040 *** | -0.047 – -0.032 | -0.022 *** | -0.025 – -0.019 | -0.029 *** | -0.038 – -0.021 | -0.002 ** | -0.003 – -0.001 | -0.005 ** | -0.008 – -0.002 |
| **Random Effects** | | | | | | | | | | | | | | | | |
| $\sigma^2$ | 0.06 | | 0.06 | | 0.15 | | 0.15 | | 0.09 | | 0.09 | | 0.02 | | 0.02 | |
| $\tau_{00}$ | 0.09 ID | | 0.09 ID | | 0.10 ID | | 0.11 ID | | 0.09 ID | | 0.09 ID | | 0.00 ID | | 0.00 ID | |
| ICC | 0.61 | | 0.61 | | 0.40 | | 0.41 | | 0.50 | | 0.50 | | 0.08 | | 0.08 | |
| N | 1873 ID | | 1873 ID | | 1873 ID | | 1873 ID | | 1873 ID | | 1873 ID | | 1873 ID | | 1873 ID | |
| Marginal $R^2$ / Conditional $R^2$ | 0.029 / 0.617 | | 0.031 / 0.617 | | 0.236 / 0.545 | | 0.238 / 0.549 | | 0.408 / 0.705 | | 0.411 / 0.708 | | 0.236 / 0.298 | | 0.239 / 0.301 | |
| AIC | 2825.819 | | 2833.605 | | 5478.559 | | 5471.102 | | 3685.178 | | 3689.011 | | -3922.230 | | -3919.999 | |
| log-Likelihood | -1404.909 | | -1406.802 | | -2731.280 | | -2725.551 | | -1834.589 | | -1834.506 | | 1969.115 | | 1969.999 | |

* $p<0.05$   ** $p<0.01$   *** $p<0.001$

#### Table 16. Longitudinal Metametrics Models – Younger Adults Only

| | *Confidence (Unadj)* | | *Confidence (Adj)* | | *d (Unadj)* | | *d (Adj)* | | *metad (Unadj)* | | *metad (Adj)* | | *mratio (Unadj)* | | *mratio (Adj)* | |
|---|---|---|---|---|---|---|---|---|---|---|---|---|---|---|---|---|
| *Predictors* | *Estimates* | *CI* | *Estimates* | *CI* | *Estimates* | *CI* | *Estimates* | *CI* | *Estimates* | *CI* | *Estimates* | *CI* | *Estimates* | *CI* | *Estimates* | *CI* |
| (Intercept) | 2.385 *** | 2.357 – 2.412 | 2.384 *** | 2.356 – 2.412 | 1.797 *** | 1.742 – 1.852 | 1.796 *** | 1.740 – 1.852 | 1.678 *** | 1.628 – 1.727 | 1.671 *** | 1.621 – 1.721 | 0.950 *** | 0.938 – 0.962 | 0.945 *** | 0.932 – 0.957 |
| baseline age | 0.003 | -0.022 – 0.027 | 0.003 | -0.022 – 0.028 | -0.055 * | -0.104 – -0.007 | -0.055 * | -0.104 – -0.007 | -0.039 | -0.083 – 0.006 | -0.037 | -0.081 – 0.008 | 0.007 | -0.003 – 0.017 | 0.008 | -0.002 – 0.018 |
| retest (constant) | | | | | | | 0.006 | -0.135 – 0.146 | | | | | | | | |
| retest (growing) | | | 0.021 | -0.033 – 0.075 | | | | | | | 0.133 * | 0.027 – 0.238 | | | 0.061 *** | 0.031 – 0.091 |
| time (years) | -0.009 *** | -0.012 – -0.006 | -0.011 ** | -0.019 – -0.004 | -0.011 ** | -0.018 – -0.004 | -0.012 | -0.028 – 0.005 | -0.003 | -0.009 – 0.004 | -0.020 * | -0.035 – -0.005 | 0.005 *** | 0.003 – 0.007 | -0.003 | -0.007 – 0.001 |
| **Random Effects** | | | | | | | | | | | | | | | | |
| $\sigma^2$ | 0.03 | | 0.03 | | 0.16 | | 0.16 | | 0.12 | | 0.12 | | 0.02 | | 0.02 | |
| $\tau_{00}$ | 0.06 ID | | 0.06 ID | | 0.19 ID | | 0.19 ID | | 0.16 ID | | 0.17 ID | | 0.00 ID | | 0.00 ID | |
| ICC | 0.67 | | 0.67 | | 0.55 | | 0.55 | | 0.57 | | 0.58 | | 0.07 | | 0.08 | |
| N | 434 ID | | 434 ID | | 434 ID | | 434 ID | | 434 ID | | 434 ID | | 434 ID | | 434 ID | |
| Marginal $R^2$ / Conditional $R^2$ | 0.015 / 0.674 | | 0.016 / 0.674 | | 0.014 / 0.560 | | 0.014 / 0.559 | | 0.005 / 0.575 | | 0.012 / 0.589 | | 0.023 / 0.087 | | 0.043 / 0.116 | |
| AIC | 138.610 | | 145.395 | | 1242.611 | | 1248.043 | | 1088.234 | | 1088.293 | | -846.748 | | -853.743 | |
| log-Likelihood | -64.305 | | -66.697 | | -616.306 | | -618.021 | | -539.117 | | -538.147 | | 428.374 | | 432.871 | |

* $p<0.05$   ** $p<0.01$   *** $p<0.001$

#### Table 17. Longitudinal Metametrics Models – Older Adults Only

| | *Confidence (Unadj)* | | *Confidence (Adj)* | | *d (Unadj)* | | *d (Adj)* | | *metad (Unadj)* | | *metad (Adj)* | | *mratio (Unadj)* | | *mratio (Adj)* | |
|---|---|---|---|---|---|---|---|---|---|---|---|---|---|---|---|---|
| *Predictors* | *Estimates* | *CI* | *Estimates* | *CI* | *Estimates* | *CI* | *Estimates* | *CI* | *Estimates* | *CI* | *Estimates* | *CI* | *Estimates* | *CI* | *Estimates* | *CI* |
| (Intercept) | 2.257 *** | 2.236 – 2.278 | 2.256 *** | 2.235 – 2.277 | 1.188 *** | 1.164 – 1.212 | 1.171 *** | 1.146 – 1.196 | 0.900 *** | 0.881 – 0.919 | 0.899 *** | 0.880 – 0.918 | 0.768 *** | 0.760 – 0.775 | 0.767 *** | 0.760 – 0.774 |
| baseline age | -0.034 *** | -0.053 – -0.015 | -0.033 *** | -0.052 – -0.014 | -0.084 *** | -0.104 – -0.063 | -0.083 *** | -0.104 – -0.063 | -0.077 *** | -0.094 – -0.061 | -0.077 *** | -0.094 – -0.060 | -0.009 ** | -0.014 – -0.003 | -0.009 ** | -0.014 – -0.003 |
| retest (constant) | | | | | | | 0.131 *** | 0.074 – 0.188 | | | | | | | | |
| retest (growing) | | | 0.043 * | 0.009 – 0.077 | | | | | | | 0.034 * | 0.000 – 0.069 | | | 0.012 | -0.002 – 0.027 |
| time (years) | -0.009 *** | -0.012 – -0.007 | -0.018 *** | -0.026 – -0.011 | -0.024 *** | -0.028 – -0.020 | -0.039 *** | -0.047 – -0.032 | -0.022 *** | -0.025 – -0.019 | -0.029 *** | -0.037 – -0.022 | -0.002 ** | -0.003 – -0.001 | -0.005 ** | -0.008 – -0.001 |
| **Random Effects** | | | | | | | | | | | | | | | | |
| $\sigma^2$ | 0.07 | | 0.07 | | 0.15 | | 0.15 | | 0.08 | | 0.08 | | 0.02 | | 0.02 | |
| $\tau_{00}$ | 0.11 ID | | 0.10 ID | | 0.08 ID | | 0.08 ID | | 0.07 ID | | 0.07 ID | | 0.00 ID | | 0.00 ID | |
| ICC | | | 0.00 ID.time_yrs | | | | | | | | | | | | | |
| N | | | 0.20 ID | | | | | | | | | | | | | |
| Marginal $R^2$ / Conditional $R^2$ | 0.61 | | 0.62 | | 0.35 | | 0.36 | | 0.45 | | 0.45 | | 0.08 | | 0.08 | |
| AIC | 1439 ID | | 1439 ID | | 1439 ID | | 1439 ID | | 1439 ID | | 1439 ID | | 1439 ID | | 1439 ID | |
| log-Likelihood | 0.012 / 0.616 | | 0.014 / 0.622 | | 0.055 / 0.389 | | 0.060 / 0.396 | | 0.074 / 0.491 | | 0.075 / 0.492 | | 0.006 / 0.090 | | 0.007 / 0.089 | |

* $p<0.05$   ** $p<0.01$   *** $p<0.001$

#### Baseline age results from longitudinal model

Within the older adult’s group, across all measures there was a significant effect of baseline age, such that the older of the older adults exhibited lower values of mean confidence ($\beta_{baseline\text{-}age}$=-0.0334, $p$<.001), d’ ($\beta_{baseline\text{-}age}$=-0.084, $p$<.001), meta-d’ ($\beta_{baseline\text{-}age}$=-0.078, $p$<.001) and the mratio ($\beta_{baseline\text{-}age}$=-0.009, $p$<.001). Amongst the younger adults, baseline age did not predict mean confidence ($\beta_{baseline\text{-}age}$=0.0332, $p$=.054) or d’ ($\beta_{baseline\text{-}age}$=-0.0563, $p$=.24). However, higher baseline age did relate to lower metad’ ($\beta_{baseline\text{-}age}$=-0.0376, $p$=.04) and higher m-ratios ($\beta_{baseline\text{-}age}$=-0.0082, $p$=.006).

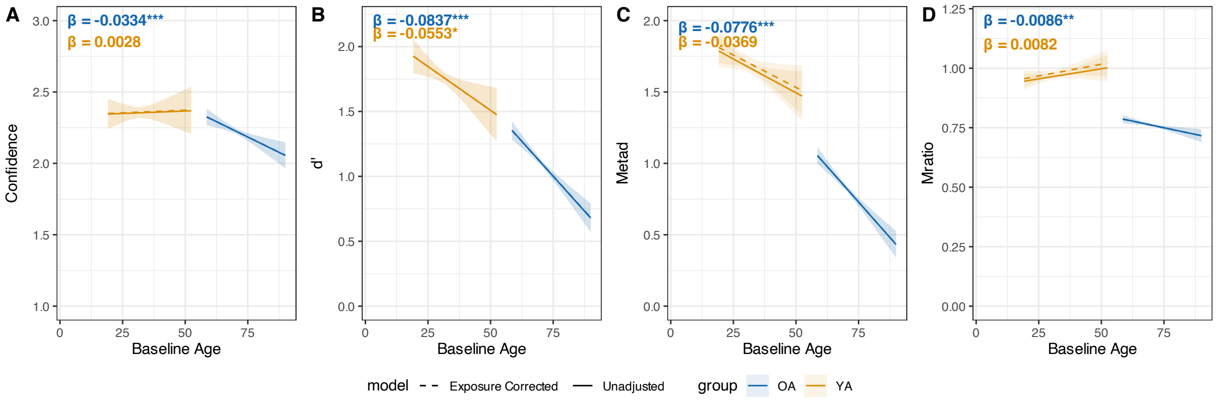


**Supplementary Figure 11.** Effects of baseline age from models.

### Supplementary Results 15. Longitudinal Trial-Level Mixed Effects Models

#### Model Comparisons

1. confidence ~ group*time*age_baseline*(accuracy + $RT_{mem}$ + $confidence_{lag1}$ + $confidence_{lag1}$*$condition_{lag1}$) + exp_grow + (1 + $confidence_{lag1}$*time | participant)

   Model failed to converge with max|grad| = 3.82746 (tol = 0.002, component 1)

   Model is nearly unidentifiable: very large eigenvalue

2. confidence ~ group*time*age_baseline*(accuracy + $RT_{mem}$ + $confidence_{lag1}$ + $confidence_{lag1}$*$condition_{lag1}$) + exp_grow + (1 + $confidence_{lag1}$*time | participant)

3. confidence ~ group*time*age_baseline*(accuracy + $RT_{mem}$ + $confidence_{lag1}$ + $confidence_{lag1}$*$condition_{lag1}$) + exp_grow + (1 | participant)

**Table 18. Longitudinal Trial-Level Models – Group Interaction**

| **Longitudinal Models** | | |
|---:|:---:|:---:|
| *Predictors* | *Estimates* | *CI* |
| (Intercept) | 2.4146 *** | 2.3847 – 2.4445 |
| accuracy1 | 0.1696 *** | 0.1607 – 0.1785 |
| age_baseline | 0.0017 | -0.0275 – 0.0308 |
| age_baseline:accuracy1 | -0.0053 | -0.0139 – 0.0033 |
| age_baseline:RP_conf_1 | -0.0101 * | -0.0193 – -0.0009 |
| age_baseline:RP_conf_1:condition_1newarranged | 0.0000 | -0.0048 – 0.0049 |
| age_baseline:RP_conf_1:condition_1old | 0.0024 | -0.0021 – 0.0069 |
| age_baseline:RT_mem | 0.0042 ** | 0.0015 – 0.0070 |
| exp_grow | 0.0099 | -0.0016 – 0.0213 |
| groupYA | 0.1943 *** | 0.1310 – 0.2576 |
| groupYA:accuracy1 | 0.2549 *** | 0.2337 – 0.2761 |
| groupYA:age_baseline | 0.0337 | -0.0270 – 0.0944 |
| groupYA:age_baseline:accuracy1 | -0.0261 * | -0.0469 – -0.0052 |
| groupYA:age_baseline:RP_conf_1 | 0.0182 | -0.0001 – 0.0366 |
| groupYA:age_baseline:RP_conf_1:condition_1newarranged | -0.0059 | -0.0157 – 0.0038 |
| groupYA:age_baseline:RP_conf_1:condition_1old | -0.0074 | -0.0165 – 0.0017 |
| groupYA:age_baseline:RT_mem | -0.0047 | -0.0111 – 0.0017 |
| groupYA:RP_conf_1 | -0.0931 *** | -0.1122 – -0.0740 |
| groupYA:RP_conf_1:age_baseline | | |
| groupYA:RP_conf_1:condition_1newarranged | 0.0110 * | 0.0011 – 0.0210 |
| groupYA:RP_conf_1:condition_1old | 0.0120 * | 0.0028 – 0.0213 |
| groupYA:RT_mem | -0.0683 *** | -0.0751 – -0.0614 |

| | | |
|---:|:---:|:---:|
| groupYA:time | 0.0013 *** | 0.0006 – 0.0020 |
| groupYA:time:accuracy1 | -0.0000 | -0.0004 – 0.0004 |
| groupYA:time:age_baseline | 0.0006 | -0.0002 – 0.0014 |
| groupYA:time:age_baseline:accuracy1 | 0.0002 | -0.0002 – 0.0006 |
| groupYA:time:age_baseline:RP_conf_1 | -0.0001 | -0.0004 – 0.0002 |
| groupYA:time:age_baseline:RP_conf_1:condition_1newarranged | 0.0000 | -0.0002 – 0.0002 |
| groupYA:time:age_baseline:RP_conf_1:condition_1old | 0.0000 | -0.0002 – 0.0002 |
| groupYA:time:age_baseline:RT_mem | -0.0002 *** | -0.0003 – -0.0001 |
| groupYA:time:RP_conf_1 | -0.0000 | -0.0003 – 0.0002 |
| groupYA:time:RP_conf_1:age_baseline | | |
| groupYA:time:RP_conf_1:condition_1newarranged | -0.0002 * | -0.0004 – -0.0000 |
| groupYA:time:RP_conf_1:condition_1old | -0.0002 ** | -0.0004 – -0.0001 |
| groupYA:time:RT_mem | -0.0001 | -0.0002 – 0.0000 |
| RP_conf_1 | 0.1086 *** | 0.0992 – 0.1181 |
| RP_conf_1:age_baseline | | |
| RP_conf_1:condition_1newarranged | -0.0001 | -0.0051 – 0.0048 |
| RP_conf_1:condition_1old | -0.0053 * | -0.0099 – -0.0008 |
| RT_mem | -0.1496 *** | -0.1524 – -0.1468 |
| time | -0.0011 *** | -0.0014 – -0.0007 |
| time:accuracy1 | -0.0002 * | -0.0003 – -0.0000 |
| time:age_baseline | -0.0005 ** | -0.0009 – -0.0002 |
| time:age_baseline:accuracy1 | -0.0001 | -0.0003 – 0.0000 |
| time:age_baseline:RP_conf_1 | 0.0001 * | 0.0000 – 0.0003 |
| time:age_baseline:RP_conf_1:condition_1newarranged | -0.0000 | -0.0001 – 0.0001 |
| time:age_baseline:RP_conf_1:condition_1old | -0.0000 | -0.0001 – 0.0000 |
| time:age_baseline:RT_mem | 0.0001 *** | 0.0000 – 0.0001 |
| time:RP_conf_1 | 0.0003 *** | 0.0001 – 0.0004 |
| time:RP_conf_1:age_baseline | | |
| time:RP_conf_1:condition_1newarranged | -0.0000 | -0.0001 – 0.0001 |
| time:RP_conf_1:condition_1old | -0.0000 | -0.0001 – 0.0001 |
| time:RT_mem | -0.0000 | -0.0001 – 0.0000 |
| $\sigma^2$ | 0.35 | |

| | |
|---:|:---:|
| $\tau_{00}$ | 0.19 $_{ID}$ |
| $\tau_{11}$ | 0.01 $_{ID.RP\_conf\_1}$ |
| $\rho_{01}$ | -0.76 $_{ID}$ |
| ICC | 0.21 |
| N | 1873 $_{ID}$ |
| Marginal $R^2$ / Conditional $R^2$ | 0.167 / 0.342 |
| AIC | 348462.830 |
| log-Likelihood | -173849.952 |

#### Table 19. Longitudinal Confidence Leak Model – Younger and Older Adults

**Longitudinal Models**

| | *YA* | | *OA* | |
|---|---|---|---|---|
| *Predictors* | *Estimates* | *CI* | *Estimates* | *CI* |
| (Intercept) | 2.6062 *** | 2.5581 – 2.6543 | 2.4170 *** | 2.3859 – 2.4481 |
| accuracy1 | 0.4248 *** | 0.4047 – 0.4449 | 0.1696 *** | 0.1608 – 0.1783 |
| age_baseline | 0.0374 | -0.0091 – 0.0839 | 0.0015 | -0.0287 – 0.0318 |
| age_baseline:accuracy1 | -0.0314 ** | -0.0513 – -0.0116 | -0.0052 | -0.0138 – 0.0033 |
| age_baseline:RP_conf_1 | 0.0076 | -0.0055 – 0.0207 | -0.0102 * | -0.0198 – -0.0005 |
| age_baseline:RP_conf_1:condition_1newarranged | -0.0061 | -0.0150 – 0.0027 | 0.0000 | -0.0048 – 0.0049 |
| age_baseline:RP_conf_1:condition_1old | -0.0050 | -0.0133 – 0.0032 | 0.0024 | -0.0021 – 0.0068 |
| age_baseline:RT_mem | -0.0007 | -0.0067 – 0.0053 | 0.0043 ** | 0.0015 – 0.0070 |
| exp_grow | -0.0102 | -0.0404 – 0.0199 | 0.0139 * | 0.0016 – 0.0263 |
| RP_conf_1 | 0.0169 * | 0.0035 – 0.0304 | 0.1076 *** | 0.0977 – 0.1176 |
| RP_conf_1:condition_1newarranged | 0.0111 * | 0.0021 – 0.0201 | -0.0003 | -0.0053 – 0.0046 |
| RP_conf_1:condition_1old | 0.0068 | -0.0017 – 0.0152 | -0.0054 * | -0.0100 – -0.0009 |
| RT_mem | -0.2177 *** | -0.2242 – -0.2112 | -0.1496 *** | -0.1523 – -0.1468 |
| time | 0.0004 | -0.0003 – 0.0012 | -0.0011 *** | -0.0015 – -0.0007 |
| time:accuracy1 | -0.0002 | -0.0005 – 0.0002 | -0.0002 * | -0.0003 – -0.0000 |
| time:age_baseline | 0.0001 | -0.0006 – 0.0009 | -0.0005 ** | -0.0009 – -0.0002 |
| time:age_baseline:accuracy1 | 0.0001 | -0.0003 – 0.0005 | -0.0001 | -0.0003 – 0.0000 |
| time:age_baseline:RP_conf_1 | 0.0000 | -0.0002 – 0.0002 | 0.0001 * | 0.0000 – 0.0003 |
| time:age_baseline:RP_conf_1:condition_1newarranged | -0.0000 | -0.0002 – 0.0002 | -0.0000 | -0.0001 – 0.0001 |
| time:age_baseline:RP_conf_1:condition_1old | -0.0000 | -0.0002 – 0.0001 | -0.0000 | -0.0001 – 0.0000 |
| time:age_baseline:RT_mem | -0.0001 * | -0.0002 – -0.0000 | 0.0001 *** | 0.0000 – 0.0001 |
| time:RP_conf_1 | 0.0002 * | 0.0000 – 0.0005 | 0.0003 *** | 0.0001 – 0.0004 |
| time:RP_conf_1:condition_1newarranged | -0.0002 * | -0.0004 – -0.0000 | -0.0000 | -0.0001 – 0.0001 |
| time:RP_conf_1:condition_1old | -0.0003 *** | -0.0004 – -0.0001 | -0.0000 | -0.0001 – 0.0001 |

| | | | | |
|---|---|---|---|---|
| time:RT_mem | -0.0001 * | -0.0002 – -0.0000 | -0.0000 | -0.0001 – 0.0000 |
| Random Effects | | | | |
| $\sigma^2$ | 0.38 | | 0.34 | |
| $\tau_{00}$ | 0.09 $_{ID}$ | | 0.22 $_{ID}$ | |
| $\tau_{11}$ | 0.00 $_{ID.RP\_conf\_1}$ | | 0.02 $_{ID.RP\_conf\_1}$ | |
| $\rho_{01}$ | -0.66 $_{ID}$ | | -0.77 $_{ID}$ | |
| ICC | 0.13 | | 0.23 | |
| N | 434 $_{ID}$ | | 1439 $_{ID}$ | |
| Marginal $R^2$ / Conditional $R^2$ | 0.236 / 0.338 | | 0.144 / 0.342 | |
| AIC | 67617.076 | | 280542.794 | |
| log-Likelihood | -33622.418 | | -140067.743 | |

* $p<0.05$   ** $p<0.01$   *** $p<0.001$

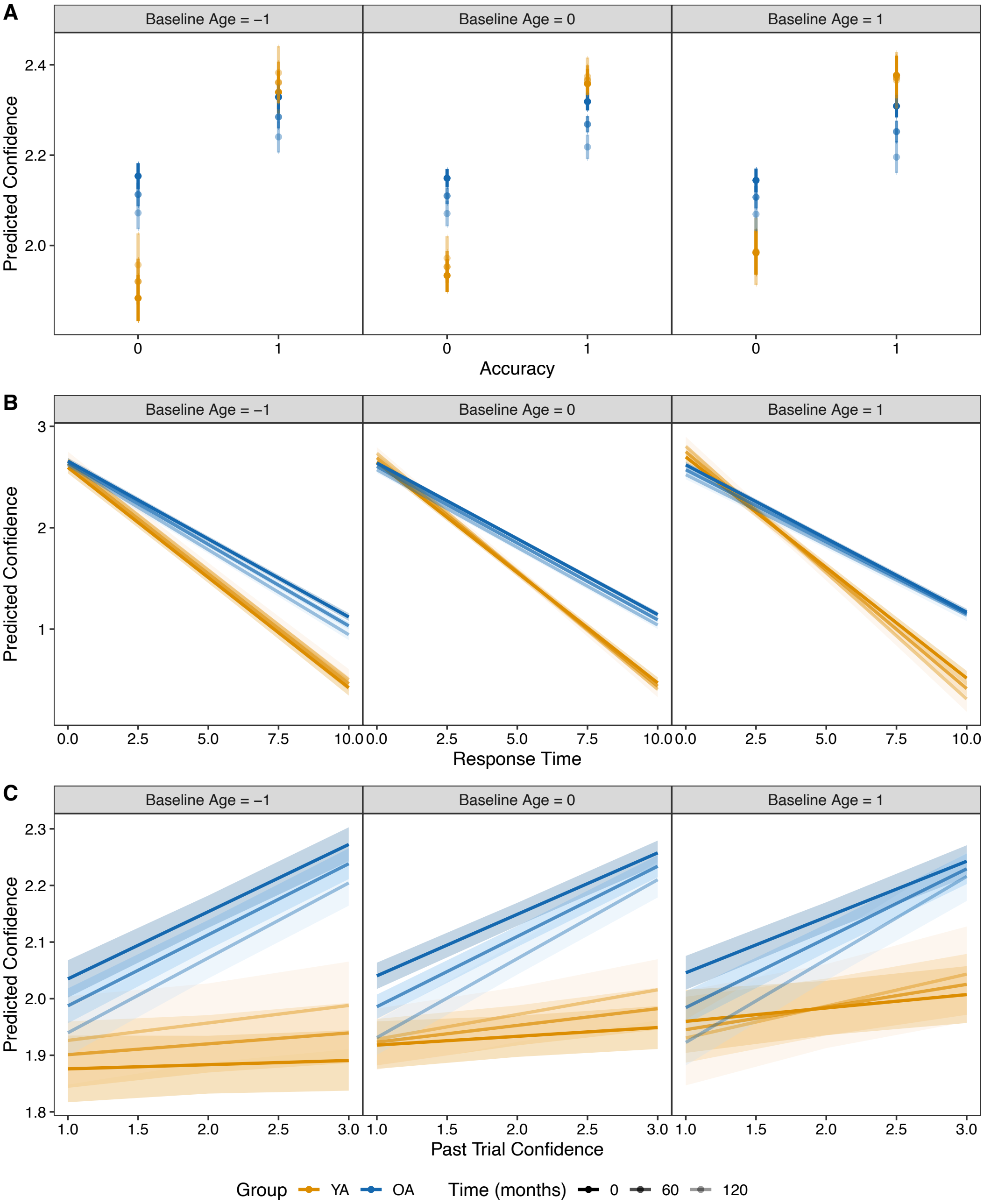


**Supplementary Figure 12. Longitudinal changes in the influences on trial level confidence judgements.** Results from longitudinal hierarchical regression model predicting trial-by-trial confidence ratings by current trial accuracy and response time (RT), and past trial confidence. Error bars and shaded areas depict 95% CI of the estimate. **A** Accuracy became less predictive of confidence over time, in a similar fashion for both younger and older adults. **B** Those who were older at baseline exhibited a weakening of the confidence-RT relationship over time. **C** The confidence leak effect increased longitudinally over time, and became stronger over time for those who were older.

### Supplementary Methods

#### Supplementary Methods 1. Task Paradigms

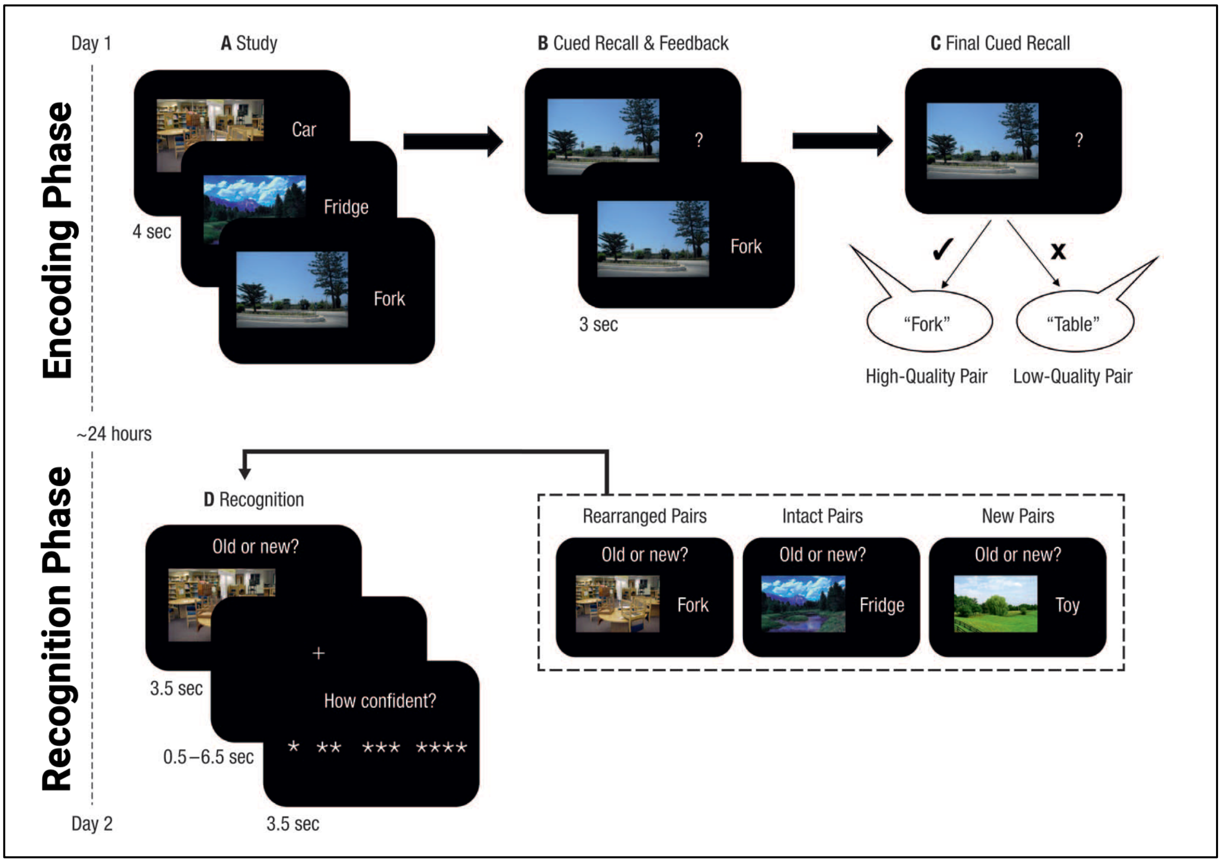


**Supplementary Figure 13.** MERLIN study task paradigm. Reproduced from Fandakova et al.[5]

Face-Profession Paradigm Overview Figure.

Figure temporarily removed to comply with Biorvix policies.

**Supplementary Figure 14.** BASE-II study paradigm. Adapted from Pupillo et al.[6]

### Supplementary Methods 2. Distribution of Confidence Responses

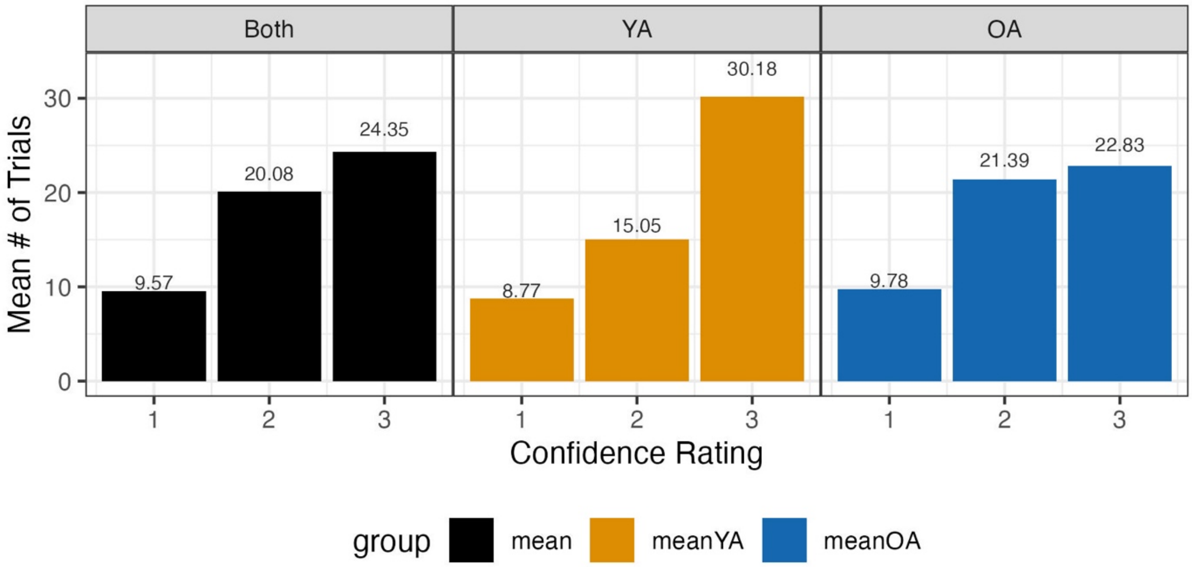


**Supplementary Figure 15.** Distribution of confidence responses for MERLIN and BASE-II.

### Supplementary Methods 3. Type I and Type II Confusion Matrices

#### Table 20. Confusion matrices for type I and type II decisions.

| MEMORY TRIALS | | | |
|---|---|---|---|
| Type I | | Memory Decision | |
| | | *“Old”* | *“New”* |
| Scene-Word Pair | Old | Hit | Miss |
| | New | FA | CR |

| CONFIDENCE TRIALS | | | |
|---|---|---|---|
| Type II | | Confidence | |
| | | *“High”* | *“Low”* |
| Accuracy | Correct | Hit | Miss |
| | Incorrect | FA | CR |

Note. Confusion matrices for type I (memory) and type II (metamemory) responses. Rows represent the objective correct response (in this case, the condition of the pair that was shown for type I, and the objective memory accuracy for type II), while columns represent subjective judgements (response of whether the shown pair is old or new for type I, and confidence in the decision for type II). The accuracy in in type II (correct or incorrect) is derived from type I, as indicated by the coloring.

**MERLIN**

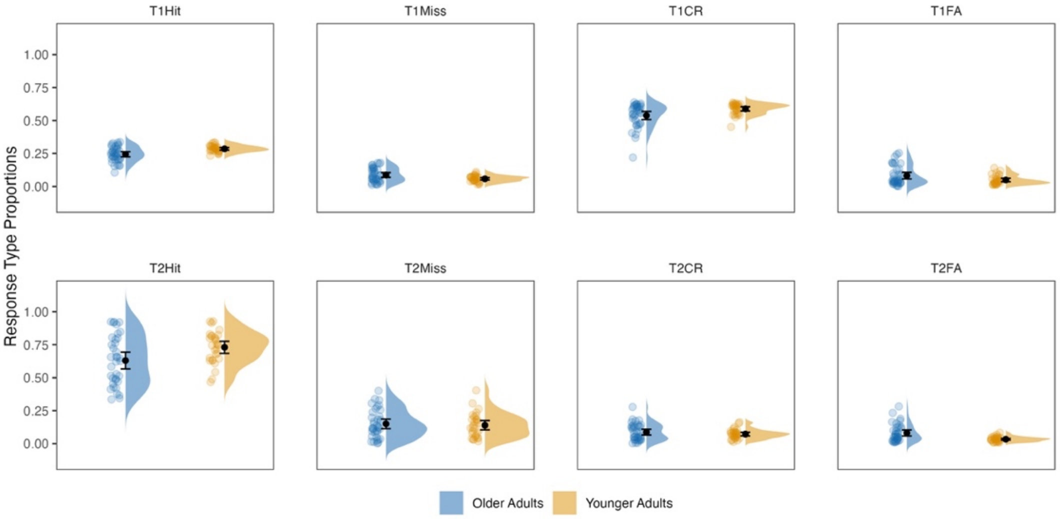



**BASE-II**

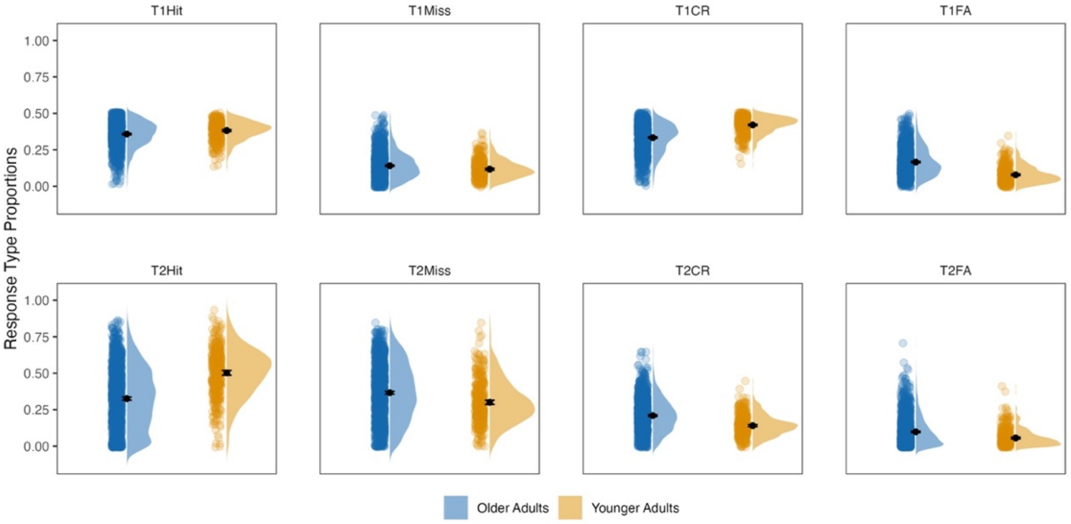



**Supplementary Figure 16.** Response type proportions for type I and type II decisions.

### Supplementary Methods 4. M-ratio H-Metad Convergence Plots

#### MERLIN

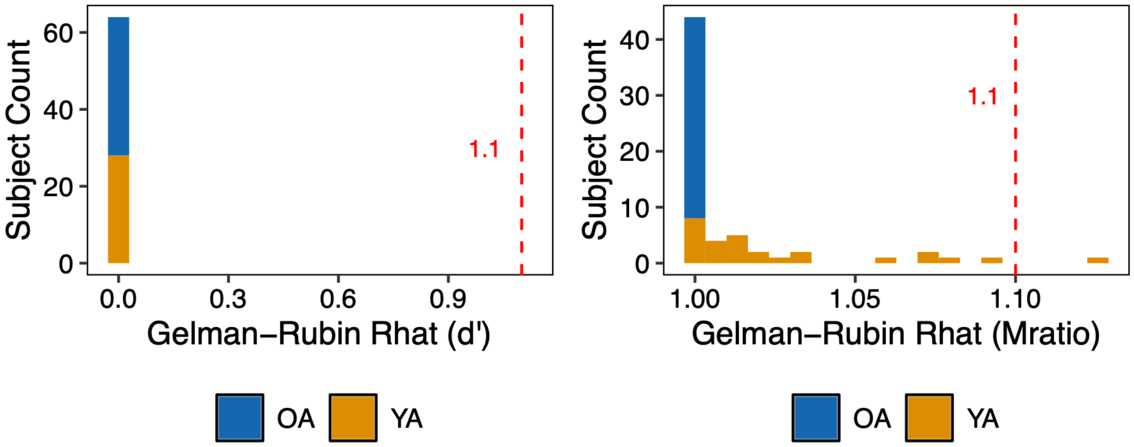


#### BASE-II

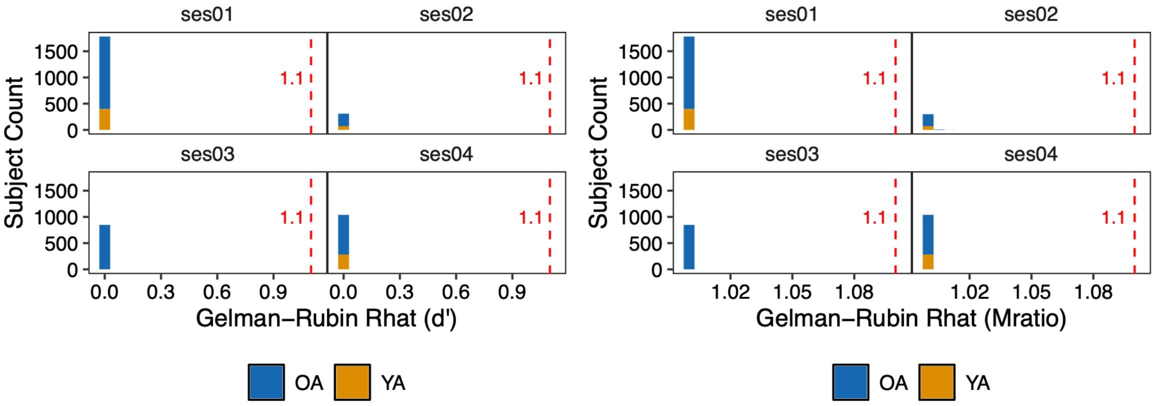


**Supplementary Figure 17.** Convergence plots for MERLIN and BASE-II.

### Supplementary Methods 5. Correlation plots of d’, meta-d’ and m-ratio with and without rearranged trials for samples I & II

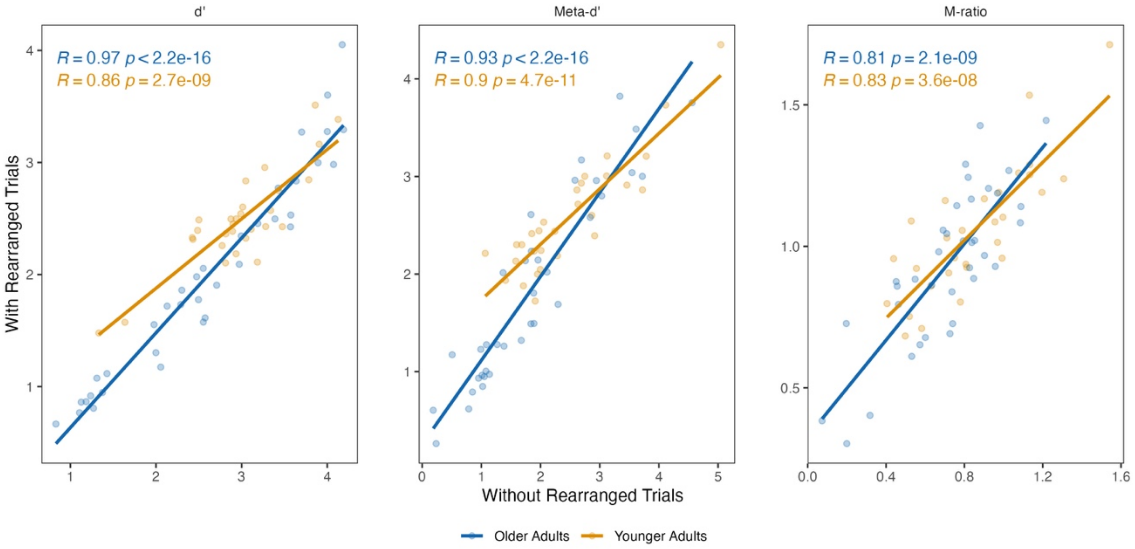


**Supplementary Figure 18.** Correlation plots of metametrics computed by inclusion of rearranged trials (as a new stimulus) and without rearranged trials for younger and older adults from the MERLIN sample. The high correlation indicates that the inclusion of rearranged trials as new stimuli does not confound calculation of metametrics.

### Supplementary Methods 6. BASE-II Longitudinal Data Overview

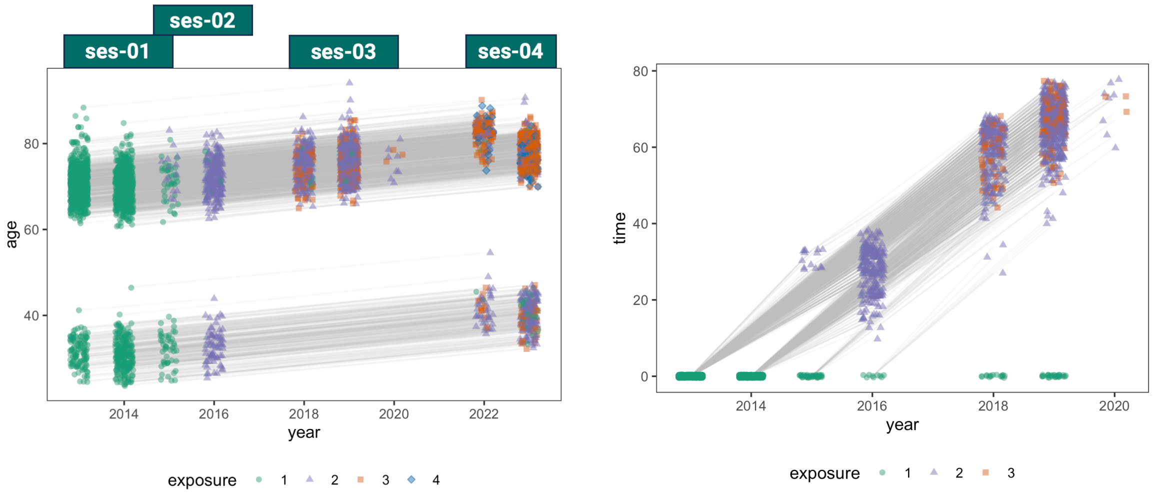


**Supplementary Figure 19.** Overview of BASE-II longitudinal data as a function of **A** session and **B** exposure (retest number) and time since first exposure.

#### Supplementary Table 21

*Overview of Longitudinal Data by Session and Exposure*

| Session | Exposure 1 | Exposure 2 | Exposure 3 | Exposure 4 | Total |
|---|---|---|---|---|---|
| **Older Adults** | | | | | |
| Ses 1 | 1447 | 0 | 0 | 0 | **1447** |
| Ses 2 | 9 | 242 | 0 | 0 | **251** |
| Ses 3 | 41 | 681 | 176 | 0 | **898** |
| Ses 4 | 16 | 162 | 491 | 127 | **796** |
| **Total** | **1513** | **1085** | **667** | **127** | - |
| **Younger Adults** | | | | | |
| Ses 1 | 397 | 0 | 0 | 0 | **397** |
| Ses 2 | 0 | 71 | 0 | 0 | **71** |
| Ses 3 | 0 | 0 | 0 | 0 | **0** |
| Ses 4 | 37 | 193 | 52 | 0 | **282** |
| **Total** | **434** | **264** | **52** | **0** | - |

*Note.* Overview of longitudinal data used in present analyses. Session refers to the session of data collection carried out. Exposures 1-4 quantify how many subjects at a given session were experiencing the task for the first/second/third/fourth time.
